# Characterization of the RopGEF gene family in *Triticum aestivum*, bread wheat

**DOI:** 10.64898/2026.12.16.774351

**Authors:** Zeynab Hamiditabar, Patrick J. Gulick

**Affiliations:** Biology Department, Concordia University, 7141 Sherbrooke W, Montreal, QC H4B 1R6, Canada

**Keywords:** RopGEF, gene family, *Triticum aestivum*, annotation correction

## Abstract

Rho type guanine nucleotide exchange factors (RopGEFs) regulate ROP/RAC GTPase signaling and play important roles in plant development and hormone responses. This study presents a comprehensive characterization of the RopGEF gene family in hexaploid bread wheat (*Triticum aestivum*). Thirty three RopGEF loci were identified, corresponding to 11 paralogous genes with homeologous copies across the A, B, and D subgenomes. The coding sequences were verified and corrected by comparison to transcript databases. Several genes had incorrect exon structures in existing reference assemblies, highlighting ongoing challenges in annotating complex polyploid genomes. All wheat RopGEF proteins contain a highly conserved plant specific PRONE domain, while their N and C terminal regions show substantial divergence, suggesting functional diversification. RopGEF genes displayed strong tissue specific expression, particularly in reproductive organs, but showed limited transcriptional responsiveness to abscisic acid and drought stress. These findings refine the wheat genome annotation and provide a foundation for future studies of ROP mediated signaling in crops.

## Introduction

The interaction of receptors, small Rho/RAC GTPases (ROPs) and associated guanine nucleotide exchange factors (GEFs) play important roles in several regulatory signaling circuits in plants. Such signaling pathways include response to Abscisic Acid (ABA), disease resistance responses, pollen tube growth, root hair development, and ROS production (Li et al., 2018; Kawano et al., 2014; Liu et al., 2020; Yang and Fu, 2007). ROP guanine nucleotide exchange factors (RopGEFs) facilitate the activation of GTPases by promoting the exchange of GTP for GDP through the catalytic, plant-specific ROP nucleotide exchanger (PRONE) domain, making them essential regulators of ROP-mediated signaling networks (Li et al., 2016). Rho-type GTPases (Rop) in plants, also known as RAC*s*, are a plant-specific subfamily of Rho small GTP-binding proteins. These GTPases play a crucial role in various signaling pathways by interacting with protein kinases and protein phosphatases (Gu et al., 2006; Kim et al., 2020). This report focuses on the characterization of the gene family of RopGEFs in *Triticum aestivum,* bread wheat. The RopGEFs genes exist as small gene families in plants with 11 to 15 members reported in the genomes of Arabidopsis (Gu et al., 2006), *Zea mays*, *Sorghum bicolor* and *Setaria italica* (Jing et al 2024) and studies in Arabidopsis have shown that members of the gene family play important roles in Abscisic Acid (ABA) signaling (Zhao et al., 2015; Li and Liu, 2012).

ABA is a key plant hormone that plays essential roles in regulating plant development and mediating responses to environmental stress. The ABA signaling cascade involves a core module consisting of the PYL ABA receptors (Pyrabactin Resistance 1/ PYR1-like/ Regulatory Components of ABA Receptors), type 2C protein phosphatases (PP2Cs), and protein kinases (Li et al., 2016). Upon ABA perception, members of the PYL family of ABA receptors bind to and inhibit PP2C phosphatases, thereby activating downstream kinases to propagate the signal. Small GTPases, RAC/ROPs, serve as negative regulators of ABA signaling by maintaining PP2C phosphatase activity. These GTPases are further regulated by members of the RopGEF family. In Arabidopsis, At-RopGEF1 promotes the activation of ROP10 and ROP11, further dampening ABA signaling (Li and Liu, 2012). At-RopGEF1 has been shown to directly interact with and inhibit several clade A PP2Cs, including ABI1. During ABA signal transduction, ABA promotes the relocalization and vacuolar degradation of At-RopGEF1, thereby relieving its inhibitory effect and allowing for a stronger and more sustained ABA response (Li et al., 2018). PP2C phosphatases interact with At-RopGEF1 and inhibit the degradation of At-RopGEF1 in the absence of ABA, providing a mechanism to ensure the ABA signal transduction is inhibited (Li et al., 2016). Under abiotic stress conditions, ABA binds to its receptor complex PYL, which then inhibits PP2Cs mediated dephosphorylation of RopGEFs (Li et al., 2016). Simultaneously, calcium signaling is triggered, activating Calcium-dependent Protein Kinases (CPKs) such as CPK4, which phosphorylate At-RopGEF1 at the N-terminal serine. This marks At-RopGEF1 for trafficking to the endosome and the perivacuolar compartment for degradation (Li et al., 2018). Because RopGEFs are degraded, RopGTPases are less active, thereby reducing their negative influence on ABA signaling (Li et al., 2018).

At*-RopGEF4* and At-*RopGEF1* function redundantly to regulate *ROP11* in controlling stomata closure (Li and Liu, 2012). Overexpression or knockout of double mutant *ropgef1/4* alters stomata closure response to ABA. (Li and Liu, 2012). In addition, At-*RopGEF2* has been shown to play a role as a negative regulator in ABA suppression of seed germination and post-germination growth. RopGEF2 has been shown to bind to ROP2, ROP6, and ROP10, and disruption of At-*RopGEF2* renders plants more sensitive to ABA (Zhao et al., 2015). RopGEF*2*, which localizes to the cytoplasm and mitochondria; it is degraded via the ubiquitin-26S proteasome system after ABA treatment (Zhao et al., 2015). At-*ROPGEF7* plays a crucial role in maintaining the root stem cell niche and is specifically expressed in the quiescent center (QC), where it regulates root development through its interaction with *RAC1* (Chen et al., 2011). Furthermore, At-*RopGEF1* is involved in regulating lateral root growth under ABA deficiency (Li et al., 2016). Five RopGEF members, At*-RopGEF8*, *-9, -11, -12*, and *-13*, are highly expressed in pollen tubes and exhibit redundant functions in pollen tube growth (Zhang and McCormick, 2007).

Eleven RopGEFs have been identified in rice (*Oryza sativa*) (Kim et al., 2020). Os*-*RopGEF*s* interact with Os*-RAC1*, playing a role in the activation of *OsRAC1* in the disease resistance response (Kawasaki et al., 2009) Os*-RopGEF10* is predominantly expressed in the newly developing leaves and interacts with Os*-RAC1* to promote the formation of small cuticular papillae on the leaf surface (Yoo et al., 2011) In addition, Os*-RopGEF7B* is expressed in the floral meristem and floral organs, where it is required for the flower development (Huang et al., 2018).

Due to their importance in ABA signaling, this study was undertaken to identify all members of the gene family of RopGEFs in the *Triticum aestivum* genome, and to characterize their differential expression patterns across various tissues. The RopGEFs, ROPs, and the PYL ABA receptors belong to multigene families, and our previous studies of gene families in *T. aestivum* have shown that the current whole genome annotations contain errors in gene annotations and overlooked gene family members (Brunetti et al 2018, Brunetti et al 2022). This study was carried out to clarify the complexity of the RopGEF gene family in cultivated bread wheat by identifying the genes in whole genome sequence databases, correcting annotations by comparison to transcript databases and to survey available gene expression data that suggest different roles for gene family members in development and environmental signaling pathways. The sequence annotations of the RopGEFs in other monocots, including *Aegilops tauschii*, *Brachypodium distachyon*, and *Oryza sativa*, were also identified in whole genome assemblies and corrected. *T. aestivum* is an allohexaploid species with an ancestral A genome derived from *Triticum urartu*, the D genome derived from *Ae. tauschii* and B genome which is thought to be derived from a close relative of *Aegilops speltoides* (Huang et al. 2002; Matsuoka 2011; Khalil et al. 2014). *T. aestivum* is expected to have three homeologous gene copies for each gene family member. The sequences of the gene family members were identified in both cDNA and genomic DNA datasets. Additionally, the expression levels of *T. aestivum* RopGEF genes in response to ABA, drought, and *Fusarium graminearum* infection were characterized using transcriptomic data.

## Methods

### RopGEF sequence retrieval

The RopGEF transcript sequences from the 14 RopGEF genes of *Arabidopsis thaliana* and the 11 RopGEF genes of *Oriza sativa* were obtained using the identifiers listed in Kim et al., (2020). The protein sequences of RopGEF genes from *O. sativa* were retrieved from the Rice Genome Annotation Project (Kawahara et al., 2013; Hamilton et al., 2024) and used as queries in tBLASTn and BLASTp searches to identify homologous sequences in *B. distachyon* and *Ae. tauschii*. As a result, ten *B. distachyon* and 11 *Ae. tauschii* protein sequences were identified. The accuracy of these sequences was verified by comparison using the Transcriptome Shotgun Assembly (TSA) and Expressed Sequence Tag (EST) databases at the National Center for Biotechnology Information (NCBI). The accession identifiers are listed in Table. S1.

The RopGEF sequences from *O. sativa* and *A. tauschii* were used to search the Ensembl Plants database (http://plants.ensembl.org/index.html) (Yates et al., 2022) for *T. aestivum* sequences using BLASTp and tBLASTn. Further searches were conducted in the NCBI TSA and EST databases to confirm the correct identification of the coding sequences. The International Wheat Genome Sequencing Consortium (IWGSC) whole genome shotgun assembly RefSeq v1 (IWGSC, 2014) was used to determine the chromosome or chromosome arm locations of the individual A, B, and D homeologous copies. Additionally, the wheat sequence repository RefSeq v2 (Alaux et al., 2018) was utilized to identify the positions of the start codon (ATG) and the coding strand on pseudomolecules. Variability for the presence of *RopGEF3B* and annotation of *RopGEF7*s in the wheat genome was surveyed in multiple differnt *T. aestivum* cultivars at Ensembl Plants.

### Phylogenetic analysis, gene structure, and conserved domains

Phylogenetic trees and sequence alignments of the RopGEFs were constructed using MUSCLE (Edgar, 2004), followed by phylogenetic analysis using Molecular Evolutionary Genetic Analysis (MEGA) version 7 (Kumar et al., 2016). Phylogenetic trees were constructed using the Maximum Likelihood method based on the Whelan and Goldman (WAG) model (Whelan & Goldman, 2001). A discrete Gamma distribution was applied to model evolutionary rate differences among sites (five categories: +G, parameters = 1.0390 and 1.0229) for *T. aestivum* and all species combined. Positions containing gaps and missing data were eliminated. A bootstrap consensus tree was inferred from 100 replicates.

The exon-intron structures of the *T. aestivum* RopGEF genes were determined by comparing full-length coding sequences with their corresponding genome sequences using Splign (Kapustin et al., 2008) at NCBI. The results were manually confirmed using IWGSC RefSeq v2.1to verify the presence of conserved intron splice site consensus sequences (GT-AG). Noncanonical splice sites (GC-AT) for *RopGEF*3 genes were identified manually. The conserved domains of RopGEF genes from *T. aestivum*, *A. thaliana*, *O. sativa*, *Ae. tauschii*, and *B. distachyon* were identified using the Batch NCBI Conserved Domain Tool (Marchler-Bauer et al., 2017). Additionally, amino acid alignments among paralogous RopGEF genes for the PRONE domain were performed using Clustal Omega [https://www.ebi.ac.uk/jdispatcher/msa/clustalo] (Fig. S1).

### Gene expression analysis

Gene expression levels across different tissue types, including pollen, seed, root, leaf, stem, and inflorescence, as well as in response to biotic and abiotic stresses such as ABA treatment, were analyzed using Illumina RNA sequencing libraries available in the NCBI Sequence Read Archive (SRA) database. The data were retrieved from the European Bioinformatics Institute (EMBL-EBI) datasets (Goujon et al., 2010). The SRA database was used to obtain the identifiers which were then used for data set retrieval from the European Nucleotide Archive at the European Molecular Biology Laboratory’s European Bioinformatics Institute (EMBL-EBI) (EMBL-EBI Array Express; https://www.ebi.ac.uk/arrayexpress/). Three biological replicates were used for analysis of gene expression in the stamen and pistil, and two biological replicates were used for analysis of gene expression in other tissues and stages of development. Three biological replicates were use for analysis of control plants and transgenic plants in response to ABA and drought treatments. The data set identifiers used in this study can be found in Tables S2 and S3. The data sets were downloaded, and the FASTQ format datasets were converted to FASTA using the FASTX Toolkit 0.0.13.2 (Hannon, 2010). The coding sequences (CDS) of the RopGEF genes were used to search the datasets using the CD-HIT-EST-2D biological sequence clustering algorithm (Fu et al., 2012). The default CD-HIT-EST-2D parameters were applied, except for a word size of 5 (n=8). Since the least similar homeologs shared 93% identity and the most similar paralogs had 75% identity, the cut-off threshold was set at 95% similarity (-c=95%). Subsequently, the data were normalized to Reads Per Kilobase Per Million (RPKPM). The CDS length was normalized to kilobase units (1000/CDS length), and the library size was normalized to a million reads (1,000,000/library size). Reads Per Million (RPM) values were then obtained by normalizing the number of hits to the normalized library size and CDS length.

### Statistical Analysis

Statistical analysis was performed using a two-way ANOVA to assess whether gene expression levels differed significantly between susceptible and sensitive genotypes inoculated with *F. graminearum* in response to treatments and to examine genotype-treatment interactions. One-way ANOVA followed by Duncan’s multiple range test was used to determine significant differences in the expression levels among the RopGEFs in response to different abiotic stresses or among various tissue types

## Results

### RopGEF genes in Triticum aestivum

A total of 33 RopGEF loci were identified in the *T. aestivum* genome; these represent 11 paralogous gene copies per haploid genome with each having three homeologous copies in the A, B, and D genomes, except for *RopGEF3* (Table S1). There was no evidence of the B copy in the *T. aestivum* RefSeq1 or RefSeq2 genome assemblies that are derived from the Chinese Spring cultivar. However, several *T. aestivum* cultivars, including Mace, Landmark, Lancer, Kariega, Julius, and Arinalrfor, have 3 homeologs of *RopGEF3*, including a B genome copy, though other cultivars, as with Chinese Spring, lack a B genome copy of *RopGEF3.* Sequences were obtained from Ensembl Plants datasets and validated by comparison to three different sources: the International Wheat Genome Sequencing Consortium (IWGSC, 2014), as well as the National Center for Biotechnology Information (NCBI) Transcriptome Shotgun Assembly (TSA) or Expressed Sequence Tag (EST) databases for *T. aestivum*, *T. turgidum*, and *T. urartu* (identifiers are listed in Table S1). All RopGEF gene annotations from Ensembl Plants (Howe et al., 2020) were consistent with transcript data from the EST and TSA databases, except for *RopGEF3A* and *RopGEF7A, B* and *D*. The annotation for *RopGEF3A* in the reference genome omitted the first exon. *RopGEF3A* has a non-canonical splice site of GC rather than GT at the beginning of its first intron that likely led to an error in the annotation. *RopGEF3B* and *RopGEF3D* also have the same non-canonical splice site but had annotations that included the first intron. The inclusion of the first intron in the gene transcript was confirmed by comparison to full-length cDNA sequences for *RopGEF3* genes. TSA sequences indicate the presence of mRNA sequences with the same first exon as *T. aestivum* in in the closely related species *T. urartu, T. turgidum, Hordeum vulgare*, and *Secale cereale*. Additionally, genomic sequences from *T. monococcum* and *T. turgidum cv. durum* for *RopGEF3* have non-canonical splice sites for the first intron. *RopGEF7* gene family members are incorrectly annotated in the IWGSC annotations in the RefSeq1 and RefSeq2.1 assemblies. These erroneous annotations arose from an ambiguous sequence containing long stretches of N’s in the regions that correspond to the first exon of the genes. Correct annotations were identified by searching the genome assemblies of 17 *T. aestivum* cultivars as well as the progenitor species of the A and D genomes, *T. urartu* and *Ae. tauschii*, respectively at Ensembl Plants. Unambiguous sequence and correct annotations were identified for the A genome copy in the cultivar Lancer, for the B genome copy from the cultivar Arinalrfor. The correct annotation of the D copy was derived by manual reannotation of the RefSeq2.1 genomic sequence by comparison to the *Ae. tauschii* sequence for this gene.

The sequence similarities among homeologs, the same gene from the three genomes of the allohexaploid, are very high and range between 99% and 95% nucleotide sequence identity. The degree of similarity among *T. aestivum* RopGEF paralogs varies. The most similar paralogs, *RopGEF10* and *RopGEF5*, share 76% nucleotide sequence identity and 70% amino acid sequence similarity, while the most divergent paralogs, *RopGEF4* and *RopGEF11*, have 46% nucleotide and 35% amino acid sequence similarity (Table S4). Most members of the RopGEF gene family contain seven exons, with the exceptions of *RopGEF1*, *RopGEF3*, and *RopGEF7*. The *RopGEF1*’s has three exons, while *RopGEF7*’s and *RopGEF3*’s have 5 exons (Table 1). The RopGEF genes of *Ae. tauschii*, the A genome progenitor species of *T. aestivum,* share between 99 and 94% nucleotide sequence identity with their *T. aestivum* orthologs and have the same exonic structure.

**Table 1.**
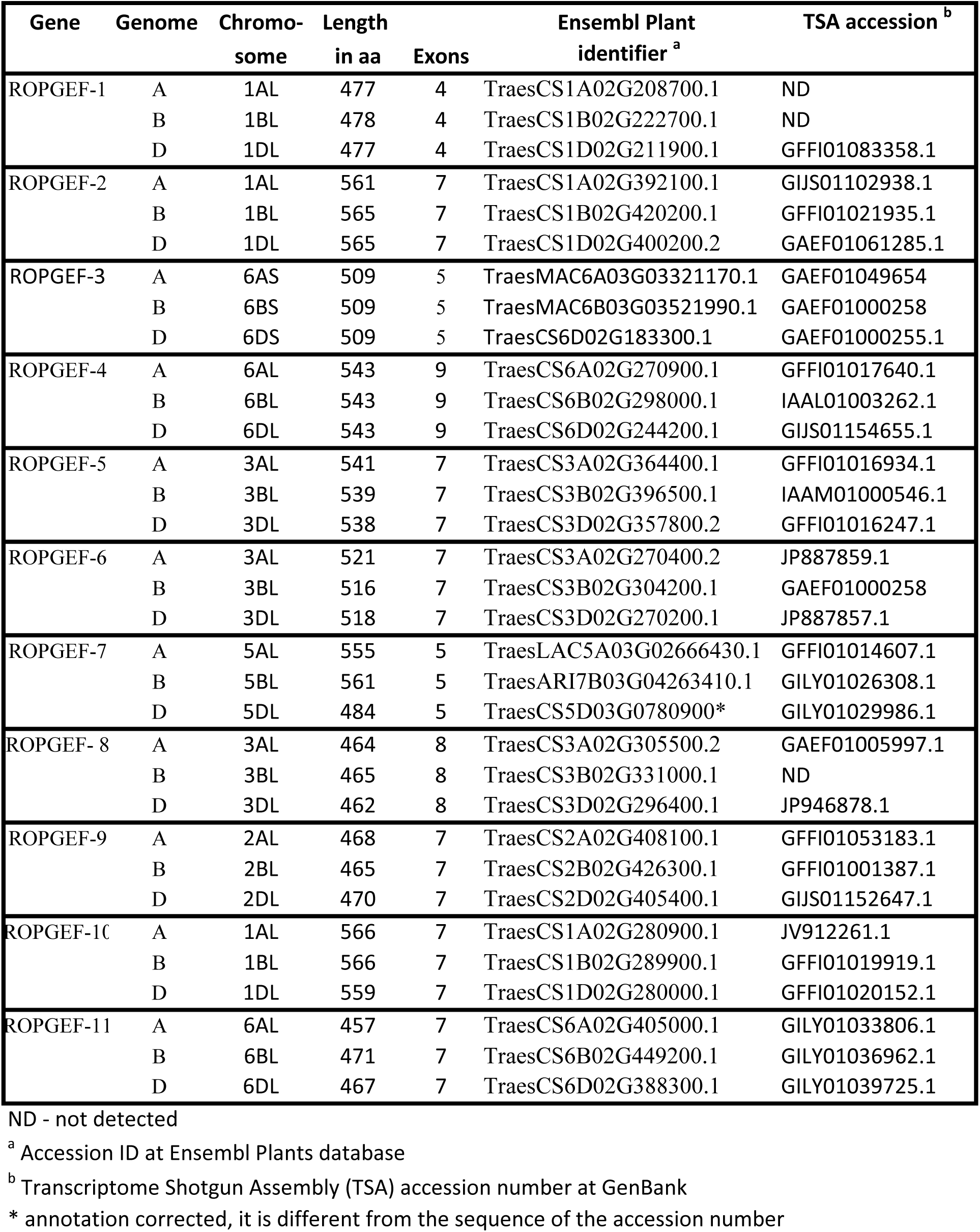
RopGEF gene family in *T. aestivum*

The RopGEF gene families in related grass species, *Ae. tauschii, T. urartu,* and *O. sativa* were also found to have 11 members and *B. distachyon* was found to have 10 RopGEFs. The close phylogenetic relationships between these species are shown in the phylogenetic tree in Fig. 1. The sequences for the members of the RopGEF gene families from *T. aestivum, Ae. tauschii*, are included in Supplementary files S1, S2 and S3.

**Figure 1.**
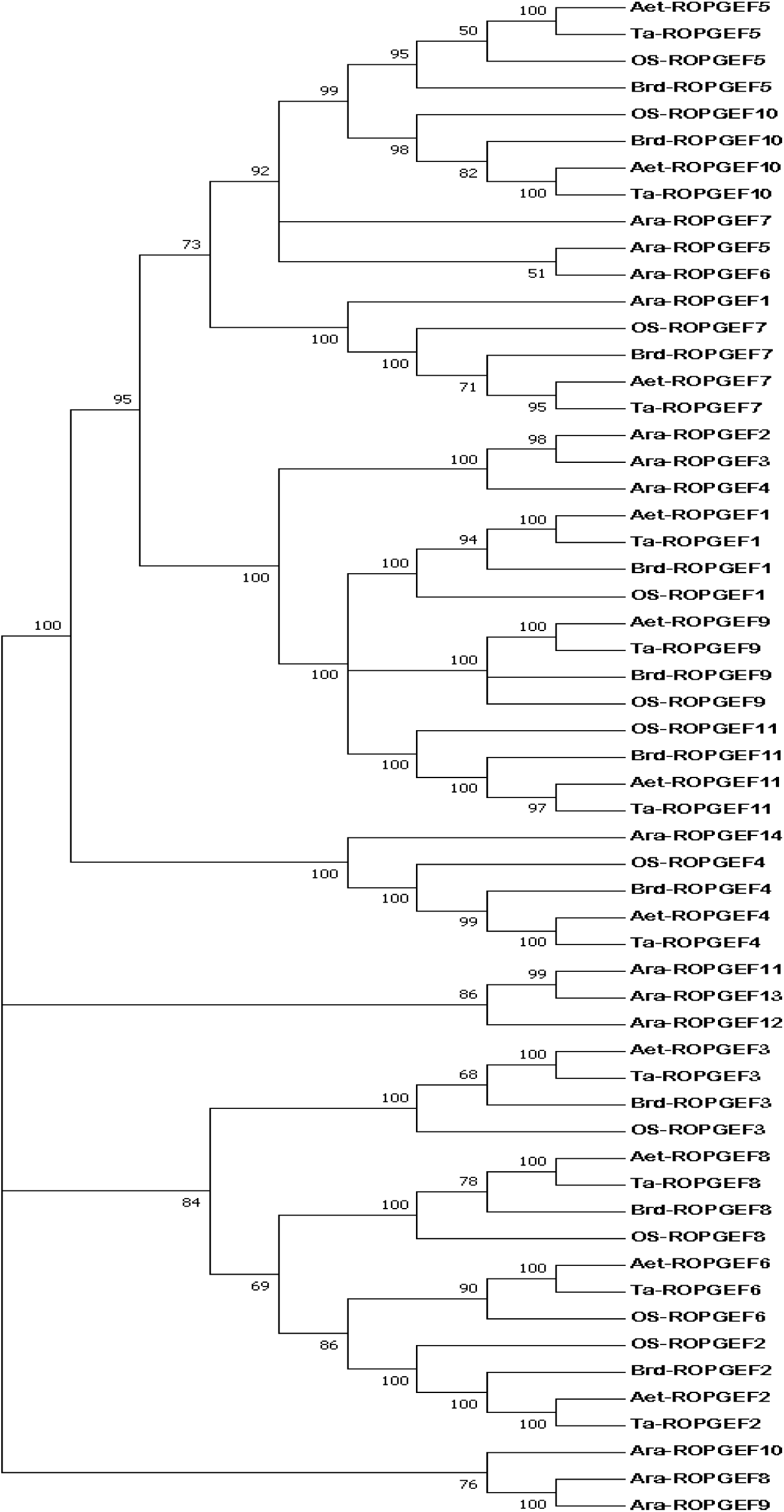
**Molecular phylogenetic analysis of the RopGEF gene families in four grass species and Arabidopsis**, *T. aestivum* (Ta), *Ae. tauschii* (Aet), *O. sativa* (OS), *B. distachyon* (Brd) and *A. thaliana* (Ara). Only the A genome copies of the RopGEF homeologs from *T. aestivum* were included since homeologs are near 97% identical and cluster together. The evolutionary history was constructed using Maximum likelihood method based on the WAG model. The bootstrap consensus tree inferred from 100 replicates. The sequences were aligned using MUSLE based on the WAG model.

The 11 paralogous RopGEF genes of the A genome *T. aestivum* are distributed across five different A chromosomes, and homoeologous copies are localized on the same arm of homologous chromosomes from the A, B, and D genomes. Specifically, *RopGEF1*, *RopGEF2*, and *RopGEF10* are located on the long arm of chromosome 1, while *RopGEF3* is positioned on the short arm of chromosome 1. *RopGEF4* and *RopGEF11* are found on the long arm of chromosome 6. *RopGEF5*, *RopGEF6*, and *RopGEF8* are located on the long arm of chromosome 3. *RopGEF7* and *RopGEF9* are individually localized on the long arms of chromosomes 5 and 2, respectively (Table 1).

Amino acid sequence alignment of the 33 RopGEF protein sequences in *T. aestivum* revealed a highly conserved domain consisting of 361 amino acids, known as the Plant-Specific ROP Nucleotide Exchanger (PRONE) domain (Fig. S1). This domain is essential for ROP binding and guanine nucleotide exchange factor (GEF) activity, facilitating the exchange of GTP for GDP. The PRONE domain is subdivided into three highly conserved subdomains. In contrast, the N- and C-terminal regions outside of the PRONE domain are highly variable among *T. aestivum* paralogs.

### Relative expression levels of RopGEF genes in different tissues and developmental stages

To better understand the tissue-specific expression of the RopGEF gene family, two sets of transcriptome libraries were analyzed. The first libraries investigated contained five different tissue types in *T. aestivum*, including stem, seed, and inflorescence, root, and leaf (Pingault et al., 2015). And the second set of libraries was used to better understand RopGEFs are expressed in the stamens and pistil of flowers Yang et al., (2015). The expression levels of homeologous copies of the RopGEF genes were very similar, therefore, the average expression among homeologs was used to present the data. The results indicate that *RopGEF4*, *RopGEF5*, and *RopGEF7* are predominantly expressed in stamen tissue, while the other RopGEF genes exhibit low expression levels. Additionally, *RopGEF4*, *RopGEF5*, *RopGEF7*, and *RopGEF10* show high expression in pistil tissue. These findings suggest that *RopGEF4*, *RopGEF5*, and *RopGEF7* may play a role in stamen development, whereas *RopGEF10* might be involved in pistil development (Fig. 2).

**Fig. 2.**
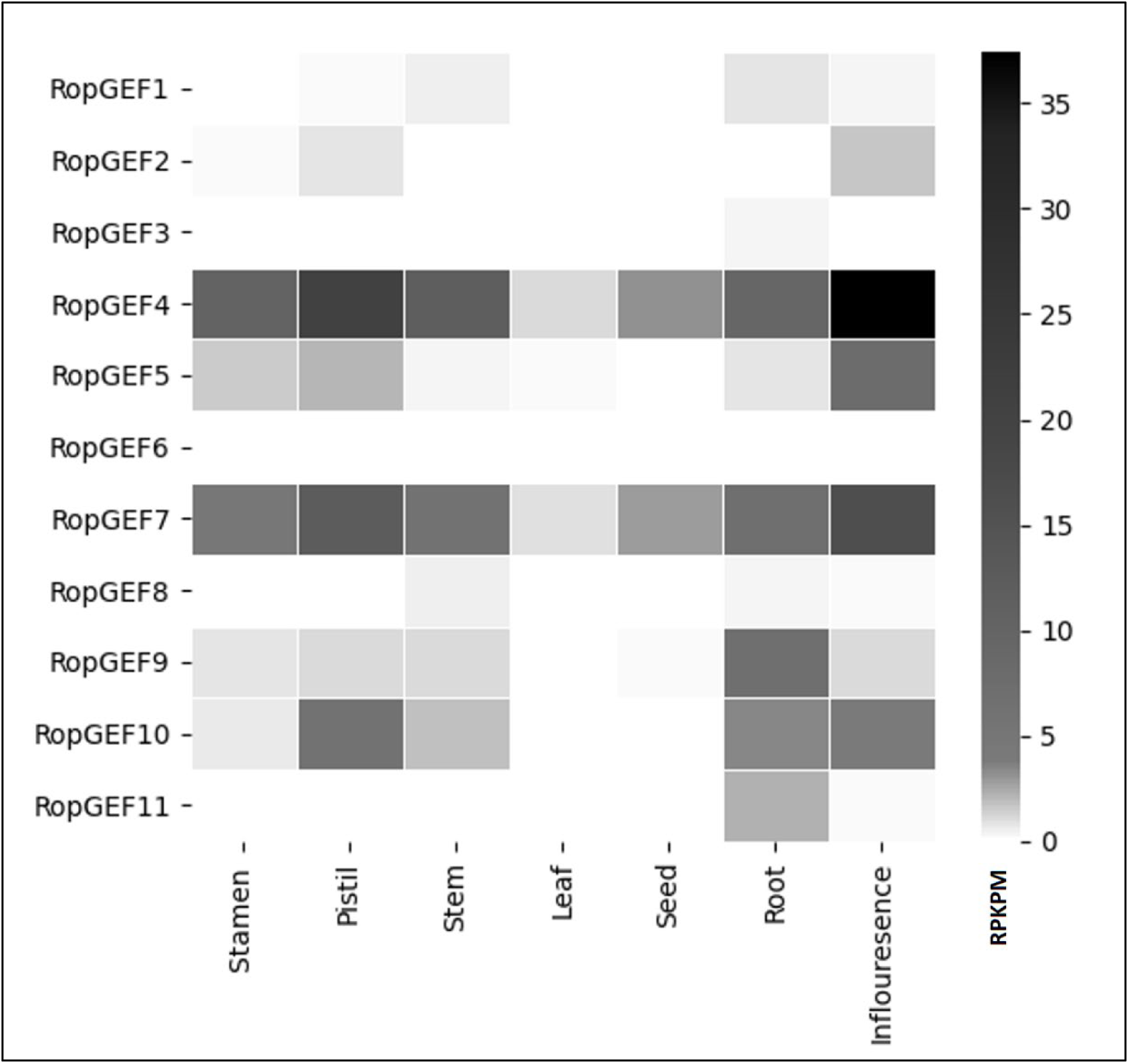
The relative transcriptional expression of RopGEF in different tissue types in *T. aestivum*. The RopGEF gene expression was analyzed in different tissue types, including the stamens and pistils from flowers, the stem when two nodes were visible, the leaf when the seed has 30 to 50% developed, the seed at the whole plant ripping stage, the root at the cotyledon emergence stage, and inflorescence when stem reaches the maximum length. The scale bar shows low to high expression as RPKM. The values represent the average of the expression level of homeologous copies.

In stem tissue, *RopGEF4* and *RopGEF7* exhibit high expression (∼11 and 6 RPKPM, respectively) at the two-node stage, whereas *RopGEF9* and *RopGEF10* show low expression levels (<2 RPKPM). Other RopGEF homologs display almost no expression in the stem. In leaf tissue, only *RopGEF4* and *RopGEF7* showed relatively low levels of expression. In seed tissue at the whole-plant seed ripening stage, *RopGEF4* and *RopGEF7* are expressed at 3 and 2 RPKPM, respectively. In root tissue at the cotyledon emergence stage, *RopGEF4, RopGEF7*, *RopGEF9 and RopGEF10* exhibit high expression levels, with *RopGEF11* showing relatively low levels of expression. In inflorescence tissue, expression levels vary among RopGEF genes. *RopGEF4* exhibits the highest expression level (∼36 RPKPM), followed by *RopGEF7, RopGEF5, RopGEF10*, and *RopGEF2* in descending order (Fig. 2.)

### Expression of RopGEF genes in response to ABA and Drought

The expression level of RopGEF genes in response to ABA and drought conditions was also analyzed using data sets obtained from EMBL-EBI and NCBI databases. The relative expression of the RopGEF gene family was analyzed in two lines, the transgenic overexpression line TaPYLox which has Ta-*PYL4,* an ABA receptor, constitutively expressed, and the null, non-transgenic line, at 3 different conditions: well watered, drought, and treated with ABA (Mega et al., 2019). Mega et al., (2019) overexpressed PYL4 in a transgenic line because PYL4 has high expression in basal conditions and at various developmental stages. RopGEF genes showed low-level or no expression even in the control condition, except for *RopGEF4,* which had expression above 2 RPKPM. The ratio of ABA-treated to well-water conditions in the transgenic line TaPYLox line and the non-transgenic null line were compared. *RopGEF5* and *RopGEF7* genes were significantly more upregulated in the TaPYLox overexpression line compared to the null line, when treated with ABA which indicates and interaction between TaPYLox overexpression and *RopGEF5* and *RopGEF7* in the ABA response (Fig. 3).

**Fig. 3.**
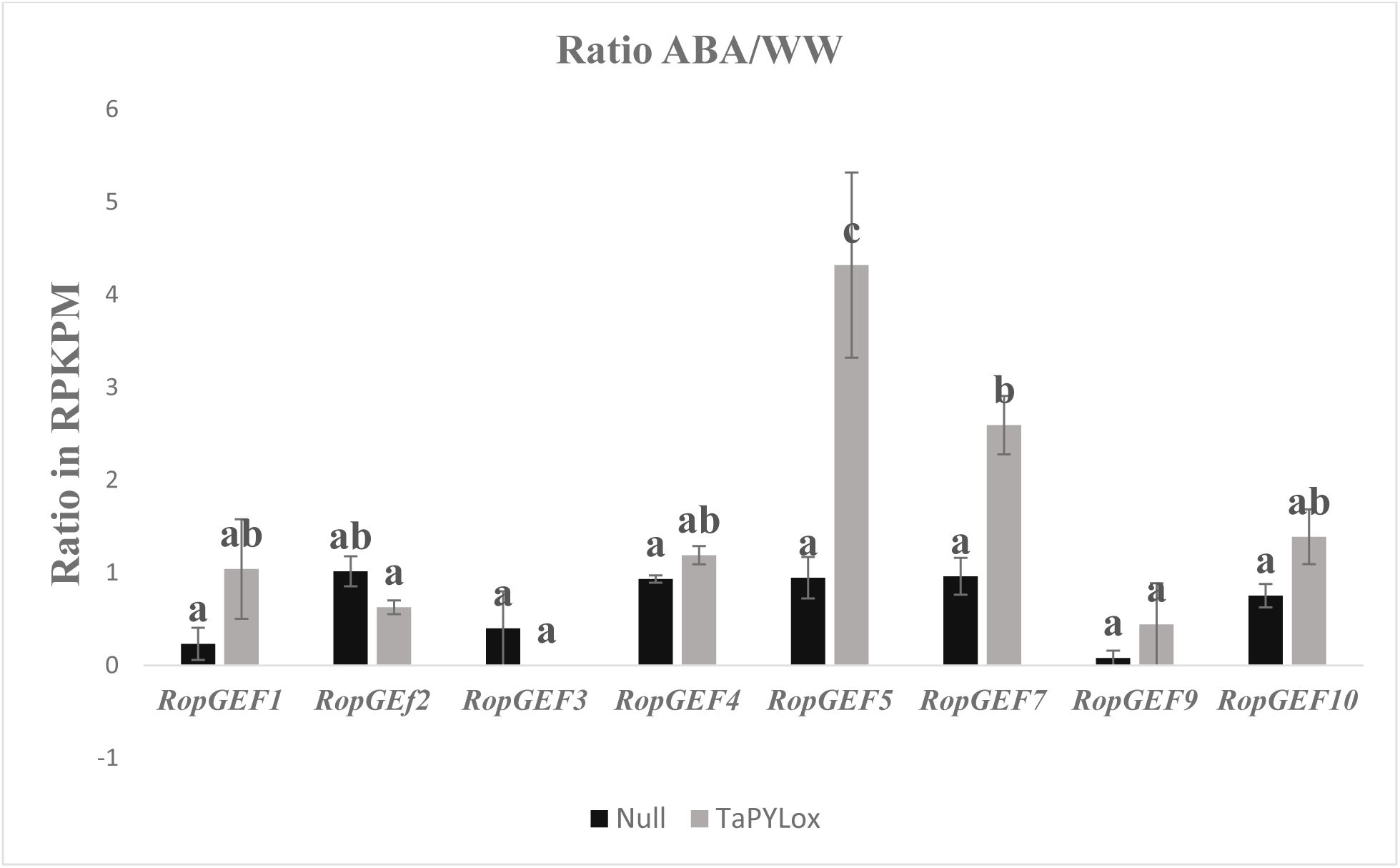
The relative expression of RopGEF genes in response to ABA treatment. The ratio of RNA levels from ABA treated plants to non-treated plants for selected RopGEF genes measured in RNASeq libraries. RNA from the 40-day-old plants 24 h after exposure to ABA treatment was analyzed. Null corresponds to the non-transgenic line, and TaPYlox corresponds to the transgenic line that overexpresses Ta-*PYL4* in a transgenic line. WW refers to well water control conditions. The a, b, c letters indicate Tukey’s post hoc multiple range test. The values that share the same letter are not significantly different (p < 0.05). The levels of the expression for RopGEF6, 8, and 11 are near 0 RPKPM and are not shown in the figure.

## Discussion

The RopGEF gene family in *T. aestivum* was found to include 33 members. Most of the family members were correctly annotated in the IWGSC RefSeq v 1.0 available at Ensembl Plants, however four members, *RopGEF3A*, *RopGEF7A, B* and *D* required manual re-annotation due to incorrect demarcation of exons in both RefSeqs v1.0 and v2.1. In addition, RefSeq v1.01 had 6 members of the gene family including *RopGEF2D, -4B, -5D, -6A, -8A, and -10A*, with multiple versions proposed for the CDS and amino acid sequences in their annotations, only one of which was correct. The correct annotations were selected based on comparisons to EST and TSA transcript databases. Multiple versions of the CDS and protein sequence annotations for these genes was also found in RefSeq v2.1, and a misannotation was introduced to the single annotation for the CDS and protein sequence for *RopGEF1A* in RefSeq v2.1.

Whole genome annotations retain imperfections in their annotations and accurate descriptions of gene families require scrutiny and comparisons to transcript databases to decipher correct CDS and amino acid sequences for proteins. Errors and ambiguity can sometimes be included in published descriptions of gene families. The characterization of the RopGEF gene family in C4 crop species (Jing et al. 2024) included incorrect variants for *Z. mays* genes *Zm-RopGEF3,* Zm-*RopGEF5* and Zm-*RopGEF8*, for which protein sizes as 462, 447 and 466 aa, were listed instead of the correct sizes of 566, 523 and 483 aa, respectively. These discrepancies arise from erroneous selections of exons. In addition, the incorrect demarcation of the exons for the CDS for *S. bicolor* Sb-*RopGEF7* listed the protein as 440 aa instead of the accurate size of 519 aa.

Indications of incorrect annotations can be seen by comparison to transcript databases. Additional indication of errors can be seed by comparison with gene sequences of other gene family members. Inaccuracies can also be surmised by comparison of gene sequences from closely related species. Comparison to gene family members is particularly useful with *T. aestivum*, since the three subgenomes are expected to have homeologous gene copies, usually with more than 95% sequence identity among them. In addition, genes in *T. aestivum* have sequence identity is near 99% with progenitor species *T. urartu*, *Ae*. *tauschii*, and *T. durum* and 95% or higher with the closely related species, *H. vulgare*.

Studies have reported that the RopGEF gene families comprised 14 members in the genomes of Arabidopsis (Gu et al 2006), 11 in rice (Kim et al., 2020), 15 in maize, 11 in sorghum and 11 in millet (Jing et al., 2024). The size of the gene family in the grass species is like that of *T. aestivum* analysis which identified 11 RopGEF genes in each of the A, B and D subgenomes of bread wheat and 11 members in the closely related diploid species *Ae. tauschii,* and *T. urartu*.

Ten RopGEF genes were also identified in the *Brachypodium distachyon* genome. Phylogenetic analysis suggests that *Brachypodium* genome has lost the *RopGEF6* gene. Members of the gene family retain high sequence identity among the grass species. The percent identity between RopGEF family members and their orthologs in rice range between 91% and 72% with higher % identity within the conserved PRONE domain. We assigned the gene names for RopGEFs in *T. aestivum* based on their most similar gene in the previously characterized gene RopGEF family in rice (Kim et al. 2020).

Zhang et al., (2024) found that *At-RopGEF1*, *At-RopGEF4, and At-RopGEF10* have a role in stomata development in Arabidopsis by regulating the activity of *RO*P11 in the ABA signaling pathway. Mutations in these genes result in increased sensitivity to ABA. The sequence similarity between *T. aestivum* and Arabidopsis is not very high and orthology relationships are not clear, but the wheat genes with highest sequence similarity to Arabidopsis At-*RopGEFs 1,* and *-4*, are *Ta-RopGEF7*, and -*1* respectively and those wheat genes were not observed to have significant changes in expression in response to ABA treatment in the study of Mega et al. (2019).

Chen et al., (2011) reported that At*-RopGEF7* plays a crucial role in maintaining root tip stem cell homeostasis by regulating the expression of the growth hormone-mediated transcription factor *PLT*. The most similar gene in *T. aestivum*, Ta-*RopGEF5,* was not observed to be highly expressed in the roots. *Os-RopGEF7 is* expressed in various tissues, especially the floral meristem and floral organs, and the mutation in Os-*RopGEF7* resulted in an increase in the number of floral organs in the inner whorls (Huang et al., 2018). Similarly, our gene expression analysis showed Ta-*RopGEF7* as well as Ta-*RopGEF4* have high levels of expression in the inflorescence, which suggests that they may have roles like Os-*RopGEF7* in *O. sativa.* The characterization of the RopGEF gene family in *T. aestivum* can play an important role in deciphering the function of these genes in plant growth and development and warrants further investigation of gene expression and analysis of mutant lines for the RopGEF gene family members.

## Acknowledgements

We would like to thank Dr. David Walsh for access to his server for analysis of gene expression data sets, and to Dr. Sabrina Brunetti for advice on gene expression analysis.

## Authors contributions

Both authors ZH and PG contributed to the conceptualization of the work, the collection and analysis of the data and writing and editing the manuscript.

## Data availability

Data will be made available on request.

## References

1. Alaux, M., Rogers, J., Letellier, T. et al. (2018) Linking the International Wheat Genome Sequencing Consortium bread wheat reference genome sequence to wheat genetic and phenomic data. Genome Biol. 19: 111. 10.1186/s13059-018-1491-4

2. Brunetti S.C., Arseneault M.K.M., Gulick P.J. (2018) Characterization of the Esi3/RCI2/PMP3 gene family in the Triticeae. BMC Genomics. 19(1):898. doi: 10.1186/s12864-018-5311-8

3. Brunetti, S.C., Arseneault, M.K.M., Gulick P.J. (2022) Characterization and Expression Analysis of the Pirin Gene Family in Triticum aestivum. Genome. 65:349–362. doi: 10.1139/gen-2021-0094.

4. Chen, M., Liu, H., Kong, J., Yang, Y., Zhang, N., Li, R., … & Tao, L. Z. (2011). *RopGEF7* regulates PLETHORA-dependent maintenance of the root stem cell niche in Arabidopsis. Plant Cell, 23(8): 2880–2894.

5. Edgar, R. C. (2004). MUSCLE: multiple sequence alignment with high accuracy and high throughput. Nucleic Acids Res., 32(5): 1792–1797.

6. Fu, L., Niu, B., Zhu, Z., Wu, S., & Li, W. (2012). CD-HIT: accelerated for clustering the next- generation sequencing data. Bioinformatics, 28(23): 3150–3152.

7. Goujon, M., McWilliam, H., Li, W., Valentin, F., Squizzato, S., Paern, J., & Lopez, R. (2010). A new bioinformatics analysis tools framework at EMBL–EBI., 38 (suppl_2): W695-W699.

8. Gu, Y., Li, S., Lord, E. M., & Yang, Z. (2006). Members of a novel class of Arabidopsis Rho guanine nucleotide exchange factors control Rho GTPase-dependent polar growth. Plant Cell, 18(2): 366–381

9. Hamilton, J. P., Li, C., Buell, C. R. (2024) The rice genome annotation project: an updated database for mining the rice genome. Nucleic Acids Research, gkae1061, 10.1093/nar/gkae1061

10. Hannon, G. N. (2010). Fastx-toolkit. [http://hannonlab.cshl.edu/fastx_toolkit/]

11. Huang, X., and Madan, A. 1999 CAP3: a DNA sequence assembly program. Genome Res. 9:868–877. doi:10.1101/gr.9.9.868. PMID:10508846.

12. Howe, K. L., Contreras-Moreira, B., De Silva, N., Maslen, G., Akanni, W., Allen, J., … & Flicek, P. (2020). Ensembl Genomes 2020 - enabling non-vertebrate genomic research. Nucleic Acids Res., 48(D1): D689–D695.

13. Huang, J., Liu, H., Berberich, T., Liu, Y., Tao, L. Z., & Liu, T. (2018). Guanine Nucleotide Exchange Factor 7B (RopGEF7B) is involved in floral organ development in *Oryza sativa*. Rice, 11(1): 42.

14. International Wheat Genome Sequencing Consortium (IWGSC), Mayer, K. F., Rogers, J., Doležel, J., Pozniak, C., Eversole, K., … & Praud, S. (2014). A chromosome-based draft sequence of the hexaploid bread wheat (*Triticum aestivum*) genome. Sci, 345 (6194): 1251788.

15. Jing X, Deng N, Cai Y. (2024) Genome-Wide Identification and Characterization of RopGEF Gene Family in C_4_ Crops. Genes15:1112. doi: 10.3390/genes15091112

16. Kapustin, Y., Souvorov, A., Tatusova, T., & Lipman, D. (2008). Splign: algorithms for computing spliced alignments with identification of paralogs. Biol. Direct 3(1): 20.

17. Khalil, H.B., Brunetti, S.C., Pham, U.M., Maret, D., Laroche, A., and Gulick, P.J. 2014. Characterization of the caleosin gene family in the Triticeae. BMC Genomics, 15: 239. doi:10.1186/1471-2164-15-239. PMID:24673767.

18. Kawano Y, Kaneko-Kawano T, Shimamoto K. (2014) Rho family GTPase-dependent immunity in plants and animals. Front Plant Sci. 5:522; PMID:25352853; 10.3389/fpls.2014.00522

19. Kawahara, Y., de la Bastide, M., Hamilton J. P., Kanamori, H., McCombie, W. R., Ouyang, S., Schwartz, D. C., Tanaka, T., Wu, J., Zhou, S., Childs, K. L., Davidson, R. M., Lin, H., Quesada-Ocampo, L., Vaillancourt, B., Sakai, H., Lee, S. S., Kim, J., Numa, H., Itoh, T., Buell, C. R., Matsumoto, T. (2013) Improvement of the Oryza sativa Nipponbare reference genome using next generation sequence and optical map data. Rice 6:4.

20. Kawasaki, T., Imai, K., Wong, H. L., Kawano, Y., Nishide, K., Okuda, J., & Shimamoto, K. (2009). Rice guanine nucleotide exchange factors for small GTPase OsRac1 involved in innate immunity of rice. Adv. Genet. Genomics Control Rice Blast Dis. (pp. 179-184). Dordrecht: Springer Netherlands.

21. Kim, E. J., Park, S. W., Hong, W. J., Silva, J., Liang, W., Zhang, D., … & Kim, Y. J. (2020). Genome-wide analysis of RopGEF gene family to identify genes contributing to pollen tube growth in rice (*Oryza sativa*). BMC Plant Biol. 20(1): 95.10.1186/s12870-020-2298-5

22. Kumar, S., Stecher, G., & Tamura, K. (2016). MEGA7: molecular evolutionary genetics analysis version 7.0 for bigger datasets. Mol. Biol. Evol., 33(7): 1870–1874. 10.1093/molbev/msw054

23. Li, Z., & Liu, D. (2012). ROPGEF1 and ROPGEF4 are functional regulators of ROP11 GTPase in ABA-mediated stomatal closure in Arabidopsis. FEBS Lett., 586(9): 1253–1258.10.1016/j.febslet.2012.03.040

24. Li, Z., Waadt, R., & Schroeder, J. I. (2016). Release of GTP exchange factor mediated down- regulation of abscisic acid signal transduction through ABA-induced rapid degradation of RopGEFs. PLoS Biol., 14(5), e1002461.10.1371/journal.pbio.1002461

25. Li, Z., Takahashi, Y., Scavo, A., Brandt, B., Nguyen, D., Rieu, P., & Schroeder, J. I. (2018). Abscisic acid-induced degradation of Arabidopsis guanine nucleotide exchange factor requires calcium-dependent protein kinases. Proc. Natl. Acad. Sci. (USA) 115(19): E4522–E4531.

26. Liu, H. K., Li, Y. J., Wang, S. J., Yuan, T. L., Huang, W. J., Dong, X., … & Tang, W. H. (2020). Kinase partner protein plays a key role in controlling the speed and shape of pollen tube growth in tomato. Plant Physiol., 184(4), 1853–1869.doi: 10.1104/pp.20.01081.

27. Marchler-Bauer, A., Bo, Y., Han, L., He, J., Lanczycki, C. J., Lu, S., … & Bryant, S. H. (2017). CDD/SPARCLE: functional classification of proteins via subfamily domain architectures. Nucleic Acids Res., 45(D1): D200–D203.10.1093/nar/gkw1129

28. Matsuoka, Y. 2011. Evolution of Polyploid Triticum wheats under cultivation: the role of domestication, natural hybridization and allopolyploid speciation in their diversification. Plant Cell Physiol. 52(5): 750–764. doi:10.1093/pcp/pcr018. PMID: 21317146.

29. Mega, R., Abe, F., Kim, J. S., Tsuboi, Y., Tanaka, K., Kobayashi, H., … & Okamoto, M. (2019). Tuning water-use efficiency and drought tolerance in wheat using abscisic acid receptors. Nature Plants, 5(2): 153–159.

30. Pingault, L., Choulet, F., Alberti, A., Glover, N., Wincker, P., Feuillet, C., Paux, E. (2015) Deep transcriptome sequencing provides new insights into the structural and functional organization of the wheat genome. Genome Biol. 16:29. 10.1186/s13059-015-0601-9.

31. Whelan, S., & Goldman, N. (2001). A general empirical model of protein evolution derived from multiple protein families using a maximum-likelihood approach. Mol. Biol. Evol., 18(5): 691–699.10.1093/oxfordjournals.molbev.a003851

32. Yang, Z., & Fu, Y. (2007). ROP/Rac GTPase signaling. Curr. Opin. Plant Biol., 10(5): 490–494. 10.1016/j.pbi.2007.07.005

33. Yang, Z., Peng, Z., Wei, S., Liao, M., Yu, Y., & Jang, Z. (2015). Pistillody mutant reveals key insights into stamen and pistil development in wheat (*Triticum aestivum* L.). BMC Genomics, 16(1): 211.

34. Yates, A. D., Allen, J., Amode, R. M., Azov, A. G., Barba, M., Becerra, A., … & Flicek, P. (2022). Ensembl Genomes 2022: an expanding genome resource for non-vertebrates. Nucleic Acids Res., 50(D1): D996–D1003.

35. Yoo, J. H., Park, J. H., Cho, S. H., Yoo, S. C., Li, J., Zhang, H., … & Paek, N. C. (2011). The rice bright green leaf (bgl) locus encodes OsRopGEF10, which activates the development of small cuticular papillae on leaf surfaces. Plant Mol. Biol., 77(6): 631–641.

36. Zhang, M., Wu, X., Chen, L., Yang, L., Cui, X., & Cao, Y. (2024). The RopGEF Gene Family and Their Potential Roles in Responses to Abiotic Stress in Brassica rapa. Int. J. Mol. Sci., 25(6): 3541.

37. Zhang, Y., & McCormick, S. (2007). A distinct mechanism regulating a pollen-specific guanine nucleotide exchange factor for the small GTPase Rop in Arabidopsis thaliana. Proc. Natl. Acad. Sci. (USA).104(47): 18830–18835.10.1073/pnas.070587410

38. Zhao, S., Wu, Y., He, Y., Wang, Y., Xiao, J., Li, L., … & Wu, Y. (2015). RopGEF2 is involved in ABA-suppression of seed germination and post-germination growth of Arabidopsis. Plant J., 84(5): 886–899.

