## Supplementary File S1 for "Characterization of the RopGEF gene family in *Triticum aestivum*, bread wheat"

***Triticum aestivum* RopGEF protein sequences**

Sequences taken from Ensembl Plants

>RopGEF1A TraesCS1A02G208700.1 peptide: TraesCS1A02G208700.1 pep:protein_coding

MADSSNSPSTSVSDESSEAEAQCCSSSSTAPSLHDTVDFSRTASDVSTFSDRSVDHSGPFGTAAVSKLIGGRGSPAAALSRLSMKPRADVLDRRSAEDELDLVKERFSKLLLGEDMSGGGKGVCTAVAISNAITNLYATVFGNCHKLEPLPAGKKAMWRREMDCLLAVCDYIVEFYPSTQPLSDGTRVEVMATRPRSDIYINLPALEKLDAMLIEIMDSFQKAEFWYADAGTRSFGSVTSSSSPSSSFRRSTTTAHRNEDKWWVPVPCVPEGGLSVKARKELRQRRDCANQIHKAAVAINSGVLSDMEVPESFMALLPKSGKASVGDAVYRAMHSSDKFSPDYLLDCVDVSSEHEALALADRVEAAMYVWRRKATASHGVGRSAQWSRVKELAAAADDGGEGGKNVALAGRAESLLLCIKHRFPGLSQTTLDTSKIQFNKDVGQAILESYSRVLESLAFNIVSWTDEVLFADKAARK

>RopGEF1B TraesCS1B02G222700.1 peptide: TraesCS1B02G222700.1 pep:protein_coding

MADSSSSPSVSLSDESSEAEAQCCSSSSTAPSLHDTVDFSRTASDVSTFSERSVDHSGPFGTAAVSKLIGGRGSPAAALSRLSMKPRADVLDRRSAEDELDLVKERFSKLLLGEDMSGGGKGVCTAVAISNAITNLYATVFGNCHKLEPLPAGKKTMWRREMDCLLAVCDYIVEFYPSTQPLSDGTRVEVMATRPRSDIYINLPALEKLDAMLIEIMDSFQKAEFWYADAGTRSFGSVTSSSSPSSSFRRSTTTTTQRNEEKWWVPVPCVPEGGLSVKARKELRQRRDCANQIHKAAVAINSGVLSDMEVPESFMALLPKSGKASVGDAVYRAMHSSDKFSPDYLLDCVDVSSEHEALALADRVEAAMYVWRRKATASHGVGRSAQWSRVKELAAAADDGGEGGKNVALAGRAESLLLCIKNRFPGLSQTTLDTSKIQFNKDVGQAILESYSRVLESLAFNIVSWTDEVLFADKAAR

>RopGEF1D TraesCS1D02G211900.1 peptide: TraesCS1D02G211900.1 pep:protein_coding

MADSSSSPSVSLSDESSEAEAQCCSSSSTAPSLHDTVDFSRTASDVSTFSERSVDHSGPFGTAAVSKLIGGRGSPAAALSRLSMKPRADVLDRRSAEDELDLVKERFSKLLLGEDMSGGGKGVCTAVAISNAITNLYATVFGNCHKLEPLPAGKKAMWRREMDCLLAVCDYIVEFYPSTQPLSDGTRVEVMATRPRSDIYINLPALEKLDAMLIEIMDSFQKAEFWYADAGTRSFGSVTSSSSPSSSFRRSTTTTQRNEDKWWVPVPCVPEGGLSVKARKELRQRRDCANQIHKAAVAINSGVLSDMEVPESFMALLPKSGKASVGDAVYRAMHSSDKFSPDYLLDCVDVSSEHEALALADRVEAAMYVWRRKATASHGVGRSAQWSRVKELAAAADDGGEGGKNVALAGRAESLLLCIKHRFPGLSQTTLDTSKIQFNKDVGQAILESYSRVLESLAFNIVSWTDEVLFADKAARK

>RopGEF2A TraesCS1A02G392100.1 peptide: TraesCS1A02G392100.1 pep:protein_coding

MAPPFLKTGHGRDSRFSFRRRKSGKASSTPSSPLSSVSSEDVALDPGSPTMEPSSKAQTLPCARRMLSRSSCGSRGKLSVDLIPPPLAGGPSDGPRPSTSAAPPQKPPPRPEGPPSDTDMVKEKFSKLLLGEDMSGTGKGVSSALALSNAITNLAASVFGEQRRLQPMAPEPKARWTKEIDWLLSVTDFIVEFVPSRQVVEDGSTMEVMITQQRRDLLMNIPALRKLDGMLLDYLDSFGDKQEFWYVKKNDNESEKGDAAEQSDKWWLPTVKVPPEGLSDSTRRWLQHQKELVNQVLKATMAINANVIMEMDVPEAYMESLPKNGKSTLGDSMYKLITDDYFNPEELIATVDLSNEYNIVDLKNRIEASVVIWQKKMQRDGKWGHGVSHEKRGRFEGRAENVLLLLKHRFPGISQSALDISKIQYNRDVGSAILESYSRTLESLAYTVMSRIEDVLHADSLTQDPKQGDSLRMPSLTSDDTDTVVQDAKDEMGRLGRMEPVNSTLFDLVGPRDGTIETMILESQDPQGKKLSKVSKIGTKRYSYLDKLENLGGARSPISRH

>RopGEF2B TraesCS1B02G420200.1 peptide: TraesCS1B02G420200.1 pep:protein_coding

MAPPFLKTGHGRDSRFSFRRRKSGKASSTPSSPLSSVSSSASSEDVVLDPGSPTMEPSTKTQTLPCARRMLSRSSCGSRGKLSVDLIPAPLAGGPSDAPRPSTSAAPPPKPAPRPEGPPSDMDMVKEKFSKLLLGEDMSGSGKGVSSALALSNAITNLAASVFGEQRRLQPMAPEQKARWTKEIDWLLSVADFIVEFVPSRQVAEDGSTMEVMITQQRRDLLMNVPALRKLDGMLLDYLDSFSDKQEFWYVKKNDNESEKGDPAEQSDKWWLPTVKVPPEGLSDSTRRWLHHQKELVNQVLKATMAINANVLMEMDIPEAYMETLPKNGKSTLGDSMYKLITDDYFDPEELIATVDLSNEYNIVDLKNRIEASVVIWQKKMQRDGKWGHGVSHEKRGRFEGRAENVLLLLKHRFPGISQSALDISKIQYNKDVGSAILESYSRTLESLAYTVMSRIEDVLHADALAQDPKNGDSMRMPSLTTDDTDTVVQDAKDEMGRLGRMEPVNSTLFDYVGPRDGTIETMILGSQDPQGKKLSKISKIGTKRYSYLDKLENLGGARSPISRH

>RopGEF2D TraesCS1D02G400200.2 peptide: TraesCS1D02G400200.2 pep:protein_coding

MAPPFLKTGHGRDSRFSFRRRKSGKASSTPSSPLSSVSSSASSEDVVLDPGSPTMEPSTKTQTLPCARRMLSRSSCGSRGKLSVDLIPAPLAGGPSDAPRPSTSAAPPPKPAPRPEGPPSDMDMVKEKFSKLLLGEDMSGSGKGVSSALALSNAITNLAASVFGEQRRLQPMAPEPKARWTKEIDWLLSVTDFIVEFVPSRQVAEDGSTMEVMITQQRRDLLMNIPALRKLDGMLLDYLDSFGDKQEFWYVKKNDNESEKGDAAEQSDKWWLPTVKVPPEGLSDSTRRWLQHQKELVNQVLKATMAINANVLMEMDVPEAYMETLPKNGKSTLGDSMYKLITDDYFNPEELIATVDLSNEYNIVDLKNRIEASVVIWQKKMQRDGKWGHGVSHEKRGRFEGRAENVLLLLKHRFPGISQSALDISKIQYNRDVGSAILESYSRTLESLAYTVMSRIEDVLHADSLTQDPKQGDSLRMPSLTSDDTDTVVQDAKDEMGRLGRMEPVNSTLFDYVGPRDGTIETMILESQDPQGKKLSKVSKIGTKRYSYLDKLENLGGARSPISRH

>RopGEF3A TraesMAC6A03G03321170.1 peptide: TraesMAC6A03G03321170.1 pep:protein_coding

MVRFLRRHSLDKSNSHTHLRKEEQESNSCTESDTAEMQEPGGNGGGGAPPLPNGRTAPRSRLARDGPPSDLDVMKERFAKLLLGEDMSGTGKGVPSALALSNAITNLAASVFGEHRKLEPMAPDTKERWKKEVGWLLSVTDHIVEFVPTRQTAENGTTMEIMSTAQRRDLQMNIPALRKLDAMLIGYMDNFVDQTEFWYEKGGDNKRDDDKWWMPTVKVPAEGLSDVTRKWLQYQKECVNQVLKAAMAINAQVLVEMEIPEIYIESLPKKGKTSLGDAIYRSITDEEFDPIEFLEGVDLSTEHKVLDLKNRIEASTIIWKRKMQTKDAKSSWGSIISFEKREQFEERAETILHLLKLQFPGAPQSQLDISKIQYNRDVGYALLESYSRVLESLAYSVISRIEDVLGADAAATNLTASEAARRQLEMNAPRKLDAREELEKLNEAPASMTLYDFMGWHFDQDELMRKKEGGTLDEAGEAMLLKKAPSLAPKKFSYVDSLTGGVRSPSARH

>RopGEF3B TraesMAC6B03G03521990.1 peptide: TraesMAC6B03G03521990.1 pep:protein_coding

MVRFLRRHSLDKSNSHTHLRKEEEESNSCIESDTAEMQEPGGNGGGGAPPLPNGRTAPRSRLARDGPPSDLDVMKERFAKLLLGEDMSGTGKGVPSALALSNAITNLAASVFGEHRKLEPMAPDTKERWKKEVGWLLSVTDHIVEFVPTRQTAENGTTMEIMSTAQRRDLQINIPALRKLDAMLIGYMDNFVDQTEFWYEKGGDNKRDDDKWWMPTVKVPAEGLSDVTRKWLQYQKECVNQVLKAAMAINAQVLVEMEIPEIYIESLPKKGKTSLGDAIYRSITDEEFDPIEFLEGVDLSTEHKVLDLKNRIEASTIIWKRKMQTKDAKSSWGSIISFEKREQFEERAETILHLLKLQFPGAPQSQLDISKIQYNRDVGYALLESYSRVLESLAYSVISRIEDVLGADAAATNLTASEAARRQLEMNAPRKLDAREELEKLNEAPASMTLYDFMGWHFDQDELMRKKEEGTLDEAGEAMLLKKAPSLAPKKFSYVDSLAGGVRSPSAHH

>RopGEF3D TraesCS6D02G183300.1 peptide: TraesCS6D02G183300.1 pep:protein_coding

MVRFLRRHSLDKSNSHTHLRKEEQESNSCTESDTAEMQEPGGNGGGGAPPLPNGRTAPRSRLARDGPPSDLDVMKERFAKLLLGEDMSGTGKGVPSALALSNAITNLAASVFGEHRKLEPMAPDTKERWKKEVGWLLSVTDHIVEFVPTRQTAENGTTMEIMSTAQRRDLQMNIPALRKLDAMLIGYMDNFVDQTEFWYEKGGDNKRDDDKWWMPTVKVPAEGLSDVTRKWLQYQKECVNQVLKAAMAINAQVLVEMEIPEIYIESLPKKGKTSLGDAIYRSITDEEFDPIEFLEGVDLSTEHKVLDLKNRIEASTIIWKRKMQTKDAKSSWGSIISFEKREQFEERAETILHLLKLQFPGAPQSQLDISKIQYNRDVGYALLESYSRVLESLAYSVISRIEDVLGADAAATNLTASEAARRQLEMNAPRKLDAREELEKLNEAPASMTLYDFMGWHFDQDELMRKKEEGTLDEAGEAMLLKKAPSLAPKKFSYVDSLAGGVRSPSARH

>RopGEF4A TraesCS6A02G270900.1 peptide: TraesCS6A02G270900.1 pep:protein_coding

MRMKTLACCRRRPQDFSVDMDQEPEKVTTYNGLESCIFNSSSYDEDSGVSATTGADGCVTADSLEDEASSCSSSKDVDGSSFSSQCLPLSKQEEHSLYELDTLDAIHLLPVKGKNPITYTLSAADIEIMKEKFAKLLLGDDVSGGARGVCAALALSNGITNLSATIFGELWKLEPLCEEKKIRWRKEMDWLLSPTTYMVELVPTKQNGADGCMFEIMTPKARSDVHVNLPALQKLDSMLIEVLDSMVDTEYWYVESGSRSGGQGKNNGERQTKKWWLPSPCVPEQGLSQFQRKRIVFQAKLVHQILKAAKSINEQVLLQIPIPMAVMDALPKSGRSSLGEDLYHAITTDYIPIEEIFVSLSLKTEHSVLETMNRLEGALFAWNQRISEERSRRSPARHSWKFMKDSSSELEKMSACIERVETLIQLLKSRFPNLPPTFIDVVKVQYNEDVGHAIVEAYSRVLVGVAFSILSRVAEIMLEDDLVKKPNTPMASLKFDLSSDVYLAGITETPPGHIRRSLMDQISMVDGRFDAVVKKRGAKQLMW

>RopGEF4B TraesCS6B02G298000.1 peptide: TraesCS6B02G298000.1 pep:protein_coding

MRMKTLACCRRRPQDFSVDMDQEPEKVTTYNGLESCIFNSSSYDEDSGVSATTGADGCVTADSLEDEASSCSSSKDVDGSSFSSQCLPLSKQEEHSLYELDTLDAIHLLPVKGKNPITYTLSAADIETMKEKFAKLLLGDDVSGGARGVCAALALSNGITNLSATIFGELWKLEPLCEEKKIRWRKEMDWLLSPTTYMVELVPTKQNGADGCMFEIMTPKARSDVHVNLPALQKLDSMLIEVLDSMVDTEYWYVESGSRSGGRGKNNGERQTKKWWLPSPCVPEQGLSQSQRKRIVFQAKLVHQILKAAKSINEQVLFQIPIPMAVMDALPKSGRSSLGEDLYHAITTDYIPIEEIFVSLSLKTEHSVLETMNRLEGALFAWNQRISEERSRKSPARHSWKFMKDSSSELEKMSACIERVETLIQLLKSRFPNLPPTFIDVVKVQYNEDVGHAIVEAYSRVLVGVAFSILSRVAEIMLEDDLVKKPNTPMATLKFDLSSDVYLAGITETPPGHIRRSLMDQISMVDGRFDAVVKKRGAKQLMW

>RopGEF4D TraesCS6D02G244200.1 peptide: TraesCS6D02G244200.1 pep:protein_coding

MRMKTLACCRRRPQDFSVDMDQEPEKVTTYNGLESCIFNSSSYDEDSGVSATTGADGCVTADSLEDEASSCSSSKDVDGSSFSSQCLPLSKQEEHSLYEFDTLDAIHLLPLKGKNPITYTLSAADIEIMKEKFAKLLLGDDVSGGARGVCAALALSNGITNLSATIFGELWKLEPLCEEKKIRWRKEMDWLLSPTTYMVELVPTKQNGADGCMFEIMTPKARSDVHVNLPALQKLDSMLIEVLDSMVDTEYWYVESGSRSGGRGKNNGERQTKKWWLPSPCVPEQGLSQFQRKRIVFQAKLVHQILKAAKSINEQVLLQIPIPMAVMDALPKSGRSSLGEDLYHAITTDYIPIEEIFVSLSLKTEHSVLETMNRLEGALFAWNQRISEERSRRSPARHSWKFMKDSSSELEKMSACIKRVETLIQLLKSRFPNLPPTFIDVVKVQYNEDVGHAIVEAYSRVLVGVAFSILSRVAEIMLEDDLVKKPNTPMATLKFDLSSDVYLAGITETPPGHIRRSLMDQISMVDGRFDAVVKKRGAKQLMW

>RopGEF5A TraesCS3A02G364400.1 peptide: TraesCS3A02G364400.1 pep:protein_coding

MGSGEEERGGVSEAAFTDSADGSSSSSDAASTDDWPALALAAPKKAPPCSGAPDAEMAGKLKRRGGPETEMMKERFAKLLLGEDMSGSGKGVCTALAIANAITNLCATIFGQLWRLEPLPPEKAAMWRREMDWLLCISDHIVELVPTWQSFPDGTRLEIMTSRPRSDLYINLPALRKLDHMLLEILDSFRDTEFWYVDQGICAADCDGSASFRAAFHRRDDKWWLPVPRVPPGGLRDKTRKQLQHKRDCANQILKAAMAINSNALAEMDVPESYLDSLPKNGRATLGDVIYRYITSDHFSPECLLDSLDLSTEYQALEIASRVEASVHVWRRRVPAKPANGLGRTASASARSWSMVRDMLMDSEKRELLAERAEGLLICLKQRFPALTQTSLDMSKIQYNKDVGKSILESYSRVLESLASNIVARIDDLLNIDELNRHVEQLSSGEADLKMACGRAVVPPYQQVPAPGTPFVTSYATPSFSPGRLSSPRTSVGAGRRSQGNRAAAAAAKKALTDHLGPSEVRGMIIVNRSTMVDVSTTTDL

>RopGEF5B TraesCS3B02G396500.1 peptide: TraesCS3B02G396500.1 pep:protein_coding

MGSGEEERGGVSEAAFTDSADGSSSSSDAASTDDWPALALAPKKTPPCSGVPDAELNGKQKRRAGPEMEMMKERFAKLLLGEDMSGSGKGVCTALAIANAITNLCATIFGQLWRLEPLPPEKKAMWRREMDWLLCISDHIVELVPTWQSFPDGTRLEIMTSRPRSDLYINLPALRKLDHMLLEILDSFRDTEFWYVDQGICAADCDGSASFRAAFHHRDDKWWLPVPRVPPGGLRDKTRKQLQHKRDCANQILKAAMAINSNALAEMDVPVSYLDSLPKNGRATLGDVIYRYITSDHFSPECLLDSLDLSTEYQALEIASRVEASVHVWRRRVPAKPVNGLGRTASASARSWSMVRDMLMDSEKRELLAERAEGLLICLKQRFPALTQTSLDMSKIQYNKDVGKSILESYSRVLESLASNIVARIDDLLNIDELNRHVEQLSTGEADLKMACGRAVVPPYQQVPASGTPFVTAYATPSFSPGRLSSPRTSVGAGRRSQGNRAAAAAKKALTDHLGPSEVRGMIIVNRSTMIDVSTTT

>RopGEF5D TraesCS3D02G357800.2 peptide: TraesCS3D02G357800.2 pep:protein_coding

MGSGEEERGGASEAAFTDSADGSSSSSDAASTDDWPALALAAPKKTPACGGAPDAEMSGKQKRRAGPEMELMKERFAKLLLGEDMSGSGKGVCTALAIANAITNLCATIFGQLWRLEPLQPEKKAMWRREMDWLLCISDHIVELVPTWQSFPDGTRLEIMTSRPRSDLYINLPALRKLDHMLLEILDSFRDTEFWYVDQGICAADCDGSASFRAAFHRRDDKWWLPVPRVPPGGLRDKTRKQLQHKRDCANQILKAAMAINSNALAEMDVPESYLDSLPKNGRATLGDVIYRYITSDHFSPECLLDSLDLSTEYQALEIASRVEASVHVWRRRVPAKPVNGLGRTASARSWSMVRDMLMDSEKRELLAERAEGLLICLKQRFPALTQTSLDMSKIQYNKDVGKSILESYSRVLESLASNIVARIDDLLNIDELNRHVEQLSSGEADLKMACGRAVVPPYQQVPALGTPFVTAYATPSFSPGRLSSPRTSVGAGRRSQGSRAAAAAKKALTDHLGPSEVRGMIIVNRSTMIDVSTTTDL

>RopGEF6A TraesCS3A02G270400.2 peptide: TraesCS3A02G270400.2 pep:protein_coding

MTFSPSLSSSFSSSSSRLLRSSSSSLSSQCSTSGRRSMDEEAEAVVPPLPPMPKLSRSHGSRAARGRHLELPPKNAARDVGPPSEMDLMKERFAKLLLGEDMSGTGKGVSSALALSNSITNLAASVFGEQRRLEPMSADRKARWKKEIGWLLSVTDHIVEFVPLQQVSEDGTSMEVMGTQLRRDILMNIPALRKLDAMLLGYLDNFKDEQEYWYVSKNANESEKGDAPRDGEKWWIPTVRVPPEGLSDQSRKWLQHQKDIVGQVLKAAMAINANVLAQMEIPEEYIEALPKNGRESLGDSIYRTITDDYFDPNGLMDSVDLSTEHKIVDLKDRIEASVVIWQRKLCNKLSWGPGISLEKREQFEERAQTVLLILKHKFPGSGQSSLEISKIQYNKDVGFAILESYSRALESLAFAVLSRIEDVLYADTIARDPRRLKSRRRPSLEDDSTESLAVDATEATSAKSSDSFCWQELEDRSLDSGSGKLKKIPRIGRRKSMHVEKVEMNVNVCGAGAGSRSFSHR

>RopGEF6B TraesCS3B02G304200.1 peptide: TraesCS3B02G304200.1 pep:protein_coding

MTPSPSLSSSFSSSSRLLRSSSLSSQCSTSGRRSMDEEAEAVVAPLPPMQKRVLSRSHGSRAAPGRQLPPKNVVRDAGPPSEMDLVKERFAKLLLGEDMSGTGKGVSSALALSNSITNLAASVFGEQRRLEPMSADRKARWKKEIGWLLSVTDHIVEFVPLQQVSEDGTSMEVMGTQLRRDILMNIPALRKLDAMLLGYLDNFKDEQEYWYVSKNANESEKGDAPRDGEKWWIPTVRVPPEGLSDQSRKWLQHQKDLVGQVLKAAMAINANVLAQMEIPEEYIEALPKNGRESLGDSIYRTITDDYFDPNGLLDSVDLSTEHKIVDLKDRIEASVVIWQRKLCNKLSWGPGVSLEKREQFEERAQTVLLILKHKFPGSAQSSLDISKIQYNKDVGFAILESYSRALESLAFAVLSRIEDVLYADNVAQDPRRSKSRRRPRLEDDITESLVVDATEATSAKASDSFCWQELEDRSLDSRGGKLKKIPRISRRKSMHVDKVEMNVCGVGAGSRSFSHR

>RopGEF6D TraesCS3D02G270200.1 peptide: TraesCS3D02G270200.1 pep:protein_coding

MTSSPSLISSSFSSSSRLLRSSSSSSSQCSTSGRRSMDEEAEAVVAPLPPMQKRVLSRSHGSRAAPGRQLPPKNVVRDAGPPSEMDLMKERFAKLLLGEDMSGTGKGVSSALALSNSITNLAASVFGEQRRLEPMSADRKARWKKEIGWLLSVTDHIVEFVPLQQVSEDGTSMEVMGTQLRRDILMNIPALRKLDAMLLGYLDNFKDEQEYWYVSKNANESEKGDAPRDGEKWWIPTVRVPPEGLSDQSRRWLQHQQDLVGQVLKAAMAINADVLAQMEIPEEYIEALPKNGRESLGDSIYRTITDDYFDPNGLLDSVDLSTGHKIVDLKDRIEASVVIWQRKLCNKLSWGPGVSLEKREQFEERAQTVLLILKHKFPGSAQSSLDISKIQYNKDVGFAILESYSRALESLAFAVLSRIEDVLYADTVARDPRRAKSRRRPSLEDDSTESLVVDATEATSAKSSDSFCWQELEDRSLDSGGGKLRKIPRIGRRKSMHVDKVEVNVCGVGAGSRSFSHR

>RopGEF7A TraesLAC5A03G02666430.1 peptide: cultivar Lancer coding 555 aa

MASASEDEAGSERCCGSYSPSADVSGSETSSDCSAPTRRFPFSSSSRGLASSSSSQLPTPSAAFHPSTPASDLSEIDMMKERFAKLLLGEDMSGSGKGVCTALAVSNAITNLSATVFGELWRLEPLAPARKAMWTREMDWLLSVADSIVELIPSLQELPDGGGQFEVMVPRPRSDLYMNLPALRKLDAMLLAMIDEFKETDFWYVDRGIVVDDGGGGPCPSSSSSSCGRPSSVRQEEKWWLPCPRVPPKGLPEEARRKLQQSRDCANQILKAAMAINSDVLAEMEIPEAYLESLPKSGRSCLGEIIYRYITAEQFSPECLLDCLDLSSEHHTLEVANRIEAAIHVWRLKGQKKTAPQAKSKKSWGGKVKGLVGDTKSQVLSQRADGLLQSLRLRHPGLPQTSLDMNKIQYNKDVGQSILESYSRVLESLAFNTIARIDDVIYVDDATKKSAAAETVSIFNRGTGAPVQKKISPSPFSIQHTPYASPFATPTFCSSTPVNGNSPGRAPQPPPSKKNPPAKPEIKVEKLFSGDVEKVWTYAGNLSARKEAGDAPERD

>RopGEF7B TraesARI7B03G04263410.1 peptide: TraesARI7B03G04263410.1 cultivar Arinlrfor pep:protein_coding 561 aa

MASASEDEAGSERCCGSYSPSADVSGSETSSDCSAPTRRFPFSSSSASASASRGLASSSSSQLPTPSAAFRPSTPASDLSEVDMMKERFAKLLLGEDMSGSGKGVCTALAVSNAITNLSATVFGELWRLEPLAPARKAMWTREMDWLLSVADSIVELIPSVQELPDGGGQFEVMVPRPRSDLYMNLPALRKLDAMLLAMIDEFKETDFWYVDRGIVVDDGGGGPCPSSSSSSCGRPSSVRQEDKWWLPCPRVPPKGLPEEARRKLQQSRDCANQILKAAMAINSDVLAEMEIPEAYLESLPKSGRSCLGEIIYRYITAEQFSPECLLDCLDLSSEHHTLEVANRIEAAIHVWRLKSQKKTAPQAKSKKSWGGKVKGLVGDTKSQVLSQRADGLLQSLRLRHPGLPQTSLDMNKIQYNKDVGQSILESYSRVLESLAFNTIARIDDVIYVDDATKKSAAAETVSIFNRGTGAPVQKKISPSPFSIQHTPYASPFSTPTFCSSTPVNGNSPGRAPQPPPSKKNPPAKPEIKVEKLFSGDVEKVWTYAGNLSARKEAGDAPERD

>RopGEF7D TraesCS5D03G0780900*-corrected from RefSeq2.1 corrected, 560 aa

MASASEDEAGSERCCGSYSPSADVSGSETSSDCSAPTRRFPFSSSDASASRGLASSSSSQLPTPSAAFRPSTPASDLSEIDMMKERFAKLLLGEDMSGSGKGVCTALAVSNAITNLSATVFGELWRLEPLAPARKAMWTREMDWLLSVADSIVELIPSLQELPDGGGQFEVMVPRPRSDLYMNLPALRKLDAMLLAMIDEFKETDFWYVDRGIVVDDGGGGPCPSSSSSSCGRPSSVRQEDKWWLPCPRVPPKGLPEEARRKLQQSRDCANQILKAAMAINSDVLAEMEIPEAYLESLPKSGRSCLGEIIYRYITAEQFSPECLLDCLDLSSEHHTLEVANRIEAAIHVWRLKGQKKTAPQAKSKKSWGGKVKGLVGDTKSQVLSQRADGLLQSLRLRHPGLPQTSLDMNKIQYNKDVGQSILESYSRVLESLAFNTIARIDDVIYVDDATKKSAAAETVSIFNRGTGAPVQKKISPSPFSIQHTPYASPFATPTFCSSTPVNGNSPGRAPLPPPSKKNPPAKQPEIKVEKLFSGDVEKVWTYAGNLSARKEAGDAPERD

>RopGEF8A TraesCS3A02G305500.2 peptide: TraesCS3A02G305500.2 pep:protein_coding 464

MAANGGSLERRGSMRRSGSKVKEEPAAADHAAEEHASGPSDIEVIKEKFGKLLLGEDMSGSGKGVPSALALSNAVTNLAAAVFGEQRKLEPMAPDRKARWKKEVGWLLSVADQIVEFVAKKQVLDNGVEMEVMGTQQRRDLQSNIPALRKIDAMLLDYLDGFKDRTDFWYVKRDSCSDAEKEESTEKWWIPIVKVPPNGLAPASRGWIQHQKELVNQVLKAAMAINANCLMEMAIPESYLESLPKNGRASLGDALYRIITDVEFDPDDFLSTVDLTSEHKILDLKDRIEASVIIWNRKVHNKDGKSSWGSAVSQEKREQFEERAQTLLLIIKHRYPGIPQSSLDIAKIQENRDVGFALLESYSRVLESLAFNVMSRIEDVIVADNVAREKAKKDAPAGSSSEPAPQQVPDGPDSMTLLDFMGGNGDSEGRPDDQSPSAVDPAQDDGRLMKLPNIMTNLFMKTTQ

>RopGEF8B TraesCS3B02G331000.1 peptide: TraesCS3B02G331000.1 pep:protein_coding

MAANGGSLERRGSMRRSGSKAKEEPAADHRAEDHGTGPSDIEVIKEKFGKLLLGEDMSGSGKGVPSALALSNAITNLAAAVFGEQRKLEPMAPDRKARWKKEVGWLLSVADQIVEFVAKKQVLDNGVEMEVMGTQQRRDLQSNIPALRKIDAMLLDYLDAFKDRTDFWYVKRDSCSDAEKEESNTSEEKWWIPIVKVPPNGLPPASRAWIQHQKELVNQVLKAAMAINANCLMEMAIPESYLESLPKNGRASLGDALYRIITDVEFDPDDFLSTVDLTSEHKILDLKDRIEASVIIWNRKVHNKDGKSAWGSAVSQEKREQFEERAQTLLLIIKHRFPGIPQSTLDIAKIQENRDVGFALLESYSRILESLAFNVMSRIEDVIVADNVAREKAKKDAPPGSISEAPPQVPDGADSMTLLDFMGWNGDSEGRSDDQSPSAVDPAQDDGRLMKLPNIMTNLFMKTSQ

>RopGEF8D TraesCS3D02G296400.1 peptide: TraesCS3D02G296400.1 pep:protein_coding

MAANGGSLERRGSMRRSGSKAKEEPAADHGAEEHASGPSDIEVIKEKFGKLLLGEDMSGSGKGVPSALALSNAVTNLAAAVFGEQRKLEPMAPDRKARWKKEVGWLLSVADQIVEFVAKKQVLDNGVEMEVMGTQQRRDLQSNIPALRKIDAMLLDYLDAFKDRTDFWYVKRDSCSDAEKEESTEKWWIPIVKVPPNGLAPASRAWIQHQKELVNQVLKAAMAINANCLMEMAIPESYLESLPKNGRASLGDALYRIITDVEFDPDDFLSTVDLTSEHKILDLKDRIEASVIIWNRKVHNKDGKSSWGSAVSQEKREQFEERAQTLLLIIKHRFPGIPQSTLDIAKIQENRDVGFALLESYSRVLESLAFNVMSRIEDVIVADNVAREKAKKDAPAGSSLEAPPQVPDGADSMTLLDFMGWNGDSEGRPDDQSPSAVDPAQDDGRLMKLPNIMTNLFMKTTQ

>RopGEF9A TraesCS2A02G408100.1 peptide: TraesCS2A02G408100.1 pep:protein_coding

MDTPTSSTWEEGSQSDYADLDDDDMPLDHQRGGVLRALNLRRDDDAASDVSSECSGEPGSPYGSPYPRWPVCKLAARMPPPAPLLQRLGTEARRGGARDRKAGCTELQLMKERFSKLLLGEDMSGGGKGVSTAAAISNAITNLYATVFGSCHRLEPLPVEKKSMWRREMDCLLSVCDYIVEFFPSKDILPDGTTREVMATRPRSDIYVNLPALEKLDDMLLEILDGFQKTEFWYLNDKAHKDSCDDSAPCRPASHRGEERWWLPVPCVTKSGLTEPARRDLRQKHDCASQIHKAAMAINNGILAEIKIPESYTQTLPKCGRASVGDAIYRGMSFPGKFSPEYLLDCLELSSEHEALEAADRVEAAMHVWRRKAGHGHARSPWGAVKDLMESDKNVMLASRAEDALLCLKHRFPGLSQTTLDASKIQHNKDVGQAVLESYSRVLESLAYTIVTCIDDVLFADESARKIG

>RopGEF9B TraesCS2B02G426300.1 peptide: TraesCS2B02G426300.1 pep:protein_coding

MDTPTSSTWEEGSQSDFDDDDMPQRGSVLRALNLRRDDDVDDGAASDVSSECSGEPGSPYGSPYPRWPVCKLAARMPPPAPLLQRLGTEPRRGGAHDRKAGCTELQLMKERFSKLLLGEDMSGGGKGVSTAAAISNAITNLYATVFGSCHRLEPLPVEKKSMWRREMDCLLSVCDYIVEFFPSKDILPDGTTREVMATRPRSDIYVNLPALEKLDDMLLEILDGFQKTEFWYLNDKAHKDSCDDSAPCRPASHRGEERWWLPVPCVTKSGLTESARRDLRQKHDCASQIHKAAMAINNGILAEIKIPESYTQTLPKCGRASVGDAIYRGMSFPGKFSPEYLLDCLEISSEHEALEAADRVEAAMHVWRRKAGHGHARSPWGAVKDLMESDKNVMLASRAEDALLCLKHRFPGLSQTTLDASKIQHNKDVGQAVLESYSRVLESLAYTIVTCIDDVLFADESARKI

>RopGEF9D TraesCS2D02G405400.1 peptide: TraesCS2D02G405400.1 pep:protein_coding

MDTPTSSTWEEGSQSDYADFDDDDVPLDHQRAGVLRALNLRRDDGDDGAASDVSSECSGEPGSPYGSPYPRWPVCKLAARMPPPAPLLQRLGTEPRRGGARDRKAGCTELQLMKERFSKLLLGEDMSGGGKGVSTAAAISNAITNLYATVFGSCHRLEPLPVEKKSMWRREMDCLLSVCDYIVEFFPSKDILPDGTTREVMATRPRSDIYVNLPALEKLDDMLLEILDGFQKTEFWYLNDKAHKDSCDDSAPCRPASHRGEERWWLPVPCVTKSGLTEPARRDLRQKHDCASQIHKAAMAINNGILAEIKIPESYTQTLPKCGRASVGDALYRGMSFPGKFSPEYLLDCLEISSEHEALEAADRVEAAMHVWRRKAGHGHARSPWGAVKDLMESDKNVMLASRAEDALLCLKHRFPGLSQTTLDASKIQHNKDVGQAVLESYSRVLESLAYTIVTCIDDVLFADESARKI

>RopGEF10A TraesCS1A02G280900.1 peptide: TraesCS1A02G280900.1 pep:protein_coding

MARGGGGGAAEEEEEEEEGMAASDTLTAESEECRRGSSSSASSVAASTDSYCPPDEWQQAAIKTCVTDDAVAAIAKANPPAPGKEIPPLAERHRAPEVELMKERFSKLLLGEDMSGSGKGVCTALAISNAITNLCATIFGQLWRLEPLLPEKKAMWRREMDWLLCVSDHIVELVPTWQTFPDGTRLEIMTSRPRSDLYISLPALRKLDHMLLETLESFRDTEFWYLDQGICAPDCDGSASFRRPAHRRDEKWWLPVPRVPPGGLRDATRRQLEHKRDAANQILKAAMAINSNALAEMDVPDSYHDSLPKNGRATLGDIIYRYITSEQFSPDCLLDCLDLSSEYQAVEIANRVEAAVYVWRRRGTAAAKSAGTKSSWGMVKDMIMDTEKRGDLLAERAEGLLISLKQRFPGLTQTSLDMSKIQYNKDVGKSILESYSRVMESLASNIIARIDDLLYVDELSKQADQKLPAGVAEDGKIACKNKKAAATAPSPAYAVPASGTTYVTPSFSPAQLSSPSKIGRALLVDRRAHHGRASKRSALADHGGGPEVKGMLVTSPVFDAPLGTEL

>RopGEF10B TraesCS1B02G289900.1 peptide: TraesCS1B02G289900.1 pep:protein_coding

MARGGGGAAEEEEEEEEGMAVSETLTAESEECRRGSSSSASSVAASSDSYCPPDEWQQVAIKTCVTDDAVAAMAKAKPPAPGKEIPPLAEPERHRAPEVELMKERFSKLLLGEDMSGSGKGVCTALAISNAITNLCATIFGQLWRLEPLLPEKKAMWRREMDWLLCVSDHIVELVPTWQTFPDGTRLEIMTSRPRSDLYINLPALRKLDHMLLETLESFRDTEFWYVDQGICAPDCDGSASFRRPAHRRDEKWWLPVPRVPPGGLREATRRQLEHKRDAANQILKAAMAINSNALAEMDVPDSYHDSLPKNGRATLGDIIYRYITSEQFSPDCLLDCLDLSSEYQAVEIANRVEAAVYVWRRRGTAAKSAGTKSSWGMVKDMIMDTEKRGDLLAERAEGLLISLKQRFPGLTQTSLDMSKIQYNKDVGKSILESYSRVMESLASNIIARIDDLLYVDELSKQTDQKLPAGVADDGKIACKNKKAAAMAPSPAYAVPASGTTYVTPSFSPAQLSSPSKIGRALLVDRRAHHGRAAKRSALADHGGGPEVKGMLVTSPVFDAPLGTEL

>RopGEF10D TraesCS1D02G280000.1 peptide: TraesCS1D02G280000.1 pep:protein_coding

MARGGGGAAEEEEEEEEEGMAVSETLTAESEECLRGSSSSASSVAASTDSYCPPDEWQQVAMKTCVTDDAMGKAKPPAPGKESPPVAEPERHRAPEVELMKERFSKLLLGEDMSGSGKGVCTALAISNAITNLCATIFGQLWRLEPLLPEKKAMWRREMDWLLCVSDHIVELVPTWQTFPDGTRLEIMTSRPRSDLYINLPALRKLDHMLLETLESFRDTEFWYVDQGICAPDCDGSASFRRPAHRRDEKWWLPVPRVPPGGLREATRRQLEHKRDAANQILKAAMAINSNALAEMDVPDSYHDSLPKNGRATLGDIIYRYITSEQFSPDCLLDCLDLSSEYQAVEIANRVEAAVYVWRRRGTAAKSAGTKSSWGMVKDMIMDTEKRGDLLAERAEGLLISLKQRFPGLTQTSLDMSKIQYNKDVGKSILESYSRVMESLASNIIARIDDLLYVDELSKQADQKLPSGVADDGKIACKNKKAAAMAAVPASGTTYVTPSFSPAQLSSPSKIGRALLVDRRAHHGRAAKRSALADHGGGPEVKGMLVTSPVFDAPLGTEL

>RopGEF11A TraesCS6A02G405000.1 peptide: TraesCS6A02G405000.1 pep:protein_coding

MGDSSAFPGFHSQYSYDRDYARPLFRVASFSSERGGDEHQHMARTASFKVTAAPSRLSQAMSKLSMKKLQQAVDERSVEDEEMELMKEKYTKLLLGEDMSGGGKGVCTAVAISNAITNLYATVFGTCHRLQSLPPEKRSMWNREMDCLLSICEYIVEFAPTVQARPDGSTHDVMATSPRSDILMNLPALEKLETMLLGILDSFDKAEFWYADQRKQSFSETKKPSFKRNEDKWWLPEPCVPESGLSDSLHRELQHKRDQASQIHKMAMEINNAILSEMQIPSSYIETLPKTGKVGTGDAIYRYMSSGDQFSPDHLLDFLNLSSEHEALEIADRVEAAMYVWRRKASMTHVVTKWENVTELNADGDKNLILASRARSLLLCLKQRFPGLSQTTLDTSKIQYNKDIGQAILESYSRVLESLAYSIVSWIDDVLLADENAKQGNSTRIQKQVFSQVSPQR

>RopGEF11B TraesCS6B02G449200.1 peptide: TraesCS6B02G449200.1 pep:protein_coding

MGDSSAFPGFHSQYSYDRDYARPLFRVASFSPERGAGEHEHEQEHSSPRRRGGSMSRTASFKVTAAPSRLSQAMSKLSMKKLQQAVDERSVEDEEMELMKEKYTKLLLGEDMSGGGKGVCTAVAISNAITNLYATVFGTCHRLQSLPPEKRSMWNREMDCLLSICEYIVEFAPTVQARPDGSTHDVMATSPRSDILMNLPALEKLETMLLGILDSFDKAEFWYADQRKQSLSETKKPSSFKRNEDKWWLPEPCVPESGLSDSLHRELQHKRDQASQIHKMAMEINNAILSEMQIPSSFIDTLPKTGKVGTGDAIYRYMSSGDQFSPDHLLDFLNLSSEHEALEVADRVEAAMYVWRRKASITHVVTKWENVTELNADGDKNLILASRARSLLLCLKQRFPGLSQTTLDTSKIHYNKDIGQAILESYSRVLESLAYSIVSWIDDVLLADENAKQGNSTRIQKQVFSQVSPQR

>RopGEF11D TraesCS6D02G388300.1 peptide: TraesCS6D02G388300.1 pep:protein_coding

MGDSSAFPGFHSQYSYDRDYARPLFRVASFSSERGGDEHGHEHSPRGRGGAMARTASFKVTAAPSRLSQAMSKLSMKKLQQAVDERSVEDEEMELMKEKYTKLLLGEDMSGGGKGVCTAVAISNAITNLYATVFGTCHRLQSLPPEKRSMWNREMDCLLSICEYIVEFAPTVQARPDGSTHDVMATSPRSDILMNLPALEKLETMLLGILDSFDKAEFWYADQRKQSFSETKKPSFKRNEDKWWLPEPCVPESGLSDALHRELQHKRDQASQIHKMAMEINNAILSEMQIPSSYIETLPKTGKVGTGDVIYRYMSSGDQFSPDHLLDFLNLSSEHEALEIADRVEAAMYVWRRKASMTHVVTKWENVTELNADGDKNLILASRARSLLLCLKQRFPGLSQTTLDTSKIHYNKDIGQAILESYSRVLESLAYSIVSWIDDVLLADENAKQGNSTRIQKQVFSQVSPQR
