## Supplementary File S2 for "Characterization of the RopGEF gene family in *Triticum aestivum*, bread wheat"

***Triticum aestivum* RopGEF nucleotide sequences for CDS**

Sequences taken from Ensembl Plants

>RopGEF1A Triticum TraesCS1A02G208700.1 cds:protein_coding

ATGGCGGATAGCAGCAACAGCCCGTCGACCTCGGTGTCCGACGAGAGCTCCGAGGCGGAGGCGCAGTGCTGCTCGTCGTCGTCCACGGCGCCGAGCCTGCACGACACGGTGGACTTCAGCCGCACCGCCTCGGACGTGTCCACCTTCTCGGACCGCAGCGTTGACCACAGCGGGCCCTTCGGGACGGCCGCCGTGTCCAAGCTCATCGGCGGCCGCGGCTCCCCCGCCGCCGCGCTCAGCCGGCTCAGCATGAAGCCCCGCGCCGACGTGCTCGACCGCCGCTCCGCCGAGGACGAGCTGGACCTGGTCAAGGAGCGGTTCTCCAAGCTGCTGCTGGGCGAGGACATGTCCGGCGGCGGCAAGGGCGTCTGCACCGCCGTCGCCATCTCCAACGCCATCACCAACCTCTACGCCACGGTCTTCGGGAACTGCCACAAGCTGGAGCCGCTGCCGGCGGGGAAGAAGGCCATGTGGAGGAGGGAGATGGACTGCCTCCTCGCCGTCTGCGACTACATCGTCGAGTTCTACCCCTCCACGCAGCCGCTCTCCGACGGCACCCGCGTCGAGGTCATGGCCACCAGGCCAAGATCCGACATCTACATCAACCTCCCCGCCCTCGAGAAGCTCGACGCCATGCTCATCGAGATCATGGACAGCTTCCAGAAGGCGGAGTTCTGGTACGCGGACGCCGGGACGAGGTCGTTCGGGTCGGTGACCTCGTCGTCCTCGCCGTCGTCGTCGTTCCGGCGGTCTACGACGACGGCCCACCGGAACGAGGACAAGTGGTGGGTGCCGGTGCCGTGCGTCCCGGAGGGCGGGCTGTCCGTGAAGGCGCGCAAGGAGCTCCGGCAGAGGCGCGACTGCGCGAACCAGATCCACAAGGCGGCCGTGGCCATCAACAGCGGCGTGCTGAGCGACATGGAGGTGCCGGAGTCGTTCATGGCGCTGCTCCCGAAGAGCGGCAAGGCGAGCGTGGGGGACGCGGTGTACCGCGCCATGCACAGCTCCGACAAGTTCTCGCCGGACTACCTCCTGGACTGCGTGGACGTGTCGTCGGAGCACGAGGCGCTGGCGCTGGCCGACCGGGTGGAGGCGGCCATGTACGTGTGGCGGCGCAAGGCGACGGCGAGCCACGGCGTCGGGAGGTCGGCGCAGTGGAGCCGGGTCAAGGAGCTCGCCGCGGCCGCCGACGACGGCGGCGAGGGCGGCAAGAACGTGGCGCTGGCCGGCAGGGCCGAGAGCCTCCTCCTCTGCATCAAGCACCGCTTCCCCGGCCTCTCCCAGACCACCCTCGACACCAGCAAGATCCAGTTCAACAAGGATGTTGGGCAGGCGATCCTGGAGAGCTACTCGAGGGTGCTGGAGAGCCTGGCGTTCAACATCGTGTCGTGGACGGACGAGGTTCTTTTTGCCGACAAGGCTGCCAGGAAATGA

>RopGEF1B Triticum-TraesCS1B02G222700.1 cds:protein_coding

ATGGCTGACAGCAGCAGCAGCCCGTCGGTCTCATTGTCCGACGAGAGCTCCGAGGCAGAGGCGCAGTGCTGCTCGTCGTCGTCCACGGCGCCGAGCCTGCACGACACGGTGGACTTCAGCCGCACCGCCTCGGACGTGTCCACCTTCTCGGAGCGCAGCGTTGACCACAGCGGGCCCTTCGGGACGGCCGCCGTGTCCAAGCTCATCGGCGGCCGCGGCTCCCCCGCCGCCGCGCTCAGCCGGCTCAGCATGAAGCCCCGCGCTGACGTGCTCGACCGCCGCTCCGCCGAGGACGAGCTGGACCTGGTCAAGGAGAGGTTCTCCAAGCTGCTGCTGGGCGAGGACATGTCCGGCGGCGGCAAGGGCGTGTGCACCGCTGTCGCCATCTCCAACGCCATCACCAACCTCTACGCGACGGTCTTCGGGAACTGCCACAAGCTGGAGCCGCTGCCGGCGGGGAAGAAGACCATGTGGAGGAGGGAGATGGACTGCCTCCTCGCCGTCTGCGACTACATCGTCGAGTTCTACCCCTCCACGCAGCCGCTCTCCGACGGCACCCGCGTCGAGGTCATGGCCACCAGGCCAAGATCCGACATCTACATCAACCTCCCCGCCCTCGAGAAGCTCGACGCCATGCTCATCGAGATCATGGACAGCTTCCAGAAGGCGGAGTTCTGGTACGCGGACGCCGGGACGAGGTCGTTCGGGTCGGTGACCTCGTCGTCCTCGCCGTCGTCGTCGTTCCGGCGGTCGACGACAACGACGACCCAGCGGAACGAGGAGAAGTGGTGGGTGCCGGTGCCGTGCGTCCCGGAGGGCGGGCTGTCCGTGAAGGCGCGCAAGGAGCTCCGTCAGAGGCGCGACTGCGCGAACCAGATCCACAAGGCGGCCGTGGCCATCAACAGCGGCGTGCTGAGCGACATGGAGGTGCCGGAGTCGTTCATGGCGCTGCTCCCGAAGAGCGGCAAGGCGAGCGTCGGGGACGCGGTGTACCGCGCCATGCACAGCTCCGACAAGTTCTCGCCGGACTACCTGCTGGACTGCGTGGACGTGTCGTCGGAGCACGAGGCGCTGGCGCTGGCCGACCGGGTGGAGGCGGCCATGTACGTGTGGCGGCGCAAGGCGACCGCGAGCCACGGCGTCGGCAGGTCGGCGCAGTGGAGCAGGGTCAAGGAGCTCGCCGCGGCCGCCGACGACGGCGGCGAGGGCGGCAAGAACGTGGCCCTGGCCGGCAGGGCCGAGAGCCTCCTCCTCTGCATCAAGAACCGCTTCCCCGGCCTCTCCCAGACCACCCTCGACACCAGCAAGATCCAGTTCAACAAGGATGTTGGGCAGGCGATCCTGGAGAGCTACTCGAGGGTGCTGGAGAGCCTGGCGTTCAACATCGTCTCGTGGACGGACGAGGTTCTTTTTGCCGACAAGGCTGCCAGGAAATAA

>RopGEF1D Triticum-TraesCS1D02G211900.1 cds:protein_coding

ATGGCTGACAGCAGCAGCAGCCCGTCGGTCTCGTTGTCCGACGAGAGCTCCGAGGCGGAGGCGCAGTGCTGCTCGTCGTCGTCCACGGCGCCGAGCCTGCACGACACGGTGGACTTCAGCCGCACCGCCTCGGACGTGTCCACCTTCTCGGAGCGCAGCGTTGACCACAGCGGGCCCTTCGGGACGGCCGCCGTGTCCAAGCTCATCGGCGGCCGCGGCTCCCCCGCCGCCGCGCTCAGCCGGCTCAGCATGAAGCCCCGCGCCGACGTGCTCGACCGCCGCTCCGCCGAGGACGAGCTGGACCTGGTCAAGGAGCGGTTCTCCAAGCTGCTGCTGGGCGAGGACATGTCCGGCGGCGGCAAGGGCGTGTGCACCGCCGTCGCCATCTCCAACGCCATCACCAACCTCTACGCCACGGTGTTCGGGAACTGCCACAAGCTGGAGCCGCTGCCGGCGGGGAAGAAGGCCATGTGGAGGAGGGAGATGGACTGCCTCCTCGCCGTCTGCGACTACATCGTCGAGTTCTACCCCTCCACGCAGCCGCTCTCCGACGGCACCCGCGTCGAGGTCATGGCCACCAGGCCAAGATCCGACATCTACATCAACCTCCCCGCCCTCGAGAAGCTCGACGCCATGCTCATCGAGATCATGGACAGCTTCCAGAAGGCAGAGTTCTGGTACGCAGACGCCGGGACGAGGTCGTTCGGGTCGGTGACCTCGTCGTCCTCGCCGTCGTCGTCGTTCCGGCGGTCTACGACGACGACCCAGCGGAACGAGGACAAGTGGTGGGTGCCGGTGCCGTGCGTCCCGGAAGGCGGGCTGTCCGTGAAGGCGCGCAAGGAGCTCCGGCAGAGGCGCGACTGCGCGAACCAGATCCACAAGGCGGCCGTGGCCATCAACAGCGGCGTGCTGAGCGACATGGAGGTGCCGGAGTCGTTCATGGCGCTGCTCCCGAAGAGCGGCAAGGCGAGCGTGGGGGACGCGGTGTACCGCGCCATGCACAGCTCCGACAAGTTCTCGCCGGACTACCTGCTGGACTGCGTGGACGTGTCGTCGGAGCACGAGGCGCTGGCGCTGGCCGACCGGGTGGAGGCGGCCATGTACGTGTGGCGGCGCAAGGCGACCGCGAGCCACGGCGTGGGCAGGTCGGCGCAGTGGAGCCGGGTGAAGGAGCTCGCCGCGGCCGCCGACGACGGCGGCGAGGGCGGCAAGAACGTGGCGCTGGCCGGCAGGGCCGAGAGCCTCCTCCTCTGCATCAAGCACCGCTTCCCCGGCCTCTCCCAGACCACCCTCGACACCAGCAAGATCCAGTTCAACAAGGATGTTGGGCAGGCGATCCTGGAGAGCTACTCGAGGGTGCTGGAGAGCCTGGCGTTCAACATCGTCTCGTGGACGGACGAAGTTCTTTTTGCCGACAAGGCTGCCAGGAAATGA

>RopGEF2A TraesCS1A02G392100.1 cds:protein_coding 1686 NT

ATGGCGCCGCCGTTCCTCAAGACCGGGCACGGCCGCGACTCCAGGTTCTCCTTCAGGCGGCGCAAGTCCGGGAAGGCGTCGTCCACGCCCTCCTCGCCGCTCTCCTCGGTCTCGTCGGAGGACGTGGCCCTCGACCCGGGGAGCCCCACGATGGAGCCCTCGTCCAAGGCCCAGACGCTGCCGTGCGCCAGGCGGATGCTCTCCAGGAGCAGCTGCGGGTCCAGGGGCAAGCTTTCGGTCGACCTCATCCCGCCGCCGCTCGCCGGCGGCCCTTCCGACGGGCCAAGGCCGTCCACGTCCGCCGCGCCGCCCCAGAAGCCCCCTCCACGGCCCGAGGGCCCGCCTTCAGACACGGACATGGTGAAGGAGAAGTTCTCCAAGCTGCTGCTGGGGGAGGACATGTCCGGCACCGGCAAAGGGGTCTCCTCGGCTCTCGCTCTCTCCAACGCCATCACCAATCTTGCAGCTTCCGTGTTCGGTGAGCAGCGGCGTCTCCAACCGATGGCCCCTGAGCCGAAGGCTCGGTGGACAAAGGAGATCGACTGGCTTCTCTCTGTCACCGATTTCATCGTCGAGTTCGTTCCTTCACGCCAGGTGGTTGAGGATGGCAGCACCATGGAGGTTATGATAACTCAGCAACGCAGAGATCTGCTGATGAACATCCCGGCATTGCGCAAGCTTGACGGAATGCTCCTTGACTATCTCGATAGTTTCGGCGACAAGCAGGAGTTTTGGTATGTGAAGAAAAATGACAATGAATCCGAGAAGGGCGACGCGGCGGAGCAGAGTGACAAATGGTGGCTCCCGACGGTCAAGGTCCCTCCCGAGGGTCTGTCAGACTCCACGAGGAGATGGCTTCAGCACCAGAAGGAGCTCGTCAACCAAGTCTTGAAGGCAACAATGGCCATCAATGCTAATGTTATCATGGAGATGGATGTTCCAGAAGCATACATGGAGTCTCTGCCTAAGAATGGGAAATCCACCCTTGGGGACTCGATGTACAAGCTTATAACCGACGATTATTTCAACCCCGAAGAACTCATAGCAACGGTTGACCTGTCGAACGAGTACAACATTGTCGATCTGAAGAACCGGATTGAAGCGTCGGTCGTCATTTGGCAGAAGAAAATGCAGAGGGATGGCAAGTGGGGCCATGGCGTTAGCCACGAGAAGCGGGGCCGATTCGAGGGGAGGGCGGAGAACGTTCTTCTCCTACTCAAGCACAGGTTTCCAGGGATTTCCCAATCAGCTCTGGACATCAGCAAAATCCAATACAACAGGGATGTTGGGAGTGCCATTCTGGAGAGCTACTCAAGGACGCTCGAGAGCCTAGCCTACACCGTAATGTCCCGCATCGAGGACGTTCTCCACGCCGACTCCCTCACCCAAGACCCCAAGCAAGGGGACTCGTTGCGGATGCCGAGCTTGACATCCGATGACACGGACACGGTGGTCCAAGACGCCAAGGACGAGATGGGGAGGCTGGGAAGAATGGAGCCGGTTAACTCGACATTGTTCGACCTCGTGGGGCCTCGGGACGGCACCATCGAGACCATGATACTAGAATCACAGGATCCCCAGGGCAAGAAGCTGAGCAAGGTCTCCAAGATCGGCACCAAGAGGTACTCCTACCTGGACAAGCTTGAGAATCTGGGCGGAGCACGGAGCCCCATATCTAGACACTAG

>RopGEF2B TraesCS1B02G420200.1 cds:protein_coding 1689 nt

ATGGCGCCACCGTTCCTCAAGACCGGGCACGGCCGCGACTCCAGGTTCTCCTTCAGGCGGCGCAAGTCGGGCAAGGCGTCGTCGACGCCCTCGTCGCCGCTCTCGTCGGTGTCGTCCTCGGCGTCGTCGGAGGACGTGGTCCTCGACCCTGGGAGCCCGACGATGGAGCCGTCGACCAAGACCCAGACGCTGCCGTGCGCCAGGCGGATGCTCTCCCGGAGCAGCTGCGGGTCCAGGGGCAAGCTGTCGGTCGACCTCATCCCGGCGCCGCTCGCCGGCGGCCCGTCCGACGCGCCCAGGCCGTCCACCTCGGCCGCGCCGCCCCCCAAGCCCGCGCCCCGGCCGGAGGGCCCGCCATCAGACATGGACATGGTGAAGGAGAAGTTCTCCAAGCTGCTGCTGGGGGAGGACATGTCCGGCAGCGGCAAAGGAGTCTCCTCGGCTCTTGCTCTGTCCAATGCCATCACCAATCTTGCAGCTTCCGTGTTCGGTGAGCAGCGGCGTCTCCAACCGATGGCCCCTGAGCAGAAGGCTCGGTGGACAAAGGAGATCGACTGGCTTCTCTCCGTCGCCGATTTCATCGTCGAGTTCGTTCCTTCACGCCAGGTGGCCGAGGATGGCAGCACCATGGAGGTTATGATAACTCAGCAACGCAGAGATCTGCTGATGAACGTCCCGGCATTGCGCAAGCTTGACGGAATGCTCCTTGACTATCTCGATAGTTTCAGCGACAAGCAGGAGTTTTGGTATGTGAAGAAAAATGACAATGAATCCGAGAAGGGTGACCCAGCGGAGCAGAGTGACAAGTGGTGGCTCCCGACGGTCAAGGTCCCTCCCGAGGGTCTGTCAGACTCGACGAGGAGATGGCTTCATCACCAGAAGGAGCTTGTCAACCAAGTCTTGAAGGCAACAATGGCCATCAATGCTAATGTTCTCATGGAGATGGATATTCCAGAAGCTTACATGGAGACTCTGCCTAAGAATGGGAAATCTACCCTCGGGGACTCGATGTACAAGCTTATAACTGACGATTATTTCGACCCCGAAGAACTCATAGCAACGGTAGACCTGTCGAACGAGTACAACATTGTTGATCTGAAGAACCGGATCGAAGCATCGGTCGTCATTTGGCAAAAGAAAATGCAGAGGGACGGCAAGTGGGGCCATGGCGTCAGCCACGAGAAGCGGGGCCGATTTGAGGGGAGGGCAGAGAACGTTCTTCTCCTCCTCAAGCACAGATTTCCAGGGATTTCCCAATCAGCTCTGGACATCAGCAAAATCCAGTACAACAAGGATGTTGGGAGTGCCATTCTGGAGAGCTACTCAAGGACGCTTGAGAGCCTAGCCTACACCGTAATGTCCCGCATCGAAGACGTTCTCCACGCCGACGCCCTCGCCCAAGACCCCAAGAATGGGGACTCAATGAGGATGCCGAGCTTAACAACCGACGACACAGACACAGTGGTCCAAGACGCCAAGGACGAGATGGGGAGGCTGGGAAGGATGGAGCCGGTTAACTCGACATTGTTCGACTACGTGGGGCCCCGGGACGGCACCATCGAGACCATGATACTAGGGTCGCAGGATCCCCAAGGTAAGAAGCTGAGCAAGATCTCCAAGATCGGCACCAAGAGGTACTCCTACCTGGACAAGCTTGAGAACCTGGGCGGAGCACGGAGCCCCATATCTAGACACTAG

>RopGEF2D TraesCS1D02G400200.2 cds:protein_coding 1698 nt

ATGGCGCCGCCGTTCCTCAAGACCGGGCACGGCCGCGACTCCAGGTTCTCCTTCAGGCGGCGCAAGTCCGGGAAGGCGTCGTCGACGCCCTCGTCGCCGCTCTCGTCGGTTTCGTCCTCGGCGTCGTCGGAGGACGTGGTCCTCGACCCTGGAAGCCCGACGATGGAGCCGTCGACCAAGACCCAGACGCTGCCGTGCGCCAGGAGGATGCTCTCCCGGAGCAGCTGCGGGTCCAGGGGCAAGCTTTCGGTCGACCTCATCCCGGCGCCGCTCGCCGGCGGCCCGTCCGACGCGCCCAGGCCGTCCACGTCGGCCGCGCCGCCCCCCAAGCCCGCGCCCCGGCCCGAGGGCCCGCCATCAGACATGGACATGGTGAAGGAGAAGTTCTCCAAGCTGCTGCTGGGGGAGGACATGTCCGGCAGCGGCAAAGGAGTCTCCTCGGCTCTTGCTCTGTCCAATGCCATCACCAATCTTGCAGCTTCCGTGTTCGGTGAGCAGCGGCGTCTCCAACCGATGGCCCCTGAGCCGAAGGCTCGGTGGACAAAGGAGATCGACTGGCTTCTCTCTGTCACCGATTTCATCGTCGAGTTTGTTCCTTCACGCCAGGTGGCCGAGGATGGCAGCACCATGGAGGTTATGATAACTCAGCAACGCAGAGACCTGCTGATGAACATCCCGGCATTGCGCAAGCTTGACGGAATGCTCCTTGACTATCTCGATAGTTTCGGCGACAAGCAGGAGTTTTGGTATGTGAAGAAAAATGACAATGAATCTGAGAAGGGCGACGCGGCGGAGCAGAGTGACAAATGGTGGCTCCCGACGGTCAAGGTCCCTCCCGAGGGTCTGTCAGACTCGACGAGGAGATGGCTTCAGCACCAGAAGGAGCTCGTCAACCAAGTCTTGAAGGCAACAATGGCCATCAATGCTAATGTTCTCATGGAGATGGATGTTCCAGAAGCTTACATGGAGACTCTGCCTAAGAATGGGAAATCCACCCTCGGGGACTCGATGTACAAGCTTATAACCGACGATTATTTCAACCCCGAAGAACTCATAGCAACGGTTGACCTGTCAAATGAGTACAACATTGTTGATCTGAAGAACCGGATTGAAGCGTCGGTCGTCATTTGGCAAAAGAAAATGCAGCGGGACGGCAAGTGGGGCCATGGCGTCAGCCACGAGAAGCGGGGCCGGTTCGAGGGGAGGGCGGAGAACGTTCTTCTCCTCCTCAAGCACAGGTTTCCAGGGATTTCCCAATCAGCTCTGGACATCAGCAAAATCCAATACAACAGGGATGTTGGGAGTGCCATTCTGGAGAGCTACTCAAGGACGCTCGAGAGCCTAGCCTACACCGTCATGTCCCGCATCGAGGACGTTCTCCATGCCGACTCCCTCACCCAAGACCCCAAGCAAGGGGACTCGTTGCGGATGCCGAGCTTGACATCCGATGACACGGACACGGTGGTCCAAGACGCCAAGGACGAGATGGGGAGGCTGGGAAGAATGGAGCCGGTTAACTCGACATTGTTCGACTACGTGGGGCCTCGGGATGGCACCATCGAGACCATGATACTAGAATCACAGGATCCCCAGGGCAAGAAGCTGAGCAAGGTCTCGAAGATCGGCACCAAGAGGTACTCCTACCTGGACAAGCTTGAGAACCTGGGCGGAGCACGCAGCCCCATATCTAGACACTAG

>RopGEF3A TraesMAC6A03G03321170.1 cds:protein_coding

ATGGTGCGGTTCCTCCGGCGGCATAGCCTTGACAAGAGCAACTCGCACACCCACCTACGGAAGGAGGAGCAAGAGAGCAACAGCTGTACAGAAAGCGACACGGCGGAGATGCAAGAGCCCGGTGGCAATGGCGGCGGGGGTGCTCCCCCGCTGCCCAACGGCCGGACGGCGCCTCGCTCCCGTCTCGCACGCGACGGGCCGCCCTCAGATTTGGACGTGATGAAGGAGAGATTTGCGAAGCTGCTGCTTGGAGAGGACATGTCAGGGACCGGGAAAGGCGTGCCGTCGGCTCTAGCGCTGTCCAACGCCATCACCAACCTGGCCGCGTCCGTCTTTGGGGAGCACCGCAAGCTGGAACCCATGGCGCCGGACACCAAGGAGCGGTGGAAGAAGGAGGTCGGCTGGTTGCTGTCCGTCACCGACCACATCGTCGAGTTTGTCCCGACAAGACAGACCGCCGAGAACGGCACTACCATGGAGATCATGTCGACAGCGCAGCGTCGCGACCTGCAGATGAATATCCCCGCTCTGCGCAAGCTAGACGCCATGCTGATTGGTTACATGGACAACTTCGTGGACCAGACCGAGTTCTGGTACGAGAAGGGCGGCGACAACAAGCGCGACGACGACAAGTGGTGGATGCCGACGGTGAAGGTGCCGGCGGAGGGCCTGTCGGATGTGACCCGCAAGTGGCTGCAGTACCAGAAGGAGTGCGTGAACCAGGTGCTCAAGGCCGCCATGGCCATCAACGCGCAGGTGCTGGTGGAGATGGAGATCCCAGAGATCTACATCGAGTCGCTCCCCAAGAAGGGCAAGACGAGCCTGGGCGACGCCATCTACCGGAGCATCACCGACGAGGAGTTCGATCCGATCGAGTTCCTGGAAGGGGTGGACCTGTCGACGGAGCACAAGGTGCTTGATCTCAAGAACCGCATCGAGGCCTCCACCATCATCTGGAAGCGCAAGATGCAGACCAAGGACGCCAAGTCCTCCTGGGGTTCCATCATCAGCTTCGAGAAGCGCGAGCAGTTCGAGGAGCGCGCCGAGACCATCCTCCACCTCCTCAAGCTTCAGTTCCCCGGAGCCCCACAGTCACAGCTCGACATCTCCAAGATCCAATACAACAGGGATGTTGGTTACGCGCTCCTGGAGAGCTACTCGCGCGTCCTAGAGAGCCTGGCGTATAGCGTGATCTCGAGGATCGAGGACGTGCTGGGTGCGGACGCGGCGGCCACGAACCTGACGGCGAGCGAGGCGGCTCGGAGGCAGCTGGAGATGAACGCGCCAAGGAAGCTGGACGCCAGGGAGGAGCTGGAGAAGCTCAACGAGGCGCCGGCGTCCATGACGCTCTACGACTTCATGGGATGGCACTTCGACCAGGACGAGCTCATGAGGAAGAAGGAGGGGGGCACGCTCGACGAGGCCGGCGAGGCCATGCTGCTCAAGAAGGCGCCAAGCCTCGCCCCCAAGAAGTTCTCCTACGTGGACAGCCTCACCGGCGGCGTAAGGAGCCCCTCCGCGCGTCACTGA

>RopGEF3B TraesMAC6B03G03521990.1 cds:protein_coding

ATGGTGCGGTTCCTCCGGCGGCATAGCCTTGACAAGAGCAACTCGCACACCCACCTACGGAAGGAGGAGGAAGAGAGCAACAGCTGTATAGAAAGCGACACGGCGGAGATGCAAGAGCCCGGTGGCAATGGTGGCGGGGGTGCTCCCCCGCTGCCCAACGGCCGGACGGCGCCTCGCTCCCGTCTCGCACGCGACGGGCCGCCCTCAGATTTGGACGTGATGAAGGAGAGATTCGCGAAGCTGCTGCTTGGAGAGGACATGTCAGGGACCGGGAAAGGCGTGCCGTCGGCTCTAGCGCTGTCCAACGCCATCACCAACCTGGCCGCGTCCGTCTTTGGGGAGCACCGCAAGCTGGAACCCATGGCGCCGGACACCAAGGAGCGGTGGAAGAAGGAGGTCGGCTGGTTGCTGTCCGTCACGGACCACATCGTCGAGTTTGTCCCGACAAGACAGACCGCCGAGAACGGTACTACCATGGAGATCATGTCGACAGCGCAGCGTCGCGACCTGCAGATAAACATCCCCGCTCTGCGCAAGCTGGACGCCATGCTCATTGGTTACATGGACAACTTCGTGGACCAGACCGAGTTCTGGTACGAGAAGGGCGGCGACAACAAGCGCGACGACGACAAGTGGTGGATGCCGACGGTGAAGGTGCCGGCGGAGGGCCTGTCCGATGTGACCCGCAAGTGGCTGCAGTACCAGAAGGAGTGCGTGAACCAGGTGCTCAAGGCCGCCATGGCCATCAACGCGCAGGTGCTGGTGGAGATGGAGATCCCAGAGATCTACATCGAGTCGCTCCCCAAGAAGGGCAAGACGAGCCTGGGCGACGCCATCTACCGGAGCATCACCGATGAGGAGTTCGATCCGATCGAGTTCCTGGAAGGGGTGGACCTGTCGACGGAGCACAAGGTGCTTGATCTCAAGAACCGCATCGAGGCCTCCACCATCATCTGGAAGCGCAAGATGCAGACAAAGGACGCCAAGTCCTCCTGGGGTTCCATCATCAGCTTCGAGAAGCGCGAGCAGTTCGAGGAGCGCGCCGAGACCATCCTCCACCTCCTCAAGCTTCAGTTCCCCGGAGCCCCACAGTCACAGCTCGACATCTCCAAGATCCAATACAACAGGGATGTTGGTTACGCTCTCCTAGAGAGCTACTCGCGTGTCCTAGAGAGCCTGGCGTATAGCGTGATCTCGAGGATCGAGGACGTGCTGGGTGCGGACGCGGCGGCCACGAACCTGACGGCGAGCGAGGCGGCGCGGAGGCAGCTGGAGATGAACGCGCCAAGGAAGCTGGACGCCAGGGAGGAGCTGGAGAAGCTCAACGAGGCGCCTGCGTCCATGACGCTCTACGACTTCATGGGATGGCACTTCGACCAGGACGAGCTCATGAGGAAGAAGGAGGAGGGCACGCTCGACGAGGCCGGCGAGGCCATGCTGCTCAAGAAGGCGCCAAGCCTCGCCCCCAAGAAGTTCTCCTACGTGGACAGCCTCGCCGGCGGCGTAAGGAGCCCCTCCGCGCATCACTGA

>RopGEF3D TraesCS6D02G183300.1 cds:protein_coding 1530 nt

ATGGTGCGGTTCCTCCGGCGGCATAGCCTTGACAAGAGCAACTCGCACACCCACCTACGGAAGGAGGAGCAAGAGAGCAACAGCTGTACAGAAAGCGACACGGCGGAGATGCAAGAGCCCGGTGGCAATGGCGGCGGGGGTGCTCCCCCGCTGCCCAACGGCCGGACGGCGCCTCGCTCCCGTCTCGCACGCGACGGGCCGCCCTCAGATTTGGACGTGATGAAGGAGAGATTTGCGAAGCTGCTGCTTGGAGAGGACATGTCAGGGACCGGGAAAGGCGTGCCGTCGGCTCTAGCGCTGTCCAACGCCATCACCAACCTGGCCGCGTCCGTCTTTGGGGAGCACCGCAAGCTGGAACCCATGGCGCCGGACACCAAGGAGCGGTGGAAGAAGGAGGTCGGCTGGTTGCTGTCCGTCACCGACCACATCGTCGAGTTTGTCCCGACAAGACAGACCGCCGAGAACGGCACTACCATGGAGATCATGTCGACAGCGCAGCGTCGCGACCTGCAGATGAACATCCCCGCTCTGCGCAAGCTGGACGCCATGCTCATTGGTTACATGGACAACTTCGTGGACCAGACCGAGTTCTGGTACGAGAAGGGCGGCGACAATAAGCGCGACGACGACAAGTGGTGGATGCCGACGGTGAAGGTGCCGGCGGAGGGCCTGTCGGATGTGACCCGCAAGTGGCTGCAGTACCAGAAGGAGTGCGTGAACCAGGTGCTCAAGGCCGCCATGGCCATCAACGCGCAGGTGCTGGTGGAGATGGAGATCCCAGAGATCTACATCGAGTCGCTGCCCAAGAAGGGCAAGACGAGCCTGGGCGACGCCATCTACCGGAGCATCACCGACGAGGAGTTCGATCCGATCGAGTTCCTGGAAGGGGTGGACCTGTCGACGGAGCACAAGGTGCTTGATCTCAAGAACCGCATCGAGGCCTCCACCATCATCTGGAAGCGCAAGATGCAGACCAAAGACGCCAAGTCCTCCTGGGGTTCCATCATCAGCTTCGAGAAGCGCGAGCAGTTCGAGGAGCGCGCCGAGACCATCCTCCACCTCCTCAAGCTTCAGTTCCCCGGAGCCCCACAGTCACAGCTCGACATCTCCAAGATCCAATACAACAGGGATGTTGGTTACGCGCTCCTGGAGAGCTACTCGCGTGTCCTAGAGAGCCTGGCGTATAGCGTGATCTCGAGGATCGAGGACGTGCTGGGTGCGGACGCGGCGGCCACGAACCTGACGGCGAGCGAGGCGGCGCGGAGGCAGCTGGAGATGAACGCGCCAAGGAAGCTGGACGCCAGGGAGGAGCTGGAGAAGCTCAACGAGGCGCCGGCGTCCATGACGCTCTACGACTTCATGGGATGGCACTTCGACCAGGACGAGCTCATGAGGAAGAAGGAGGAGGGCACGCTCGACGAGGCGGGCGAGGCCATGCTGCTCAAGAAGGCGCCAAGCCTCGCCCCCAAGAAGTTCTCCTACGTGGACAGCCTCGCCGGCGGCGTAAGGAGCCCCTCCGCGCGTCACTGA

>RopGEF4A TraesCS6A02G270900.1 cds:protein_coding 1632 NT

ATGAGGATGAAGACGCTGGCCTGCTGCCGGCGGCGGCCGCAGGACTTCAGCGTCGACATGGACCAAGAGCCGGAAAAGGTGACGACATACAATGGCCTCGAGAGCTGCATTTTCAATAGTTCCTCATATGATGAGGATAGTGGCGTTAGTGCAACAACAGGGGCGGATGGCTGTGTCACCGCTGATTCCCTTGAAGATGAAGCTTCAAGTTGCTCCTCCAGCAAAGATGTTGATGGCTCTTCCTTCTCTTCCCAATGCCTTCCATTGAGCAAGCAGGAGGAGCATTCACTTTATGAGTTGGATACGCTCGATGCTATCCATCTACTCCCTGTCAAAGGGAAGAACCCAATCACATATACGTTGAGTGCTGCTGATATCGAAATCATGAAGGAGAAGTTTGCAAAGCTACTGCTTGGTGATGACGTTTCTGGAGGTGCCAGAGGAGTTTGCGCTGCTCTGGCCTTGTCCAATGGCATAACCAATCTCTCAGCCACTATTTTTGGAGAGCTGTGGAAGTTGGAACCATTGTGTGAGGAAAAAAAGATCAGGTGGCGGAAGGAAATGGACTGGTTGCTTTCTCCTACGACCTACATGGTCGAGCTGGTACCCACAAAGCAAAATGGAGCAGATGGGTGCATGTTTGAGATTATGACCCCGAAGGCCCGTTCAGACGTTCATGTGAACCTTCCTGCTCTACAGAAGCTTGATTCCATGCTAATTGAAGTTCTGGACTCAATGGTGGACACGGAGTATTGGTACGTGGAGAGTGGCAGCCGATCAGGTGGCCAGGGCAAAAATAATGGTGAAAGACAGACCAAAAAGTGGTGGCTTCCATCCCCTTGTGTCCCTGAACAAGGGCTATCTCAGTTTCAGCGAAAAAGGATTGTGTTTCAGGCTAAACTTGTTCATCAAATCCTCAAAGCTGCCAAGTCTATCAACGAACAAGTCCTGCTTCAGATCCCTATTCCCATGGCTGTTATGGACGCCCTTCCAAAGTCTGGCAGATCTAGCTTGGGGGAAGACCTGTACCATGCCATAACCACGGACTATATTCCCATCGAAGAAATCTTTGTTTCTCTGAGTCTGAAAACCGAGCATAGCGTGCTGGAGACCATGAACCGGTTAGAAGGTGCACTGTTTGCATGGAACCAAAGGATCTCAGAGGAGAGAAGCAGGAGGTCCCCTGCACGGCATTCGTGGAAGTTCATGAAGGACAGCTCGTCGGAGCTGGAGAAGATGTCGGCGTGCATCGAAAGGGTCGAGACCCTCATCCAGCTCTTGAAGTCCAGATTCCCCAACCTGCCTCCGACGTTCATCGACGTTGTGAAGGTCCAGTATAACGAGGACGTGGGGCACGCCATCGTGGAGGCCTACTCGAGGGTTCTTGTGGGGGTGGCGTTCAGCATACTGTCTCGGGTGGCGGAGATCATGCTGGAGGACGACCTGGTGAAGAAGCCCAACACGCCCATGGCCTCCCTCAAGTTCGACCTCTCCTCCGACGTGTACCTGGCGGGCATCACGGAGACGCCGCCCGGCCACATCCGGCGGTCCCTCATGGACCAGATCAGCATGGTCGACGGCCGCTTCGACGCCGTCGTCAAGAAGAGAGGGGCCAAGCAGCTCATGTGGTGA

>RopGEF4B TraesCS6B02G298000.1 cds:protein_coding 1632 NT

ATGAGGATGAAGACGCTGGCCTGCTGCCGGCGGCGGCCGCAGGACTTCAGCGTCGACATGGACCAAGAGCCGGAAAAGGTGACGACATACAATGGCCTCGAGAGCTGCATTTTCAACAGTTCCTCATATGATGAGGATAGTGGCGTTAGTGCAACAACAGGGGCGGATGGCTGTGTCACCGCTGATTCCCTTGAAGATGAAGCTTCAAGTTGCTCCTCCAGCAAAGATGTTGATGGCTCTTCCTTCTCTTCCCAATGCCTTCCACTGAGCAAGCAGGAGGAGCATTCACTTTATGAGTTGGATACACTCGATGCTATCCATCTACTCCCTGTCAAAGGGAAGAATCCAATCACATATACATTGAGTGCCGCTGATATTGAAACCATGAAGGAGAAGTTTGCAAAGCTACTGCTTGGTGATGACGTTTCTGGAGGTGCCAGAGGAGTTTGTGCTGCTCTGGCCTTGTCCAATGGCATAACCAATCTCTCAGCCACTATTTTTGGAGAGCTGTGGAAGTTGGAACCATTGTGTGAGGAAAAAAAGATCAGGTGGCGGAAGGAAATGGACTGGTTGCTTTCTCCTACGACCTACATGGTCGAGCTGGTACCCACAAAGCAAAATGGAGCAGATGGGTGCATGTTTGAGATTATGACCCCGAAGGCCCGTTCAGATGTTCATGTGAACCTTCCTGCTCTACAGAAGCTTGATTCCATGCTAATTGAAGTTCTGGACTCAATGGTTGACACGGAGTATTGGTACGTGGAGAGTGGTAGCCGATCAGGTGGCCGGGGCAAAAATAATGGTGAAAGACAGACCAAAAAGTGGTGGCTTCCATCCCCTTGTGTCCCTGAACAAGGTCTATCTCAGTCCCAGAGGAAAAGGATTGTGTTTCAGGCTAAACTTGTTCATCAAATCCTCAAAGCTGCCAAGTCTATCAACGAACAAGTCCTGTTTCAGATCCCTATTCCCATGGCTGTTATGGACGCCCTTCCAAAGTCTGGCAGATCTAGCTTGGGTGAAGACCTGTACCATGCCATAACCACGGACTATATTCCTATCGAAGAAATCTTTGTTTCTCTGAGTCTAAAAACCGAGCATAGCGTGCTCGAGACCATGAACCGGTTAGAAGGTGCACTTTTTGCATGGAACCAAAGGATCTCAGAGGAAAGAAGCAGGAAGTCTCCTGCACGGCATTCGTGGAAGTTCATGAAGGACAGTTCGTCGGAGCTGGAGAAGATGTCGGCGTGCATCGAAAGGGTCGAGACCCTCATCCAGCTTCTGAAGTCCAGATTCCCCAACCTGCCTCCAACGTTCATCGACGTCGTGAAGGTCCAGTATAACGAGGACGTGGGGCACGCCATTGTGGAGGCCTACTCGAGGGTTCTTGTAGGGGTGGCGTTCAGCATCCTGTCCCGGGTGGCGGAGATCATGCTGGAGGACGACCTGGTGAAGAAGCCCAACACGCCCATGGCCACCCTCAAGTTCGACCTCTCCTCCGACGTGTACCTGGCGGGCATCACCGAGACGCCGCCGGGCCACATACGGCGGTCCCTCATGGACCAGATCAGCATGGTCGACGGCCGATTCGACGCCGTCGTCAAGAAGAGAGGGGCCAAGCAGCTCATGTGGTGA

>RopGEF4D TraesCS6D02G244200.1 cds:protein_coding

ATGAGGATGAAGACGCTGGCCTGCTGCCGGCGGCGGCCGCAGGACTTCAGCGTCGACATGGACCAAGAGCCGGAAAAGGTGACGACATACAATGGCCTCGAGAGCTGCATTTTCAACAGTTCCTCATATGATGAGGATAGTGGCGTTAGTGCAACAACAGGGGCGGATGGCTGTGTCACCGCTGATTCCCTTGAAGATGAAGCTTCAAGTTGCTCCTCCAGCAAAGATGTTGATGGCTCTTCCTTCTCTTCCCAATGCCTTCCACTGAGCAAGCAGGAGGAGCATTCACTTTATGAGTTCGATACACTCGATGCTATTCATCTACTCCCTCTCAAAGGGAAGAATCCAATCACATATACGTTGAGTGCTGCTGATATTGAGATCATGAAGGAGAAGTTTGCAAAGCTACTGCTTGGTGATGACGTTTCTGGAGGTGCCAGAGGAGTTTGTGCTGCTCTGGCCTTGTCCAATGGCATAACCAATCTCTCAGCCACTATTTTTGGAGAGCTGTGGAAGTTGGAACCATTGTGTGAGGAAAAGAAGATCAGGTGGAGGAAGGAAATGGACTGGTTGCTTTCTCCTACGACCTACATGGTCGAGCTGGTACCTACAAAGCAAAATGGAGCAGATGGGTGCATGTTTGAGATTATGACCCCAAAGGCCCGTTCAGATGTTCATGTGAACCTTCCTGCTCTACAGAAGCTTGATTCCATGCTAATTGAAGTTCTGGACTCGATGGTGGACACAGAGTATTGGTACGTGGAGAGTGGTAGCCGATCAGGTGGCCGGGGCAAAAATAATGGTGAAAGACAGACCAAAAAGTGGTGGCTTCCATCCCCTTGTGTCCCTGAACAAGGTCTATCTCAGTTCCAGAGGAAAAGGATTGTGTTTCAGGCAAAACTTGTTCATCAAATCCTCAAAGCTGCCAAGTCTATCAACGAACAAGTCCTGCTTCAGATCCCTATTCCCATGGCTGTTATGGACGCCCTTCCAAAGTCTGGTAGATCTAGCTTGGGTGAAGACCTGTACCATGCCATAACCACGGACTATATTCCCATCGAAGAAATCTTTGTTTCTCTGAGTCTAAAAACCGAGCATAGCGTGCTCGAGACCATGAACCGGTTAGAGGGTGCACTGTTTGCATGGAACCAAAGGATCTCAGAGGAGAGAAGCAGGAGGTCCCCTGCACGGCATTCGTGGAAGTTCATGAAGGACAGTTCGTCGGAGCTGGAGAAGATGTCGGCGTGCATCAAAAGGGTCGAGACCCTCATCCAGCTTCTGAAGTCCAGGTTCCCCAACCTGCCTCCAACGTTCATCGACGTCGTGAAGGTCCAGTATAACGAGGATGTGGGGCACGCCATTGTGGAGGCCTACTCGAGGGTTCTTGTAGGGGTGGCGTTCAGCATCCTGTCCCGGGTGGCGGAGATCATGCTGGAGGACGACCTGGTGAAGAAGCCCAACACGCCCATGGCCACCCTCAAGTTCGACCTCTCCTCCGACGTGTACCTGGCGGGCATCACCGAGACGCCGCCGGGCCACATCCGGCGGTCCCTCATGGACCAGATCAGCATGGTCGACGGCCGCTTCGATGCCGTCGTCAAGAAGAGAGGGGCCAAGCAGCTCATGTGGTGA

>RopGEF5A TraesCS3A02G364400.1 cds:protein_coding

ATGGGGAGCGGGGAGGAGGAGAGGGGCGGCGTGAGCGAGGCCGCCTTCACGGACTCGGCCGACGGGAGCAGCTCCAGCTCCGACGCCGCCTCCACCGACGACTGGCCCGCCCTCGCGCTCGCAGCGCCCAAGAAAGCGCCGCCTTGCAGCGGCGCCCCCGACGCCGAGATGGCCGGCAAGCTGAAGCGCCGAGGTGGCCCAGAGACGGAGATGATGAAGGAGCGGTTCGCGAAGCTGCTCCTCGGCGAGGACATGTCCGGGAGCGGCAAGGGCGTCTGCACGGCGCTCGCCATCGCCAACGCCATCACCAACCTCTGCGCCACCATCTTCGGGCAGCTGTGGAGGCTGGAGCCGCTGCCGCCGGAGAAGGCGGCCATGTGGCGGCGAGAGATGGACTGGCTGCTCTGCATCAGCGACCACATCGTCGAGCTCGTCCCCACCTGGCAGTCCTTCCCCGACGGAACCAGGCTCGAGATCATGACAAGCAGGCCACGGTCAGATCTGTACATCAATCTGCCAGCACTTCGGAAGCTAGACCATATGCTCCTTGAAATCCTGGACAGCTTCAGGGACACAGAGTTTTGGTACGTCGACCAAGGGATATGCGCGGCGGACTGCGATGGCTCCGCCTCGTTCCGGGCGGCCTTCCACCGCCGCGACGACAAATGGTGGCTGCCGGTGCCCCGGGTGCCACCCGGGGGCCTCCGCGACAAGACGAGGAAGCAGTTGCAGCACAAGCGCGACTGCGCGAACCAGATCCTCAAGGCTGCCATGGCCATCAACAGCAACGCCTTGGCAGAGATGGATGTCCCCGAATCATACCTCGACTCTCTGCCAAAGAACGGGAGGGCGACCTTGGGCGACGTGATATACCGCTACATAACGTCGGATCACTTCTCCCCCGAGTGCCTTCTCGACAGCCTAGACCTGTCGACGGAGTACCAGGCCCTGGAGATTGCCAGCCGTGTCGAGGCGTCGGTCCACGTGTGGCGCCGCAGGGTGCCCGCGAAACCGGCGAACGGCTTAGGCCGCACCGCCAGCGCCAGCGCAAGGTCATGGAGCATGGTGAGGGACATGTTAATGGATTCGGAGAAGAGGGAGCTGCTCGCGGAGCGGGCTGAGGGCCTCTTGATATGCCTGAAGCAGAGGTTCCCTGCCCTGACGCAGACAAGCCTCGACATGAGCAAAATTCAGTACAACAAGGATGTGGGCAAGTCGATCCTGGAGAGCTACTCGAGGGTTCTGGAGAGCCTGGCGTCGAACATCGTGGCGCGCATCGACGACCTTCTCAACATCGACGAGCTGAACAGGCACGTGGAGCAGCTGTCGTCGGGTGAAGCTGACCTGAAGATGGCCTGCGGCAGGGCCGTGGTGCCACCCTACCAGCAGGTGCCTGCCCCGGGCACGCCGTTTGTGACGTCCTACGCCACGCCTAGCTTCTCCCCGGGGCGGCTGTCGAGCCCGAGGACCTCGGTCGGTGCCGGCAGACGGTCTCAGGGCAACAGGGCCGCCGCCGCCGCCGCGAAGAAGGCCTTGACGGACCATCTCGGCCCGTCGGAGGTCAGGGGGATGATCATCGTGAACCGGAGCACGATGGTCGATGTCTCGACGACCACGGATCTGTGA

>RopGEF5B TraesCS3B02G396500.1 cds:protein_coding

ATGGGGAGCGGGGAGGAGGAGAGGGGCGGCGTGAGCGAGGCCGCCTTCACGGACTCGGCAGACGGGAGCAGCTCCAGCTCCGACGCCGCCTCCACCGACGACTGGCCCGCCCTCGCGCTCGCGCCCAAGAAGACGCCGCCCTGCAGCGGCGTCCCCGACGCCGAGTTGAACGGCAAGCAGAAGCGCAGAGCTGGGCCAGAGATGGAGATGATGAAGGAGAGGTTCGCGAAGCTGCTGCTGGGCGAGGACATGTCCGGGAGCGGCAAGGGCGTCTGCACCGCGCTCGCCATCGCCAACGCCATCACCAACCTCTGCGCTACCATCTTCGGGCAGCTGTGGAGGCTGGAGCCGCTCCCACCGGAGAAGAAGGCCATGTGGCGGCGGGAGATGGACTGGCTGCTCTGCATCAGCGACCACATCGTCGAGCTCGTCCCCACCTGGCAGTCGTTCCCCGACGGAACCAGGCTCGAGATCATGACAAGCAGGCCACGATCAGATTTGTACATCAATCTGCCCGCACTTCGGAAGCTAGACCATATGCTCCTCGAAATCCTGGACAGCTTCAGGGACACTGAATTTTGGTACGTCGACCAAGGGATTTGCGCGGCGGACTGCGACGGCTCTGCCTCGTTCCGGGCGGCCTTCCACCACCGGGACGACAAATGGTGGCTGCCGGTGCCTCGAGTGCCACCCGGGGGCCTCCGTGACAAGACGAGGAAGCAATTGCAGCACAAACGCGACTGTGCGAACCAGATCCTCAAGGCTGCTATGGCCATCAACAGCAATGCCTTGGCTGAGATGGATGTCCCTGTATCATACCTCGACTCTCTGCCAAAGAACGGGAGGGCGACTTTGGGCGACGTGATATACCGCTACATAACGTCGGATCACTTCTCCCCCGAGTGCCTTCTCGACAGCCTAGACCTGTCGACGGAGTACCAAGCCCTGGAGATTGCCAGCCGTGTCGAGGCGTCGGTCCACGTGTGGCGCCGCAGGGTTCCTGCGAAACCGGTGAACGGCTTAGGCCGTACCGCCAGCGCCAGCGCAAGGTCCTGGAGCATGGTGAGAGACATGCTGATGGATTCGGAGAAGAGGGAGCTGCTCGCGGAGCGAGCAGAGGGCCTCTTGATATGCCTGAAGCAGAGGTTCCCTGCCCTGACGCAGACAAGCCTGGACATGAGCAAAATTCAGTACAACAAGGATGTGGGCAAGTCGATCTTGGAGAGCTACTCGAGGGTTCTGGAGAGCCTGGCCTCGAACATCGTGGCGCGCATCGACGACCTTCTCAACATCGACGAGCTGAACAGACATGTGGAGCAACTGTCAACGGGTGAAGCAGACCTGAAGATGGCCTGTGGCAGGGCCGTGGTGCCACCCTACCAGCAGGTGCCTGCCTCGGGCACACCGTTCGTGACGGCATACGCCACGCCGAGCTTCTCCCCGGGGCGCCTGTCGAGCCCGAGGACCTCGGTTGGTGCCGGTAGGCGGTCTCAGGGCAACAGGGCCGCCGCCGCGGCCAAGAAGGCCTTGACGGACCATCTCGGCCCGTCGGAGGTCAGGGGGATGATCATCGTGAACCGAAGCACCATGATCGATGTCTCGACGACTACTGATCTGTAA

>RopGEF5D TraesCS3D02G357800.2 cds:protein_coding TSA GFFI01016247.1

ATGGGGAGCGGGGAGGAGGAGAGGGGCGGCGCGAGCGAGGCCGCCTTCACGGACTCGGCCGACGGGAGCAGCTCCAGCTCCGACGCCGCCTCCACCGACGACTGGCCCGCCCTCGCGCTGGCAGCACCCAAGAAGACGCCGGCCTGCGGCGGCGCCCCCGACGCCGAGATGAGCGGCAAGCAGAAGCGCAGGGCTGGGCCAGAGATGGAGCTGATGAAGGAGAGGTTCGCGAAGCTGCTGCTGGGCGAGGACATGTCCGGGAGCGGCAAGGGCGTCTGCACCGCGCTCGCCATCGCCAACGCCATCACTAACCTCTGCGCTACCATCTTCGGGCAGCTGTGGAGGCTGGAGCCGCTCCAGCCGGAGAAGAAGGCCATGTGGCGGCGGGAGATGGACTGGCTGCTCTGCATCAGCGACCACATCGTCGAGCTCGTCCCCACCTGGCAGTCGTTCCCCGACGGAACCAGGCTTGAGATCATGACAAGCAGGCCACGGTCAGATTTGTACATCAATCTGCCGGCGCTTCGGAAGCTAGACCACATGCTCCTCGAAATCCTGGACAGCTTCAGGGACACTGAATTTTGGTACGTCGACCAAGGGATATGCGCGGCGGACTGCGACGGCTCAGCCTCGTTCCGGGCGGCCTTCCACCGCCGCGACGACAAATGGTGGCTGCCGGTGCCCCGGGTGCCACCCGGGGGCCTCCGCGACAAGACGAGGAAGCAGTTGCAGCACAAGCGCGACTGTGCGAACCAGATCCTCAAGGCTGCAATGGCCATCAACAGCAACGCCTTGGCAGAGATGGATGTCCCCGAGTCGTACCTCGACTCCCTGCCAAAGAACGGGAGGGCGACTTTGGGCGACGTGATATACCGCTACATAACGTCGGATCACTTCTCCCCCGAGTGCCTTCTCGACAGCCTAGACCTGTCGACGGAGTACCAGGCCCTGGAGATTGCCAGCCGTGTCGAGGCATCGGTCCACGTGTGGCGCCGCAGGGTGCCCGCGAAACCGGTGAACGGCTTAGGCCGCACCGCCAGCGCAAGGTCGTGGAGCATGGTGAGAGACATGCTGATGGACTCGGAGAAGAGGGAGCTGCTCGCGGAGCGAGCAGAGGGCCTCTTGATATGCCTCAAGCAGAGGTTCCCTGCACTGACGCAGACAAGCCTGGACATGAGCAAAATTCAGTACAACAAGGATGTGGGCAAGTCGATCCTGGAGAGCTATTCGAGGGTTTTGGAGAGCCTGGCTTCGAACATCGTGGCGCGCATCGACGATCTTCTCAACATCGACGAGCTGAACAGGCACGTGGAGCAACTGTCGTCGGGTGAAGCCGACCTGAAGATGGCGTGCGGCAGGGCCGTGGTGCCGCCCTACCAGCAGGTGCCTGCCTTGGGCACGCCGTTCGTGACGGCATACGCCACGCCGAGCTTCTCCCCGGGGCGGCTGTCGAGCCCGAGGACCTCGGTCGGTGCCGGCAGACGGTCTCAGGGCAGCAGGGCTGCCGCCGCCGCGAAGAAGGCCTTGACGGACCATCTCGGCCCGTCGGAGGTCAGGGGGATGATCATCGTGAACCGGAGCACGATGATCGATGTCTCGACGACCACGGACCTGTGA

>RopGEF6A TraesCS3A02G270400.2 cds:protein_coding 1566 NT

ATGACGTTCAGTCCGTCCCTCTCGTCATCCTTCTCCTCCTCCTCCTCCCGGTTGCTGCGGTCGTCGTCGTCGTCATTGTCCTCGCAGTGCAGCACCAGCGGCAGGCGGAGCATGGACGAGGAAGCGGAGGCCGTCGTCCCGCCACTGCCGCCGATGCCGAAGCTGTCGAGGAGCCACGGGTCCAGGGCCGCGCGGGGACGGCACCTTGAACTCCCGCCAAAGAACGCCGCCCGGGACGTCGGGCCGCCTTCAGAAATGGATTTGATGAAAGAGAGATTCGCCAAGCTGCTGCTCGGGGAGGACATGTCCGGCACCGGGAAAGGTGTCTCCTCGGCTCTCGCTCTCTCCAATTCCATCACAAACCTTGCAGCCTCCGTGTTCGGGGAGCAGCGCCGCCTAGAGCCCATGTCGGCCGACCGAAAAGCGCGATGGAAGAAGGAGATCGGCTGGCTTCTGTCAGTCACCGATCACATCGTCGAATTCGTTCCGTTGCAACAGGTGTCCGAGGATGGCACCAGCATGGAGGTGATGGGCACCCAGCTACGCAGGGACATTCTCATGAACATCCCCGCCTTGCGAAAACTCGACGCGATGCTCCTCGGGTATCTTGACAACTTCAAGGACGAACAAGAGTACTGGTACGTGTCGAAAAACGCCAACGAGAGCGAGAAGGGTGATGCACCGAGAGACGGCGAGAAATGGTGGATCCCAACGGTGAGAGTCCCTCCCGAGGGTCTGTCCGACCAGTCGAGGAAGTGGCTCCAGCACCAGAAGGACATTGTCGGGCAAGTCCTCAAGGCAGCCATGGCCATCAATGCAAATGTCCTTGCACAGATGGAGATCCCAGAAGAATACATCGAGGCTCTACCCAAGAATGGGAGGGAAAGTCTCGGAGACTCCATATACAGAACCATAACCGATGATTATTTTGACCCCAACGGACTCATGGACTCCGTAGACCTATCGACGGAACACAAGATCGTCGATCTCAAGGACAGAATCGAGGCCTCCGTTGTCATCTGGCAGAGGAAACTCTGCAACAAGCTGTCATGGGGCCCCGGCATCAGCTTGGAGAAACGCGAGCAATTCGAGGAGCGCGCACAGACCGTCCTGCTCATCCTCAAGCACAAGTTCCCTGGATCTGGCCAGTCATCGCTTGAAATAAGCAAGATCCAATACAACAAGGATGTTGGGTTTGCCATCTTGGAGAGCTACTCCAGGGCTCTCGAGAGCTTGGCGTTCGCGGTTCTGTCACGGATCGAGGACGTCCTCTATGCTGACACCATCGCTCGGGATCCGAGGCGCTTGAAATCGAGGCGGCGGCCTAGTTTAGAGGACGACAGCACTGAGTCTCTCGCCGTCGATGCCACGGAGGCCACTTCGGCCAAGTCCAGCGATTCATTTTGCTGGCAAGAGCTCGAGGACAGGAGCCTGGATTCCGGCAGTGGCAAGTTGAAGAAGATCCCCCGTATCGGCAGGAGGAAATCTATGCACGTAGAGAAGGTCGAGATGAACGTGAATGTGTGTGGTGCTGGTGCTGGATCAAGAAGCTTTTCTCATAGGTGA

>RopGEF6B TraesCS3B02G304200.1 cds:protein_coding 1551 NT

ATGACGCCCAGCCCGTCCCTCTCGTCATCCTTTTCGTCCTCCTCCCGGTTGCTGCGGTCGTCGTCGTTGTCCTCGCAGTGCAGCACCAGCGGCAGGCGGAGCATGGACGAGGAGGCGGAGGCCGTCGTCGCGCCACTGCCGCCGATGCAGAAGCGAGTGCTGTCGAGGAGCCACGGGTCCAGGGCCGCGCCGGGTCGGCAACTCCCGCCGAAGAACGTCGTCCGGGACGCCGGACCGCCTTCAGAAATGGATTTGGTGAAAGAGAGATTCGCCAAGCTGTTGCTCGGGGAGGACATGTCCGGCACCGGGAAAGGTGTCTCCTCCGCCCTTGCTCTCTCCAATTCCATCACAAACCTTGCAGCCTCCGTGTTCGGGGAGCAGCGCCGCCTAGAGCCCATGTCGGCCGACCGAAAAGCGCGATGGAAGAAGGAGATCGGCTGGCTTCTGTCGGTCACCGATCACATCGTCGAATTCGTTCCATTGCAACAGGTGTCCGAGGATGGCACCAGCATGGAGGTGATGGGCACCCAGCTACGCAGGGACATTCTCATGAACATCCCCGCCTTGCGAAAACTTGACGCGATGCTCCTCGGGTATCTTGACAACTTCAAGGACGAACAAGAGTACTGGTACGTGTCAAAAAACGCCAACGAGAGCGAGAAGGGCGATGCACCGAGAGACGGCGAGAAATGGTGGATCCCAACGGTGAGAGTCCCTCCCGAGGGTCTGTCCGACCAATCGAGGAAGTGGCTCCAGCACCAGAAGGACCTTGTCGGGCAAGTGCTCAAGGCAGCCATGGCCATCAATGCAAATGTCCTTGCACAGATGGAGATTCCAGAAGAATACATCGAGGCTCTACCCAAGAATGGGAGGGAAAGTCTCGGAGACTCCATATACAGAACCATAACCGATGATTATTTTGACCCAAACGGACTCCTGGACTCCGTAGACCTATCGACGGAACACAAGATCGTCGATCTCAAGGACAGAATCGAGGCCTCCGTTGTCATCTGGCAGAGGAAACTCTGCAACAAGCTGTCATGGGGCCCCGGCGTCAGCTTGGAGAAGCGCGAGCAATTCGAGGAGCGCGCACAGACCGTCCTGCTCATCCTCAAGCACAAGTTCCCTGGATCTGCCCAGTCATCGCTTGACATAAGCAAGATCCAATACAACAAGGATGTTGGGTTTGCCATCTTGGAAAGCTACTCCAGGGCTCTCGAGAGCTTGGCGTTTGCGGTTCTGTCACGGATCGAGGACGTCCTCTATGCCGACAACGTCGCTCAGGATCCGAGGCGCTCGAAATCGAGGCGGCGGCCTAGATTAGAGGACGACATCACTGAGTCTCTCGTTGTCGATGCCACGGAGGCCACTTCGGCCAAGGCCAGCGATTCATTTTGCTGGCAAGAGCTCGAGGACAGGAGCCTGGATTCCCGCGGTGGCAAGCTGAAGAAGATCCCCCGTATCAGCAGGAGGAAATCTATGCACGTAGACAAGGTCGAGATGAACGTGTGCGGTGTTGGTGCTGGATCAAGAAGCTTTTCTCATAGGTGA

>RopGEF6D TraesCS3D02G270200.1 cds:protein_coding

ATGACGTCCAGTCCGTCCCTGATCTCGTCATCCTTCTCGTCCTCCTCCCGGTTGCTGCGGTCGTCGTCGTCGTCGTCCTCGCAGTGCAGCACCAGCGGCAGGCGGAGCATGGACGAGGAGGCGGAGGCCGTCGTCGCGCCACTGCCGCCGATGCAGAAGCGAGTGCTGTCGAGGAGCCACGGGTCCAGGGCCGCGCCGGGTCGACAACTCCCGCCAAAGAACGTCGTCCGGGACGCCGGACCGCCTTCAGAAATGGATTTGATGAAAGAGAGATTCGCCAAGCTGTTGCTCGGGGAGGACATGTCCGGCACGGGGAAAGGTGTCTCCTCGGCTCTCGCTCTCTCCAATTCCATCACAAACCTTGCAGCCTCCGTGTTCGGGGAGCAGCGCCGCCTGGAGCCCATGTCGGCCGACCGAAAAGCGCGATGGAAGAAGGAGATCGGCTGGCTTCTGTCAGTCACCGATCACATCGTCGAATTCGTTCCGTTGCAACAGGTGTCCGAGGACGGCACCAGCATGGAGGTGATGGGCACCCAGCTACGCAGGGACATTCTCATGAACATCCCCGCCTTGCGAAAACTCGACGCGATGCTCCTCGGGTATCTTGACAACTTCAAGGACGAACAAGAGTACTGGTACGTGTCGAAAAACGCCAACGAGAGCGAGAAGGGCGATGCACCGAGAGATGGCGAGAAATGGTGGATCCCGACGGTGAGAGTCCCTCCCGAGGGTCTGTCCGACCAGTCGAGGAGGTGGCTCCAGCACCAGCAGGACCTTGTCGGGCAAGTGCTCAAGGCAGCCATGGCCATCAACGCAGATGTCCTTGCACAGATGGAGATCCCAGAAGAATACATCGAGGCTCTACCCAAGAATGGGAGGGAAAGTCTCGGAGACTCCATATACAGAACCATAACCGATGATTATTTTGACCCCAACGGACTCCTGGACTCCGTAGACCTATCGACAGGACACAAGATCGTCGATCTCAAGGACAGAATCGAGGCCTCCGTTGTCATCTGGCAGAGGAAACTCTGCAACAAGCTGTCATGGGGCCCCGGCGTCAGCTTGGAGAAACGCGAGCAATTCGAGGAGCGCGCACAGACCGTCCTGCTCATCCTCAAGCACAAGTTCCCTGGATCTGCCCAGTCATCGCTTGACATAAGCAAGATCCAATACAACAAGGATGTTGGGTTTGCCATCTTGGAGAGCTACTCCAGGGCTCTCGAGAGCTTGGCGTTCGCGGTTCTGTCACGGATCGAGGACGTCCTCTATGCCGACACCGTCGCTCGGGATCCGAGGCGCGCGAAATCGAGGCGGCGGCCTAGTTTAGAGGACGACAGCACTGAGTCTCTCGTCGTCGATGCCACGGAGGCCACTTCGGCCAAGTCCAGCGATTCATTTTGCTGGCAAGAGCTCGAGGACAGGAGCTTGGATTCCGGCGGTGGCAAGCTGAGGAAAATTCCCCGTATCGGCAGGAGGAAATCTATGCACGTAGACAAGGTCGAGGTGAACGTGTGCGGTGTTGGTGCTGGATCAAGAAGCTTTTCCCATAGGTGA

>RopGEF7A TraesLAC5A03G02666430.1 cultivar Lancer cds:protein_coding

ATGGCGAGCGCGTCGGAGGACGAGGCGGGCTCGGAGCGCTGCTGCGGCAGCTACAGCCCCAGCGCCGACGTCAGCGGCTCCGAGACCTCCAGCGACTGCTCCGCCCCGACCCGCCGCTTCCCCTTCTCCTCCTCCTCCCGCGGCCTCGCCTCCTCCTCCTCCTCGCAGCTCCCCACCCCCTCCGCCGCCTTCCACCCCTCCACCCCCGCCTCCGACCTCTCCGAGATCGACATGATGAAGGAGCGCTTCGCCAAGCTGCTGCTGGGCGAGGACATGTCCGGCAGCGGCAAGGGCGTCTGCACCGCGCTCGCCGTCTCCAACGCCATCACCAACCTCTCCGCCACCGTGTTCGGCGAGCTGTGGCGGCTGGAGCCGCTGGCGCCGGCGAGGAAGGCCATGTGGACGCGCGAGATGGACTGGCTGCTCTCCGTCGCCGACTCCATCGTCGAGCTCATCCCCTCGCTCCAGGAGCTCCCCGACGGCGGCGGCCAGTTCGAGGTCATGGTGCCGCGCCCCCGCAGCGACCTCTACATGAACCTCCCCGCGCTCAGGAAGCTCGACGCCATGCTCCTCGCCATGATCGACGAGTTCAAGGAGACGGACTTCTGGTACGTCGACAGGGGCATCGTCGTCGACGACGGCGGCGGGGGGCCCTGCCCGTCCTCCTCGTCTTCCTCCTGCGGGCGCCCGTCGTCGGTGCGGCAGGAGGAGAAGTGGTGGCTGCCCTGCCCGCGGGTGCCGCCCAAGGGGCTGCCCGAGGAGGCCCGGAGGAAGCTGCAGCAGAGCAGGGACTGCGCCAATCAGATTCTGAAGGCGGCCATGGCGATCAACAGCGACGTGCTTGCTGAGATGGAGATCCCGGAGGCGTACCTGGAGTCCTTGCCAAAGAGTGGCCGATCTTGCTTGGGTGAGATAATTTACCGGTACATAACGGCTGAACAATTCTCACCTGAATGCCTCCTGGACTGCTTGGACCTGTCATCGGAGCACCATACACTTGAAGTAGCAAACAGAATAGAGGCTGCCATCCATGTCTGGAGACTAAAGGGCCAAAAGAAAACGGCGCCTCAGGCAAAGTCAAAGAAATCTTGGGGTGGAAAAGTGAAGGGTCTTGTTGGAGATACGAAGAGCCAAGTGCTGTCCCAGAGAGCCGACGGTCTGCTACAGAGCTTAAGATTGCGACACCCTGGCTTGCCACAGACTTCCCTTGACATGAACAAGATCCAGTATAACAAGGATGTCGGCCAGTCCATACTTGAAAGTTACTCGAGGGTTCTGGAGAGCTTGGCGTTCAACACAATTGCGAGGATTGACGACGTGATCTACGTGGACGACGCCACGAAGAAGTCTGCCGCGGCGGAGACCGTTTCGATCTTCAACCGCGGCACGGGCGCACCAGTCCAGAAGAAGATCTCCCCAAGCCCATTCTCTATCCAGCACACGCCATACGCCTCCCCCTTCGCCACACCCACCTTCTGCTCCTCCACCCCAGTCAATGGCAACAGCCCCGGAAGAGCACCGCAGCCTCCACCGAGCAAAAAGAACCCGCCAGCGAAACCCGAGATCAAAGTCGAGAAGCTCTTCTCCGGTGATGTAGAGAAGGTGTGGACCTATGCCGGAAACCTGAGCGCGCGGAAAGAAGCCGGAGACGCTCCTGAAAGGGACTGA

>RopGEF7B TraesARI7B03G04263410.1 cds:protein_coding cultivar Arinalrfor

ATGGCGAGCGCGTCGGAGGACGAGGCCGGCTCGGAGCGCTGCTGCGGCAGCTACAGCCCCAGCGCCGACGTCAGCGGCTCCGAGACCTCCAGCGACTGCTCCGCCCCGACCCGCCGCTTCCCCTTCTCCTCCTCCTCCGCCTCCGCCTCCGCCTCCCGCGGCCTCGCCTCCTCCTCCTCCTCCCAGCTCCCCACCCCCTCCGCCGCCTTCCGCCCCTCCACCCCCGCCTCCGACCTCTCCGAGGTCGACATGATGAAGGAGCGCTTCGCCAAGCTGCTGCTCGGCGAGGACATGTCCGGCAGCGGCAAGGGCGTCTGCACCGCGCTCGCCGTCTCCAACGCCATCACCAACCTCTCCGCCACCGTGTTCGGCGAGCTGTGGCGGCTGGAGCCGCTGGCGCCGGCGAGGAAGGCCATGTGGACGCGGGAGATGGACTGGCTGCTCTCCGTCGCCGACTCCATCGTCGAGCTCATCCCCTCGGTCCAGGAGCTCCCCGACGGCGGCGGCCAGTTCGAGGTCATGGTGCCGCGCCCCCGCAGCGACCTCTACATGAACCTCCCCGCGCTCAGGAAGCTCGACGCCATGCTCCTCGCCATGATCGACGAGTTCAAGGAGACCGACTTCTGGTACGTCGACAGGGGCATCGTCGTCGACGACGGCGGCGGGGGCCCCTGCCCGTCCTCCTCGTCTTCCTCCTGCGGCCGGCCCTCGTCGGTGCGGCAGGAGGACAAGTGGTGGCTGCCCTGCCCGCGGGTGCCGCCCAAGGGCCTGCCCGAGGAGGCCAGGAGGAAGCTGCAGCAGAGCAGGGACTGCGCCAACCAGATACTCAAGGCGGCCATGGCGATCAACAGCGACGTGCTTGCTGAGATGGAGATCCCGGAGGCCTACCTGGAGTCGTTACCAAAGAGTGGCCGATCTTGCTTGGGTGAGATAATTTACCGGTACATCACGGCTGAACAATTCTCACCTGAATGCCTCCTGGACTGCTTGGACCTGTCATCGGAGCACCATACACTTGAAGTAGCAAACAGAATAGAGGCTGCCATCCATGTCTGGAGACTAAAGAGCCAAAAGAAAACGGCGCCTCAGGCAAAGTCAAAGAAATCTTGGGGTGGAAAAGTGAAGGGTCTTGTTGGAGATACAAAGAGCCAAGTGCTGTCCCAAAGAGCCGACGGTCTGCTGCAGAGCTTAAGATTGCGACACCCTGGTTTGCCACAGACTTCCCTTGACATGAACAAGATCCAGTATAACAAGGATGTCGGTCAGTCCATACTTGAAAGTTACTCGAGGGTTCTGGAGAGCTTGGCGTTCAACACAATTGCGAGGATCGACGACGTGATCTACGTGGACGACGCCACGAAGAAGTCTGCCGCGGCGGAGACCGTTTCGATCTTCAACCGCGGCACGGGCGCACCAGTCCAGAAGAAGATCTCCCCGAGCCCATTCTCGATCCAGCACACGCCGTACGCCTCCCCCTTCTCCACACCCACCTTCTGCTCCTCCACCCCAGTCAATGGCAACAGCCCCGGAAGAGCACCGCAGCCTCCGCCGAGCAAAAAGAACCCGCCAGCGAAACCCGAGATCAAAGTCGAGAAGCTCTTCTCCGGCGATGTAGAGAAGGTGTGGACCTATGCCGGAAACCTGAGCGCGCGGAAAGAAGCCGGCGACGCGCCTGAAAGGGACTGA

>RopGEF7D TraesCS5D03G0780900*-corrected manually cds:protein_coding RefSeq2.1 reannotated

ATGGCGAGCGCGTCGGAGGACGAGGCGGGGTCGGAGCGCTGCTGCGGCAGCTACAGCCCCAGCGCCGACGTCAGCGGCTCCGAGACCTCCAGCGACTGCTCCGCCCCGACCCGCCGCTTCCCCTTCTCCTCCTCCGACGCCTCCGCCTCCCGCGGCCTCGCATCCTCTTCGTCGTCGCAGCTCCCCACCCCCTCCGCCGCCTTCCGCCCCTCCACCCCCGCCTCCGACCTCTCCGAGATCGACATGATGAAGGAGCGCTTCGCCAAGCTGCTGCTGGGCGAGGACATGTCCGGCAGCGGCAAGGGCGTCTGCACCGCGCTCGCCGTCTCCAACGCCATCACCAACCTCTCCGCCACCGTGTTCGGCGAGCTGTGGCGGCTGGAGCCGCTGGCGCCGGCCAGGAAGGCCATGTGGACGCGGGAGATGGACTGGCTGCTCTCCGTCGCCGACTCCATCGTCGAGCTCATCCCCTCGCTCCAGGAGCTCCCCGACGGCGGCGGCCAGTTCGAGGTCATGGTGCCGCGCCCCCGCAGCGACCTCTACATGAACCTCCCCGCGCTCAGGAAGCTCGACGCCATGCTCCTCGCCATGATCGACGAGTTCAAGGAGACCGACTTCTGGTACGTCGACAGGGGCATCGTCGTCGACGACGGCGGCGGGGGGCCCTGCCCGTCCTCCTCGTCTTCCTCCTGCGGGCGGCCGTCGTCGGTGCGGCAGGAGGACAAGTGGTGGCTGCCGTGCCCGCGGGTGCCGCCCAAGGGGCTGCCCGAGGAGGCCCGGAGGAAGCTGCAGCAGAGCAGGGACTGCGCCAACCAGATTCTGAAGGCCGCCATGGCCATCAACAGCGACGTGCTTGCTGAGATGGAGATCCCGGAGGCGTACCTGGAGTCCTTGCCAAAGAGTGGTCGATCTTGCTTGGGTGAGATAATTTACCGGTACATAACGGCTGAACAATTCTCACCTGAATGCCTCCTGGACTGCTTGGACCTGTCATCGGAGCACCATACACTTGAAGTAGCAAACAGAATAGAGGCCGCCATCCATGTCTGGAGACTAAAGGGCCAAAAGAAAACGGCGCCTCAGGCAAAGTCGAAGAAATCTTGGGGTGGAAAAGTGAAGGGTCTTGTTGGAGATACAAAGAGCCAAGTGCTGTCCCAAAGAGCCGACGGTCTGCTACAGAGCTTAAGATTGCGACACCCTGGTTTGCCACAGACTTCCCTTGACATGAACAAGATCCAGTACAACAAGGATGTCGGCCAGTCCATACTTGAAAGTTACTCGAGGGTCCTGGAGAGCTTGGCGTTCAACACAATTGCGAGGATCGACGACGTGATTTACGTGGACGACGCAACGAAGAAGTCTGCCGCGGCGGAGACCGTTTCGATCTTCAACCGCGGCACGGGGGCACCAGTCCAGAAGAAGATCTCCCCGAGCCCATTCTCGATCCAGCACACGCCGTACGCCTCCCCCTTCGCCACACCCACCTTCTGCTCCTCCACCCCAGTCAATGGCAACAGCCCCGGACGAGCACCACTGCCACCGCCGAGCAAAAAGAACCCGCCAGCGAAACAACCCGAGATCAAAGTGGAGAAGCTCTTCTCCGGCGATGTAGAGAAGGTGTGGACCTATGCCGGAAACCTGAGCGCGCGGAAAGAAGCCGGAGACGCTCCTGAAAGGGACTGA

>RopGEF8A TraesCS3A02G305500.2 cds:protein_coding 1395 nt

ATGGCGGCCAACGGCGGGTCGCTGGAGCGGCGGGGCTCCATGCGGCGGTCGGGGAGCAAGGTGAAGGAGGAGCCAGCGGCGGCCGACCATGCCGCCGAGGAGCACGCCTCGGGACCTTCCGACATTGAAGTGATCAAGGAGAAGTTCGGCAAGCTGCTGCTCGGGGAGGACATGTCGGGGTCCGGCAAAGGCGTGCCGTCCGCGCTGGCCCTCTCCAACGCCGTCACTAATCTTGCAGCTGCTGTGTTCGGCGAGCAACGCAAGTTGGAGCCCATGGCGCCCGACAGAAAGGCGAGGTGGAAGAAAGAAGTGGGCTGGCTCCTGTCCGTGGCGGATCAGATCGTGGAGTTCGTCGCCAAGAAGCAAGTCCTGGACAACGGCGTCGAAATGGAGGTGATGGGCACGCAGCAGCGAAGGGATCTGCAGTCCAACATACCGGCGTTGCGCAAGATCGACGCCATGCTTCTCGATTACCTGGACGGCTTCAAGGACCGCACCGACTTTTGGTACGTAAAGCGCGACTCGTGCTCGGACGCCGAGAAAGAGGAGTCTACGGAGAAGTGGTGGATACCCATCGTGAAGGTCCCTCCCAACGGGCTGGCCCCGGCGTCCAGAGGCTGGATCCAGCACCAGAAGGAGCTGGTGAACCAGGTGCTCAAGGCGGCCATGGCCATCAACGCCAACTGCCTCATGGAGATGGCCATCCCAGAGTCCTACCTAGAGTCGCTGCCCAAGAACGGGCGGGCGAGCCTCGGGGACGCGCTGTACCGGATCATCACGGACGTGGAGTTCGACCCGGACGACTTCCTGTCGACGGTGGACCTGACGTCGGAGCACAAGATCCTGGACCTCAAGGACCGCATCGAGGCGTCGGTCATCATCTGGAACAGGAAGGTGCACAACAAGGACGGCAAGTCCTCGTGGGGCTCCGCCGTCAGCCAGGAGAAGCGGGAACAGTTCGAGGAGCGGGCGCAGACGCTGCTGCTCATCATCAAGCACAGGTACCCCGGCATCCCCCAGTCCAGCCTCGACATCGCAAAGATACAAGAAAACAGGGACGTGGGATTTGCTCTCCTGGAGAGCTACTCCAGGGTCCTCGAGAGCCTGGCCTTCAACGTCATGTCCAGGATAGAGGACGTGATCGTCGCCGACAACGTGGCCAGGGAGAAGGCCAAGAAGGACGCGCCGGCCGGCTCGAGCTCGGAGCCCGCCCCCCAGCAAGTCCCCGACGGGCCGGACAGCATGACGCTGCTCGACTTCATGGGCGGGAACGGCGACTCGGAGGGGAGGCCCGACGACCAGTCCCCGTCGGCGGTGGACCCGGCGCAGGACGACGGGAGGCTCATGAAGCTGCCCAACATCATGACCAACCTTTTTATGAAAACGACACAGTGA

>RopGEF8B TraesCS3B02G331000.1 cds:protein_coding 1398 nt

ATGGCGGCCAACGGCGGGTCGCTGGAGCGGCGGGGCTCCATGCGGCGGTCGGGGAGCAAGGCGAAGGAGGAGCCGGCGGCCGACCACCGCGCCGAGGACCATGGCACAGGACCTTCCGACATTGAAGTGATCAAGGAGAAGTTCGGCAAGCTGCTGCTCGGGGAGGACATGTCGGGGTCCGGCAAAGGCGTGCCGTCCGCGCTGGCCCTCTCCAACGCCATCACTAATCTTGCAGCTGCTGTGTTCGGCGAACAACGCAAGTTGGAGCCCATGGCCCCCGACAGAAAGGCGAGGTGGAAGAAAGAAGTGGGCTGGCTCCTGTCCGTGGCGGATCAGATCGTGGAGTTCGTCGCCAAGAAACAAGTCCTGGACAACGGCGTCGAAATGGAGGTAATGGGCACGCAGCAGCGAAGGGATCTGCAGTCCAACATACCGGCATTGCGCAAGATCGACGCCATGCTTCTCGATTACCTGGACGCCTTCAAGGACCGCACCGACTTTTGGTACGTAAAGCGCGACTCGTGCTCGGACGCCGAGAAGGAGGAGTCCAACACATCGGAAGAGAAGTGGTGGATACCCATCGTGAAGGTCCCTCCCAACGGGCTGCCCCCGGCGTCCAGAGCCTGGATCCAGCACCAGAAGGAGCTGGTGAACCAGGTGCTCAAGGCGGCCATGGCCATCAACGCCAACTGCCTCATGGAGATGGCCATCCCAGAGTCCTACCTAGAGTCGCTGCCCAAGAACGGGCGGGCGAGCCTCGGGGACGCGCTGTACCGGATCATCACGGACGTGGAGTTCGACCCGGACGACTTCCTGTCGACGGTGGACCTGACGTCGGAGCACAAGATCCTGGACCTCAAGGACCGCATCGAGGCGTCGGTCATCATCTGGAACAGGAAGGTGCACAACAAGGACGGCAAGTCCGCCTGGGGCTCCGCCGTCAGCCAGGAGAAGCGGGAGCAGTTCGAGGAGCGGGCGCAGACGCTGCTGCTCATCATCAAGCACAGGTTCCCCGGCATCCCCCAGTCCACCCTCGACATCGCAAAGATACAAGAAAACAGGGACGTGGGATTTGCTCTCCTGGAGAGCTACTCCAGGATCCTCGAGAGCCTGGCCTTCAACGTCATGTCCAGGATAGAGGACGTGATCGTCGCCGACAACGTGGCCAGGGAGAAGGCCAAGAAGGACGCGCCGCCCGGCTCGATCTCGGAGGCGCCCCCCCAGGTCCCCGATGGTGCAGACAGCATGACGCTGCTCGACTTCATGGGCTGGAACGGCGACTCGGAGGGGAGGTCCGACGACCAGTCCCCGTCGGCGGTGGACCCGGCGCAGGACGACGGGAGGCTCATGAAGCTGCCCAACATCATGACCAACCTTTTTATGAAAACGTCACAGTGA

>RopGEF8D TraesCS3D02G296400.1 cds:protein_coding 1389 nt

ATGGCGGCCAACGGCGGGTCGCTGGAGCGGCGGGGCTCCATGCGGCGGTCGGGGAGCAAGGCGAAGGAGGAGCCGGCGGCCGACCATGGCGCCGAGGAGCACGCCTCGGGACCTTCCGACATTGAAGTGATCAAGGAGAAGTTCGGCAAGCTGCTGCTCGGGGAGGACATGTCGGGGTCCGGCAAAGGCGTGCCGTCCGCGCTAGCCCTGTCCAACGCCGTCACTAATCTTGCAGCTGCTGTGTTCGGCGAGCAACGCAAGTTGGAGCCCATGGCCCCCGACAGAAAGGCGAGGTGGAAGAAAGAAGTGGGCTGGCTCCTGTCCGTGGCAGATCAGATCGTGGAGTTCGTCGCCAAGAAACAAGTCCTGGACAACGGCGTCGAAATGGAGGTGATGGGCACGCAGCAGCGAAGGGATCTGCAGTCCAACATACCGGCGTTGCGCAAGATCGACGCCATGCTTCTCGATTACCTGGACGCCTTCAAGGACCGCACCGACTTTTGGTACGTAAAGCGCGACTCGTGCTCGGACGCCGAGAAAGAGGAGTCTACAGAGAAGTGGTGGATACCCATCGTGAAGGTCCCTCCCAACGGGCTGGCCCCGGCGTCCAGAGCCTGGATCCAGCACCAGAAGGAGCTGGTGAACCAGGTGCTCAAGGCGGCCATGGCCATCAACGCCAACTGCCTCATGGAGATGGCCATCCCAGAGTCCTACCTAGAGTCGCTGCCCAAGAACGGGCGGGCGAGCCTCGGGGACGCGCTGTACCGGATCATCACGGACGTGGAGTTCGACCCGGACGACTTCCTGTCGACGGTGGACCTGACGTCGGAGCACAAGATCCTGGACCTCAAGGACCGCATCGAGGCGTCGGTCATCATCTGGAACAGGAAGGTGCACAACAAGGACGGCAAGTCCTCGTGGGGCTCCGCCGTCAGCCAGGAGAAGCGTGAGCAGTTCGAGGAGCGGGCGCAGACGCTGCTGCTCATCATCAAGCACAGGTTCCCCGGCATCCCCCAGTCCACCCTCGACATCGCAAAGATACAAGAAAACAGGGACGTGGGATTTGCTCTCCTGGAGAGCTACTCCAGGGTCCTCGAGAGCCTCGCCTTCAACGTCATGTCCAGGATAGAGGACGTGATCGTCGCCGACAACGTGGCCAGGGAGAAGGCCAAGAAGGACGCGCCGGCCGGCTCGAGCTTGGAGGCGCCCCCCCAGGTCCCCGACGGGGCAGACAGCATGACGCTGCTCGACTTCATGGGCTGGAACGGCGACTCGGAGGGGAGGCCCGACGACCAGTCCCCGTCGGCGGTGGACCCGGCGCAGGACGACGGGAGGCTCATGAAGCTGCCCAACATCATGACCAACCTTTTTATGAAAACGACACAGTGA

>RopGEF9A Triticum-TraesCS2A02G408100.1 cds:protein_coding

ATGGACACGCCGACGTCGTCGACGTGGGAGGAGGGCTCGCAGTCCGACTACGCCGACCTCGACGACGATGACATGCCCCTCGACCATCAGCGCGGCGGCGTGCTGCGGGCGCTGAACCTCCGCCGCGACGACGACGCCGCCTCCGACGTGTCGTCCGAGTGCAGCGGGGAGCCCGGGAGCCCGTACGGGTCGCCGTACCCGCGCTGGCCGGTCTGCAAGCTGGCGGCGCGGATGCCGCCGCCGGCGCCGCTGCTGCAGAGGCTCGGCACGGAGGCGCGCCGCGGCGGCGCGCGTGACCGCAAGGCCGGTTGCACCGAGTTGCAGCTGATGAAGGAAAGGTTCTCGAAGCTCCTGCTCGGGGAGGACATGTCCGGCGGCGGCAAGGGTGTCTCCACCGCCGCCGCCATCTCCAACGCCATCACCAACCTCTACGCGACCGTTTTCGGGAGCTGCCACAGGCTGGAGCCGCTGCCGGTGGAGAAGAAGTCGATGTGGCGGCGGGAGATGGACTGCCTGCTCTCCGTCTGCGACTACATCGTCGAGTTCTTCCCGTCCAAGGACATCCTGCCCGACGGCACGACCCGAGAGGTGATGGCGACCAGGCCGAGATCCGACATCTACGTCAACCTCCCGGCGCTCGAGAAGCTCGACGACATGCTGCTCGAGATCCTGGACGGCTTCCAGAAGACGGAATTCTGGTACCTCAACGACAAGGCGCACAAGGACAGCTGCGACGACTCGGCGCCCTGCCGTCCGGCGAGCCACCGCGGCGAGGAGCGGTGGTGGCTGCCGGTGCCGTGCGTCACCAAGTCCGGGCTCACGGAGCCGGCCCGGCGGGACCTGCGGCAGAAGCACGACTGCGCGAGCCAGATCCACAAGGCGGCCATGGCCATCAACAACGGCATCCTCGCCGAGATCAAGATCCCAGAATCGTACACGCAGACGCTTCCCAAGTGCGGGCGGGCGAGCGTGGGCGACGCCATCTACCGGGGCATGTCGTTCCCGGGCAAATTCTCGCCGGAGTACCTGCTGGACTGCCTGGAGCTGTCGTCGGAGCACGAGGCCCTGGAGGCGGCGGACCGCGTGGAGGCGGCGATGCACGTGTGGCGGCGCAAGGCGGGGCACGGCCACGCTCGGTCGCCGTGGGGCGCCGTCAAGGACCTCATGGAGTCGGACAAGAACGTGATGCTGGCGAGCCGGGCCGAGGACGCCCTGCTCTGCCTCAAGCACCGCTTCCCCGGCCTCTCCCAGACCACGCTCGACGCCAGCAAGATACAGCACAACAAGGACGTCGGGCAGGCCGTGCTGGAGAGCTACTCCAGGGTGCTGGAGAGCCTGGCGTACACCATAGTGACATGTATAGACGACGTTCTTTTCGCCGACGAGTCGGCGAGGAAGATCGGATGA

>RopGEF9B Triticum-TraesCS2B02G426300.1 cds:protein_coding

ATGGACACGCCGACGTCGTCGACGTGGGAGGAGGGCTCGCAGTCCGACTTCGACGACGATGACATGCCGCAGCGGGGCAGCGTGCTGCGTGCGCTGAACCTCCGCCGCGACGACGACGTGGACGACGGCGCCGCCTCCGACGTGTCATCCGAGTGCAGCGGGGAGCCCGGGAGCCCGTACGGGTCGCCGTACCCGCGCTGGCCGGTCTGCAAGCTGGCGGCGCGGATGCCGCCGCCGGCGCCGCTGCTGCAGAGGCTCGGCACGGAGCCGCGCCGCGGCGGCGCGCATGACCGCAAGGCCGGTTGCACCGAGTTGCAGCTGATGAAGGAGAGGTTCTCCAAGCTCCTTCTCGGGGAGGACATGTCCGGCGGCGGCAAGGGCGTCTCCACCGCCGCGGCCATCTCCAATGCCATCACCAACCTCTACGCCACCGTTTTCGGGAGCTGCCACCGGCTGGAGCCACTGCCGGTGGAGAAGAAGTCGATGTGGCGGCGGGAGATGGACTGCCTGCTCTCCGTCTGCGACTACATCGTCGAGTTCTTCCCGTCCAAGGACATCCTTCCCGACGGCACGACCCGAGAGGTGATGGCGACGAGGCCGAGATCCGACATCTACGTCAACCTCCCGGCCCTCGAGAAGCTCGACGACATGCTGCTCGAGATCCTGGACGGCTTCCAGAAGACGGAATTCTGGTACCTCAACGACAAGGCGCACAAGGACAGCTGCGACGACTCGGCGCCGTGCCGTCCGGCGAGCCACCGCGGCGAGGAGCGGTGGTGGCTGCCGGTGCCGTGCGTCACCAAGTCCGGGCTGACGGAGTCCGCCCGGCGGGACCTGCGGCAGAAGCACGACTGCGCGAGCCAGATCCACAAGGCGGCAATGGCCATCAACAACGGCATCCTCGCCGAGATCAAGATCCCAGAATCGTACACGCAGACGCTTCCCAAGTGCGGGCGGGCGAGCGTGGGCGACGCCATCTACCGGGGCATGTCGTTCCCGGGCAAGTTCTCGCCGGAGTACCTGCTGGACTGCCTGGAGATATCGTCGGAGCACGAGGCGCTGGAGGCGGCGGACCGCGTGGAGGCGGCGATGCACGTGTGGCGGCGCAAGGCGGGCCACGGTCACGCGAGGTCGCCGTGGGGCGCCGTCAAGGACCTCATGGAGTCGGACAAGAACGTGATGCTGGCGAGCCGGGCCGAGGACGCCCTGCTCTGCCTCAAGCACCGCTTCCCCGGCCTCTCCCAGACCACGCTCGACGCCAGCAAGATACAGCACAACAAGGACGTCGGGCAGGCCGTCCTGGAGAGCTACTCCAGGGTGCTGGAGAGCCTGGCGTACACCATAGTGACATGTATAGACGACGTTCTTTTCGCCGACGAGTCGGCGAGGAAGATCTGA

>RopGEF9D Triticum-TraesCS2D02G405400.1 cds:protein_coding

ATGGACACGCCGACGTCGTCGACGTGGGAGGAGGGCTCGCAGTCCGACTACGCCGACTTCGACGACGATGACGTGCCCCTCGACCATCAGCGGGCCGGCGTGCTGCGAGCGCTAAACCTCCGCCGCGACGACGGGGACGACGGCGCCGCCTCCGACGTGTCGTCCGAGTGCAGCGGGGAGCCCGGGAGCCCGTACGGGTCGCCGTACCCGCGCTGGCCGGTCTGCAAGCTGGCGGCGCGGATGCCGCCGCCGGCGCCGCTGCTGCAGAGGCTCGGCACGGAGCCGCGGCGCGGCGGCGCGCGTGACCGCAAGGCCGGTTGCACCGAGTTGCAGCTGATGAAGGAGAGGTTCTCCAAGCTCCTGCTCGGGGAGGACATGTCCGGCGGCGGCAAGGGCGTCTCCACCGCCGCCGCCATCTCCAACGCCATCACCAACCTCTACGCGACCGTTTTTGGGAGCTGCCACCGGCTGGAGCCCCTGCCGGTGGAGAAGAAGTCCATGTGGCGGCGGGAGATGGACTGCCTGCTCTCCGTCTGCGACTACATCGTCGAGTTCTTCCCGTCCAAGGACATCCTGCCCGACGGTACGACCCGAGAGGTGATGGCGACCAGGCCGAGATCCGACATCTACGTCAACCTCCCGGCCCTCGAGAAGCTCGACGACATGCTGCTCGAGATCCTGGACGGCTTCCAGAAGACGGAATTCTGGTACCTCAACGACAAGGCGCACAAGGACAGCTGCGACGACTCGGCGCCGTGCCGTCCGGCGAGCCACCGCGGCGAGGAGCGGTGGTGGCTGCCGGTGCCGTGCGTCACCAAGTCCGGGCTCACGGAGCCGGCCCGGCGGGACCTGCGGCAGAAGCACGACTGCGCGAGCCAGATCCACAAGGCGGCCATGGCCATCAACAACGGCATCCTCGCCGAGATCAAGATCCCGGAGTCGTACACGCAGACGCTTCCCAAGTGCGGGCGGGCGAGCGTGGGCGACGCGCTCTACCGGGGCATGTCGTTCCCGGGCAAGTTCTCGCCGGAGTACCTGCTGGACTGCCTGGAGATCTCGTCGGAGCACGAGGCGCTGGAGGCGGCGGACCGCGTGGAGGCGGCGATGCACGTGTGGCGGCGCAAGGCGGGCCACGGCCACGCTCGGTCGCCGTGGGGCGCCGTCAAGGACCTCATGGAGTCGGACAAGAACGTGATGCTGGCGAGCCGGGCCGAGGACGCCCTGCTCTGCCTCAAGCACCGCTTCCCCGGCCTCTCCCAGACCACGCTCGACGCCAGCAAGATACAGCACAACAAGGACGTTGGGCAGGCCGTCCTGGAGAGCTACTCCAGGGTGCTGGAGAGCCTGGCGTACACCATAGTGACATGTATAGACGACGTTCTTTTCGCCGACGAGTCGGCGAGGAAGATCTGA

>RopGEF10A TraesCS1A02G280900.1 cds:protein_coding 1701 NT TSA% GFFI01020367.1

ATGGCGAGAGGGGGAGGAGGAGGCGCGGCCGAGGAGGAAGAGGAGGAGGAGGAGGGGATGGCGGCGAGCGACACGCTGACGGCGGAGTCGGAGGAGTGCCGCCGCGGGAGCAGCTCCAGCGCCAGCTCCGTCGCCGCCTCCACCGACTCCTACTGCCCGCCCGACGAGTGGCAGCAGGCCGCCATCAAGACCTGCGTCACCGACGACGCCGTCGCCGCCATCGCCAAGGCCAATCCACCCGCCCCCGGCAAGGAGATCCCGCCGCTCGCCGAGAGGCACAGAGCCCCAGAGGTGGAGCTGATGAAGGAGAGGTTCTCCAAGCTGCTGCTGGGCGAGGACATGTCCGGGAGCGGCAAGGGCGTCTGCACCGCGCTCGCCATCTCCAACGCCATCACCAACCTCTGCGCGACCATATTCGGGCAGCTGTGGAGGCTGGAGCCGCTGCTGCCGGAGAAGAAGGCGATGTGGCGGCGGGAGATGGACTGGCTGCTCTGCGTCAGCGACCACATCGTCGAGCTGGTGCCCACATGGCAGACCTTCCCTGACGGGACAAGGCTTGAGATCATGACGAGCAGGCCACGATCCGATCTGTACATCAGTCTGCCGGCACTTCGGAAGCTAGATCACATGCTTCTTGAAACACTGGAGAGTTTCAGAGACACGGAGTTCTGGTACTTGGACCAGGGGATATGCGCGCCGGACTGCGACGGCTCGGCCTCGTTCAGGAGGCCGGCGCACCGCCGCGACGAGAAGTGGTGGCTGCCGGTGCCCCGCGTGCCCCCCGGCGGCCTCCGTGACGCCACTAGGAGGCAGCTCGAGCACAAGCGCGACGCCGCCAACCAGATCCTCAAGGCCGCCATGGCCATCAACAGCAACGCCCTCGCCGAAATGGACGTCCCCGACTCGTACCACGACTCGCTGCCGAAGAACGGGCGTGCGACGCTGGGGGACATCATATACCGGTACATCACGTCGGAGCAGTTCTCCCCCGACTGCCTCCTCGACTGCCTGGACCTGTCGTCGGAGTACCAGGCCGTGGAGATCGCCAACCGCGTCGAGGCCGCCGTCTACGTGTGGCGCCGGAGGGGCACCGCTGCTGCCAAGTCGGCCGGCACCAAGTCGTCGTGGGGCATGGTCAAGGACATGATCATGGACACGGAGAAGAGGGGCGACCTGCTCGCCGAGCGCGCCGAGGGCCTCCTCATATCGCTCAAGCAGAGGTTCCCTGGCCTGACGCAGACGAGCTTGGACATGAGCAAGATCCAGTACAACAAGGATGTGGGGAAATCGATCCTGGAGAGCTACTCGCGGGTCATGGAGAGCCTGGCCTCCAACATCATCGCGCGGATCGACGACCTGCTCTACGTGGACGAGCTGAGCAAGCAGGCAGACCAGAAGCTCCCGGCCGGCGTGGCAGAGGACGGCAAGATCGCTTGCAAGAACAAAAAGGCTGCTGCCACGGCGCCGTCGCCGGCGTACGCCGTGCCCGCCTCGGGCACGACGTACGTCACGCCGAGCTTCTCGCCGGCGCAGCTGTCCAGCCCGTCCAAGATCGGGCGGGCGCTGCTGGTCGACAGGCGGGCGCACCATGGCAGGGCCTCCAAGAGGTCCGCGCTGGCGGACCACGGCGGCGGCCCGGAGGTGAAGGGGATGCTGGTCACCAGCCCCGTGTTCGACGCCCCGTTGGGCACGGAGCTGTGA

>RopGEF10B TraesCS1B02G289900.1 cds:protein_coding

ATGGCGAGAGGGGGAGGAGGCGCAGCCGAGGAGGAAGAGGAGGAGGAGGAGGGGATGGCGGTGAGCGAGACGCTGACGGCGGAGTCGGAGGAGTGCCGCCGCGGGAGCAGCTCCAGCGCCAGCTCCGTGGCCGCCTCCAGCGACTCCTACTGCCCGCCCGACGAGTGGCAGCAGGTCGCCATCAAGACCTGCGTCACCGACGACGCCGTCGCCGCCATGGCCAAGGCCAAGCCGCCCGCGCCCGGCAAGGAGATCCCGCCGCTCGCCGAGCCCGAGAGGCACAGAGCCCCAGAGGTGGAGCTGATGAAGGAGAGGTTCTCCAAGCTGCTGCTGGGCGAGGACATGTCCGGGAGCGGCAAGGGCGTCTGCACCGCGCTCGCAATCTCCAACGCCATCACCAACCTCTGCGCGACCATATTCGGGCAGCTGTGGAGGCTCGAGCCGCTGCTGCCGGAGAAGAAGGCGATGTGGCGGCGGGAGATGGACTGGCTGCTCTGCGTCAGCGACCACATCGTAGAGCTGGTGCCCACATGGCAGACCTTCCCTGACGGAACAAGGCTTGAGATCATGACGAGCAGGCCACGGTCGGATCTGTACATCAATCTGCCGGCACTTCGGAAACTAGACCACATGCTTCTTGAAACACTGGAGAGTTTCAGAGACACGGAGTTTTGGTACGTGGACCAGGGGATATGCGCGCCGGACTGCGACGGCTCGGCCTCGTTCAGGAGGCCGGCACACCGCCGCGACGAGAAGTGGTGGCTGCCGGTGCCCCGCGTGCCCCCCGGCGGCCTCCGTGAAGCCACGAGGAGGCAGCTCGAGCACAAGCGCGACGCCGCCAACCAGATCCTCAAGGCCGCCATGGCCATCAACAGCAACGCCCTCGCCGAAATGGACGTGCCCGACTCGTACCACGACTCGCTGCCGAAGAACGGGCGTGCGACGCTGGGGGACATCATATACCGGTACATCACGTCGGAGCAGTTCTCCCCCGACTGCCTCCTTGACTGCCTGGACCTGTCGTCGGAGTACCAGGCCGTGGAGATCGCCAACCGCGTCGAGGCCGCCGTCTACGTGTGGCGCCGGAGGGGCACCGCTGCCAAGTCGGCCGGCACCAAGTCGTCGTGGGGCATGGTCAAGGACATGATCATGGACACGGAGAAGAGGGGCGACCTGCTCGCCGAGCGCGCCGAGGGCCTCCTCATATCGCTGAAGCAGAGGTTCCCCGGGCTGACGCAGACGAGCTTGGACATGAGCAAGATCCAGTACAACAAGGATGTGGGGAAATCGATCCTGGAGAGCTACTCGCGTGTCATGGAGAGCCTGGCCTCCAACATCATCGCGCGGATCGACGACCTGCTGTACGTGGACGAGCTGAGCAAGCAGACGGACCAGAAGCTCCCGGCCGGTGTGGCAGACGACGGCAAGATCGCTTGCAAGAACAAAAAAGCTGCTGCCATGGCGCCGTCGCCGGCGTATGCCGTGCCCGCCTCGGGCACGACGTACGTCACGCCGAGCTTCTCGCCGGCGCAGCTGTCGAGCCCGTCCAAGATCGGGCGGGCGCTGCTGGTCGACAGGCGGGCGCACCACGGCAGGGCCGCCAAGAGGTCCGCGCTGGCGGACCACGGCGGCGGCCCGGAGGTCAAGGGGATGCTGGTCACAAGCCCCGTGTTCGACGCCCCGTTGGGCACGGAGCTGTGA

>RopGEF10D TraesCS1D02G280000.1 cds:protein_coding

ATGGCGAGAGGGGGAGGAGGCGCGGCCGAGGAGGAAGAGGAGGAGGAGGAGGAGGGGATGGCGGTGAGCGAGACGCTGACGGCGGAGTCGGAGGAGTGCCTCCGCGGGAGCAGCTCCAGCGCCAGCTCCGTCGCCGCCTCCACCGACTCCTACTGCCCGCCCGACGAGTGGCAGCAGGTCGCCATGAAGACCTGCGTCACCGACGACGCCATGGGCAAGGCCAAGCCGCCCGCGCCCGGCAAGGAGAGCCCGCCGGTCGCCGAGCCCGAGAGGCACAGAGCCCCAGAGGTCGAGCTGATGAAGGAGAGGTTCTCCAAGCTGCTGCTGGGCGAGGACATGTCCGGGAGCGGCAAGGGCGTCTGCACCGCGCTCGCCATCTCCAACGCCATCACCAACCTCTGCGCGACCATATTCGGGCAGCTGTGGAGGCTGGAGCCGCTGCTGCCGGAGAAGAAGGCGATGTGGCGGCGGGAGATGGACTGGCTGCTCTGCGTCAGCGACCACATCGTCGAGCTGGTGCCCACATGGCAGACCTTCCCTGACGGAACAAGGCTTGAGATCATGACGAGCAGGCCACGGTCGGATCTGTACATCAATCTGCCGGCACTTCGGAAGCTAGACCACATGCTTCTTGAAACGCTGGAGAGTTTCAGAGACACCGAGTTCTGGTACGTGGACCAGGGGATATGCGCGCCGGACTGCGACGGCTCGGCCTCGTTCAGGAGGCCGGCGCACCGCCGCGACGAGAAGTGGTGGCTGCCGGTGCCCCGCGTGCCCCCCGGCGGCCTCCGTGAGGCCACGAGGAGGCAGCTCGAGCACAAGCGCGACGCCGCCAACCAGATCCTCAAGGCCGCCATGGCCATCAACAGCAACGCCCTCGCCGAAATGGACGTCCCCGACTCGTACCACGACTCGCTGCCGAAGAACGGGCGTGCAACGCTGGGGGACATCATATACCGGTACATCACGTCGGAGCAGTTCTCCCCCGACTGCCTCCTCGACTGCCTGGACCTGTCGTCGGAGTACCAGGCCGTGGAGATCGCCAACCGCGTCGAGGCCGCCGTCTACGTGTGGCGCCGGAGGGGCACCGCTGCCAAGTCGGCCGGCACCAAGTCGTCGTGGGGCATGGTCAAGGACATGATCATGGACACGGAGAAGAGGGGCGACCTGCTCGCCGAGCGCGCCGAGGGCCTCCTCATATCGCTGAAGCAGAGGTTCCCCGGGCTGACGCAGACGAGCTTGGACATGAGCAAGATCCAGTACAACAAGGATGTGGGGAAATCGATCCTGGAGAGCTACTCGCGGGTCATGGAGAGCCTGGCCTCCAACATCATCGCGCGGATCGACGACCTGCTGTACGTCGACGAGCTGAGCAAGCAGGCAGACCAGAAGCTCCCATCGGGTGTGGCAGACGACGGCAAGATCGCTTGCAAGAACAAAAAGGCTGCTGCCATGGCCGCCGTGCCCGCCTCGGGCACGACGTACGTCACGCCGAGCTTCTCACCGGCGCAGCTGTCGAGCCCGTCCAAGATCGGGCGGGCGCTGCTGGTCGACAGGCGGGCGCACCACGGCAGGGCCGCCAAGAGGTCCGCGCTGGCGGACCACGGCGGCGGCCCGGAGGTCAAGGGGATGCTGGTCACCAGCCCCGTGTTCGACGCCCCGTTGGGCACGGAGCTGTGA

>RopGEF11A Triticum-TraesCS6A02G405000.1 cds:protein_coding

ATGGGCGACAGCTCGGCGTTCCCGGGCTTCCACAGCCAGTACAGCTACGACCGCGACTACGCGCGCCCGCTCTTCCGCGTCGCCTCCTTCTCCTCCGAGAGAGGCGGCGACGAGCACCAGCACATGGCCCGCACGGCGTCCTTCAAGGTGACCGCGGCGCCGTCGCGCCTCTCGCAGGCGATGAGCAAGCTGAGCATGAAGAAGCTGCAGCAGGCCGTCGACGAGAGGTCCGTGGAAGACGAAGAAATGGAGCTGATGAAGGAGAAGTACACCAAGCTGCTTCTCGGGGAGGACATGTCCGGCGGCGGCAAGGGCGTCTGCACCGCCGTCGCAATCTCCAACGCCATCACCAACCTATATGCAACTGTGTTTGGGACCTGCCACAGGTTGCAGTCACTGCCCCCTGAGAAGAGATCAATGTGGAACCGAGAGATGGACTGCCTCCTCTCCATCTGCGAGTACATCGTCGAGTTCGCGCCGACGGTCCAGGCCAGACCCGACGGAAGCACACACGATGTGATGGCAACCTCGCCACGGTCAGACATCCTGATGAACCTCCCCGCACTGGAGAAGCTAGAAACCATGCTCCTTGGCATATTGGACAGCTTTGACAAGGCGGAGTTCTGGTACGCGGACCAGAGGAAGCAGTCCTTCAGCGAAACCAAGAAGCCGTCGTTCAAGCGCAACGAGGACAAGTGGTGGTTGCCCGAGCCATGCGTGCCGGAATCAGGCCTCTCCGACTCTCTGCACCGCGAGCTGCAGCACAAGCGGGACCAGGCTAGCCAGATCCACAAGATGGCCATGGAGATCAACAATGCCATCCTCTCCGAAATGCAAATCCCGTCCTCATACATTGAAACGCTTCCCAAGACCGGGAAAGTCGGGACAGGCGACGCCATATACCGGTACATGTCCTCAGGGGACCAGTTCTCGCCGGACCACCTCCTCGACTTCCTCAACTTGAGCTCCGAGCACGAGGCGCTCGAGATCGCCGACCGTGTCGAGGCTGCTATGTACGTGTGGAGAAGGAAAGCTAGCATGACCCACGTGGTGACCAAATGGGAGAATGTCACCGAGCTGAATGCCGACGGGGACAAGAACTTGATCCTAGCAAGCAGGGCCAGGAGCCTGCTGCTGTGCTTGAAACAAAGGTTTCCGGGCCTCTCACAAACCACCCTCGACACAAGCAAGATTCAGTACAATAAGGACATTGGACAGGCGATACTCGAAAGCTACTCAAGGGTGCTCGAAAGTTTGGCCTACAGTATTGTCTCCTGGATAGATGATGTTCTCCTTGCAGATGAAAATGCAAAGCAAGGGAATAGCACCAGAATACAGAAGCAAGTATTCAGCCAGGTCTCTCCTCAACGCTGA

>RopGEF11B Triticum-TraesCS6B02G449200.1 cds:protein_coding

ATGGGCGACAGCTCGGCCTTCCCGGGCTTCCACAGCCAGTACAGCTACGACCGCGACTACGCGCGCCCGCTCTTCCGCGTCGCCTCCTTCTCCCCCGAGAGAGGCGCCGGCGAGCACGAGCACGAGCAGGAGCACTCCTCGCCGCGACGGCGCGGCGGTTCCATGAGCCGCACGGCGTCCTTCAAGGTGACCGCGGCGCCATCGCGCCTCTCGCAGGCGATGAGCAAGCTCAGCATGAAGAAGCTGCAGCAGGCCGTCGACGAGAGGTCCGTGGAAGACGAAGAGATGGAGCTGATGAAGGAGAAGTACACCAAGCTGCTCCTCGGGGAGGACATGTCCGGCGGCGGCAAGGGCGTCTGCACCGCCGTCGCCATCTCCAACGCCATCACCAACCTATACGCCACTGTGTTCGGGACCTGCCACAGGTTGCAGTCACTGCCTCCCGAGAAGAGATCGATGTGGAACCGGGAGATGGACTGCCTCCTCTCCATCTGCGAGTACATCGTCGAGTTCGCACCGACGGTCCAGGCCAGGCCCGACGGAAGCACACACGATGTGATGGCAACCTCACCACGATCAGACATTCTGATGAACCTCCCCGCGCTCGAGAAGCTAGAAACCATGCTCCTTGGTATATTGGACAGCTTTGACAAGGCGGAGTTCTGGTACGCGGACCAGAGGAAGCAGTCCTTGAGCGAAACCAAGAAGCCGTCGTCGTTCAAGCGCAACGAGGACAAGTGGTGGTTGCCCGAGCCATGCGTGCCGGAATCCGGCCTCTCCGACTCTCTCCACCGTGAGCTGCAGCACAAGAGGGACCAGGCCAGCCAGATCCACAAGATGGCCATGGAGATCAACAACGCCATCCTCTCCGAAATGCAAATCCCATCCTCATTCATAGACACGCTTCCCAAGACCGGGAAAGTCGGGACAGGCGACGCCATATACCGGTACATGTCCTCGGGGGACCAGTTCTCGCCGGACCACCTCCTCGACTTCCTCAACTTGAGCTCCGAGCACGAGGCGCTCGAGGTCGCCGACCGTGTCGAGGCTGCCATGTACGTGTGGAGAAGGAAGGCCAGCATCACCCACGTGGTGACCAAATGGGAGAATGTCACCGAGCTCAATGCCGACGGCGACAAGAACTTGATCCTGGCAAGCAGGGCCAGGAGCCTGCTGCTGTGCCTGAAACAAAGGTTTCCAGGCCTCTCACAGACCACCCTCGACACAAGCAAGATTCACTACAATAAGGACATTGGACAGGCAATACTTGAAAGCTACTCAAGGGTGCTCGAAAGTTTGGCCTACAGCATTGTCTCCTGGATAGATGACGTTCTCCTTGCAGATGAAAATGCAAAGCAAGGGAATAGCACCAGGATACAGAAGCAAGTGTTCAGCCAGGTCTCTCCTCAACGATGA

>RopGEF11D Triticum-TraesCS6D02G388300.1 cds:protein_coding

ATGGGCGACAGTTCGGCCTTCCCGGGCTTCCACAGCCAGTACAGCTACGACCGCGACTACGCGCGCCCGCTCTTCCGCGTCGCCTCCTTCTCCTCCGAGAGAGGCGGCGACGAGCACGGGCACGAGCACTCGCCGCGGGGGCGCGGCGGCGCCATGGCCCGCACGGCGTCCTTCAAGGTGACCGCGGCGCCGTCGCGCCTCTCGCAGGCGATGAGCAAGCTGAGCATGAAGAAGCTGCAGCAGGCCGTCGACGAGAGGTCCGTGGAAGACGAAGAAATGGAGCTGATGAAGGAGAAGTACACCAAGCTGCTCCTCGGGGAGGACATGTCCGGCGGCGGCAAGGGCGTCTGCACCGCCGTCGCCATCTCCAACGCCATCACCAACCTATATGCGACTGTGTTTGGGACCTGCCACAGGTTGCAGTCACTGCCCCCCGAGAAGAGATCAATGTGGAACCGGGAGATGGACTGCCTCCTCTCCATCTGCGAGTACATCGTCGAGTTCGCACCGACGGTCCAGGCCAGACCCGACGGAAGCACACACGATGTGATGGCAACCTCACCGCGATCAGACATCCTGATGAACCTCCCCGCGCTCGAGAAGCTAGAAACCATGCTCCTTGGCATATTGGACAGCTTTGACAAGGCGGAGTTCTGGTACGCGGACCAGAGGAAGCAGTCCTTCAGCGAAACCAAGAAGCCGTCTTTCAAGCGCAACGAGGATAAGTGGTGGTTGCCCGAGCCATGCGTGCCGGAATCCGGCCTCTCCGATGCTCTCCACCGTGAGCTGCAGCACAAGAGGGACCAGGCTAGCCAGATCCACAAGATGGCCATGGAGATCAACAACGCCATCCTCTCCGAAATGCAAATCCCATCCTCATACATAGAAACCCTTCCCAAGACCGGGAAAGTCGGGACGGGCGACGTCATATACCGGTACATGTCCTCGGGGGATCAGTTCTCGCCGGACCACCTCCTCGACTTCCTCAACTTGAGCTCCGAGCACGAGGCGCTCGAGATCGCCGACCGTGTCGAGGCCGCAATGTATGTGTGGAGAAGGAAAGCTAGCATGACCCACGTGGTGACCAAATGGGAGAATGTCACCGAGCTGAATGCCGATGGGGACAAGAATTTGATCCTGGCAAGCAGGGCCAGGAGCCTGCTGCTCTGCTTGAAACAAAGATTTCCAGGCCTCTCACAGACCACCCTCGACACGAGCAAGATTCACTACAATAAGGATATTGGACAGGCAATACTTGAAAGCTACTCAAGGGTGCTCGAAAGTTTGGCCTACAGCATTGTCTCCTGGATAGATGACGTTCTCCTTGCAGACGAAAATGCAAAGCAAGGGAATAGCACCAGAATACAGAAGCAAGTATTCAGCCAGGTCTCTCCTCAACGCTGA
